# CytoNucs: Hierarchical Instance Segmentation in 2D and 3D with StarDist-Guided Mask Refinement

**DOI:** 10.64898/2026.12.11.771006

**Authors:** Miroslav Maiurov, Peter Horvath

**Author notes:** Corresponding author:. Address: HUN-REN Biological Research Centre, Szeged, Temesvári krt. 62, 6726 Hungary.

## Abstract

Many objects in biomedical images form hierarchies: nuclei belong to cells, nucleoli to nuclei, and lesions to organs. Quantitative analysis requires both instance masks and the links between related objects. We present CytoNucs, a hierarchical instance segmentation framework with StarDist-guided mask refinement. A shared network generates object proposals whose locations and extents define prompts for jointly trained mask refinement branches. Each child prompt predicts masks for both the child and its parent. Parents can also be proposed independently of child detections. The resulting instances are linked using spatial overlap and the masks predicted from the same prompt.

CytoNucs achieved the highest or comparable nucleus-cell pair recall on all microscopy test sets and generally ranked first in segmentation accuracy averaged over nuclei and whole cells. Prompted refinement improved segmentation accuracy, and nucleus prompts recovered cells missed by cell proposals alone. The resulting masks and links allowed per-cell measurements such as nuclear counts and nuclear-to-whole-cell area ratios, with multinucleated cells remaining the main difficulty. In a spheroid volume, CytoNucs recovered more nucleus-cell pairs on average than fully supervised StarDist-3D even when nuclear annotations were restricted to a small subset of training cells. On synthetic volumes, the same framework achieved higher whole-chain recall than three separately trained StarDist-3D models. On abdominal CT, it linked renal masses to their kidneys, although nnU-Net segmented the masses more accurately.

## 1. Introduction

Instance segmentation delineates individual objects in an image. Established methods address a range of biomedical targets. For example, StarDist (Schmidt et al., 2018; Weigert et al., 2020) and Cellpose (Pachitariu and Stringer, 2022; Stringer et al., 2021) segment nuclei and cells in microscopy, and nnU-Net (Isensee et al., 2021) segments organs and lesions in computed tomography (CT) and magnetic resonance imaging (MRI). Methods are typically evaluated separately for each object type using measures such as average precision (AP, defined in Section 4.2).

The questions behind the images, however, rarely concern one object type alone. In microscopy, a cell is characterised by both its nucleus and its cytoplasm. The number of nuclei separates mononucleated from multinucleated cells. The nuclear-to-cytoplasmic ratio, closely related to the nuclear-to-cell area ratio measured here, is a morphological marker in cytology (Vaickus and Tambouret, 2015), and many assays compare a signal in the nucleus with the rest of the cell. In CT, a renal mass is assessed in relation to the kidney that harbours it. All of these need a segmentation that is consistent across levels: each nucleus is assigned to the cell that contains it, if there is one, and each cell is linked to all of its nuclei. We use nested instance segmentation to mean predicting instance masks at each level and linking each child to its parent, where present.

One common approach segments each level with a separate model or output and then relates objects by overlap, using tools such as CellProfiler’s RelateObjects module (Stirling et al., 2021). This decoupling is convenient, but each level is then tuned and evaluated on its own, whereas a child-parent pair is recovered only if both objects are segmented accurately and correctly associated. A level that is good on average can therefore still lose many pairs, and per-level scores do not show how many pairs survive. HydraStarDist (De et al., 2025a) therefore introduced a joint true-positive rate (JTPR), which measures how often both members of a reference pair are detected. Our linked JTPR also requires the predicted child to be assigned to the correct predicted parent (Figure 1).

**Figure 1.**
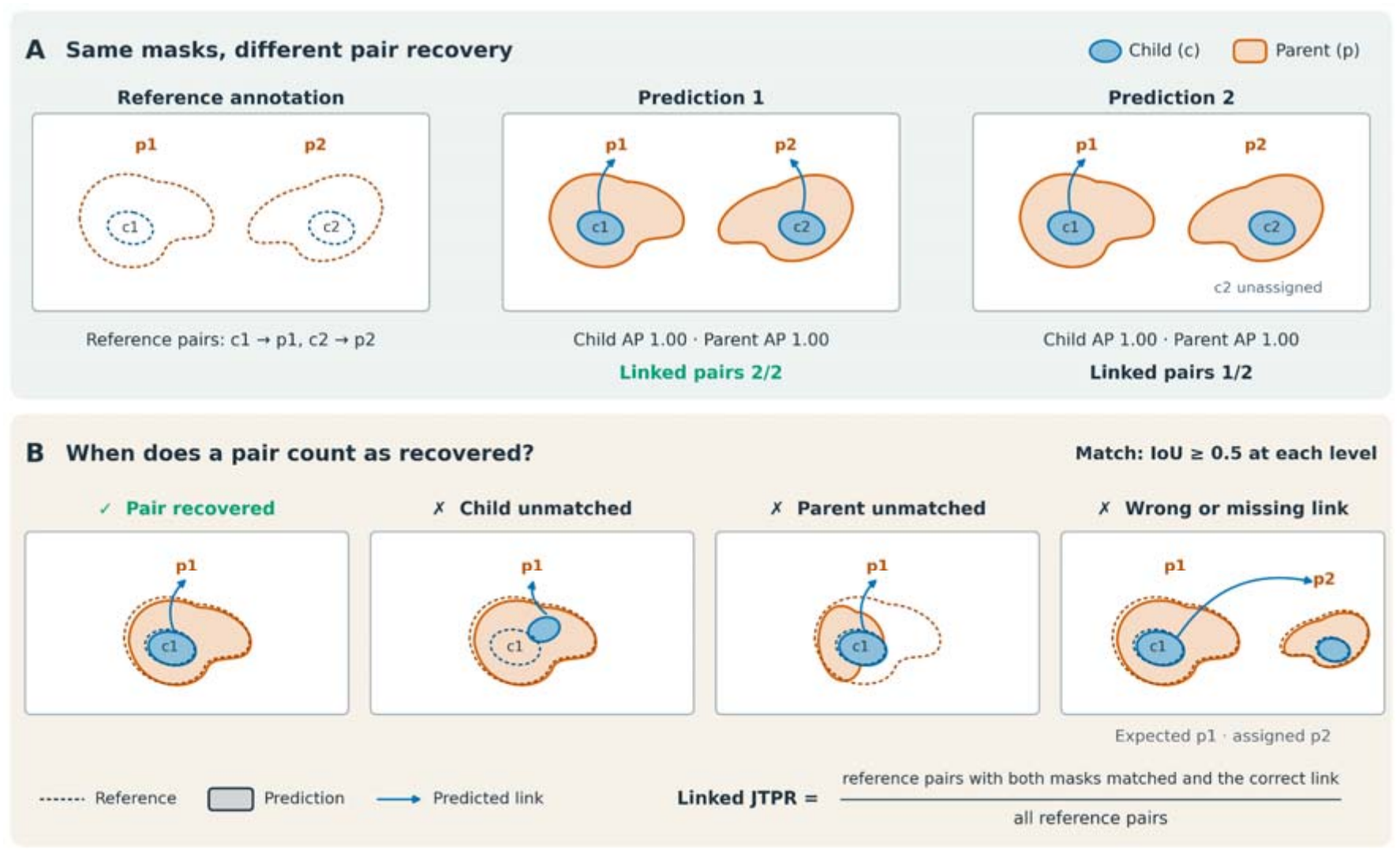
What counts as a recovered parent-child pair? **(A)** Both predictions have identical masks and achieve a child AP and a parent AP of 1.00. Prediction 1 recovers both reference pairs. In prediction 2, the mask of p2 is present, but c2 is unassigned, so only one of the two pairs is recovered. **(B)** A reference pair counts as a joint true positive when the child and parent each match a predicted instance at an intersection over union (IoU) of at least 0.5 and the predicted link connects those two instances. The remaining examples show an unmatched child, a matched child with an unmatched parent, and two matched instances with an incorrect link from c1 to the neighbouring parent p2; a missing link, as for c2 in (A), falls in the same category. Dashed outlines indicate reference masks, solid outlines indicate predictions, and arrows indicate predicted links. Linked JTPR is the fraction of reference pairs meeting all three conditions. The examples illustrate the metric for arbitrary predicted links.

In one network, the levels can support each other: a detected child can propose a parent that the parent detector missed. Joint models for two nested levels exist (De et al., 2025a,b; Goldsborough et al., 2024a; Greenwald et al., 2022), but the versions considered here are limited to 2D (Section 2.3). Volumes and deeper hierarchies, such as nucleolus-nucleus-cytoplasm, need a more flexible formulation.

A second obstacle is shape. The star-convex representation of StarDist suits crowded, roundish nuclei, but can poorly represent irregular cytoplasm masks with deep concavities or long protrusions. Promptable segmentation (Kirillov et al., 2023) shows that a single point can define a free-form mask. In microscopy, several promptable segmentation approaches obtain prompts from a user or from a separately trained detector (Section 2).

CytoNucs uses StarDist proposals to prompt a jointly trained branch that predicts free-form instance masks (Figure 2). A nucleus prompt predicts both the nucleus and its enclosing cell. The cell detector also generates its own candidates, allowing a cell to be proposed even when its nucleus is missed. We assemble the masks into instances at each level and assign child-parent links using spatial overlap and the parent mask predicted from each child prompt. We evaluate segmentation at each level by AP and the recovery of correctly segmented and linked pairs by linked JTPR. CytoNucs works in 2D and in anisotropic 3D. It supports configurable hierarchies by processing adjacent level pairs through a shared network, and it can be trained on data with partially or entirely unannotated levels. We also evaluate the same formulation on abdominal CT, with renal masses as children and kidneys as parents (Heller et al., 2023; KiTS23, 2023). We assess how completely CytoNucs recovers annotated hierarchies, from individual parent-child pairs to entire nucleolus-nucleus-cell chains in synthetic volumes. In microscopy, we show that nucleus prompts can recover cells missed by the cell detector, and we examine how accurately the resulting masks and links capture the number of nuclei per cell and the ratio of total nuclear area to whole-cell area.

**Figure 2.**
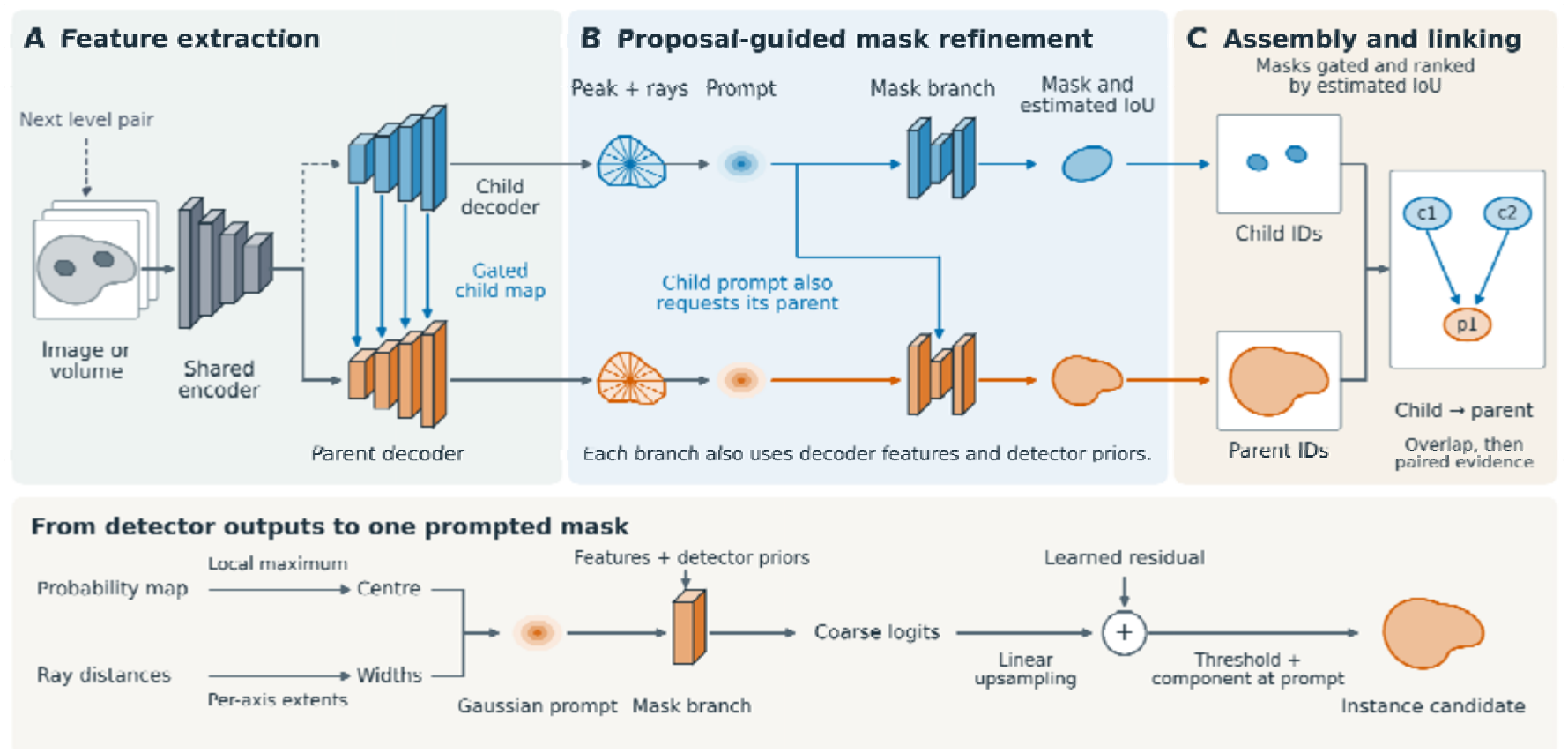
Overview of CytoNucs for hierarchical instance segmentation in 2D and 3D. **(A)** A shared encoder extracts features for one decoder per level, which feeds the probability, ray and semantic heads of that level. The parent decoder also receives, at every resolution, a one-channel map of the children projected from the child decoder features, scaled by a learned gate and without gradient into the child decoder. Dashed arrows mark optional paths. A model of one level, such as the cytoplasm-only model of Section 4.7, keeps a single decoder and its branch. For three levels, constant input channels, one per pair, name the pair of adjacent levels, and the same network processes each pair in a separate pass. **(B)** At each level, a local maximum of the object probability map defines the centre of a Gaussian prompt, and the ray-predicted object extent sets its width along each axis. A child prompt requests both the child mask and the mask of its parent. A parent proposal can also generate a parent mask independently. For each prompt, a quality head estimates the intersection over union (IoU) of the coarse mask with the annotated object. **(C)** Masks whose estimated IoU falls below a quality gate are dropped, and the remaining refined candidate masks are assembled in descending order of this estimated IoU to form an instance map for each level. Each child is linked to the parent that holds the largest share of it, if this share is at least 0.1, and otherwise through the parent mask predicted from the same prompt. The schematic example shows two children linked to the same parent. The bottom panel follows a single prompt through refinement. The mask branch combines the prompt-gated decoder features, the offsets from the prompt centre and the StarDist outputs, taken without gradient, to predict coarse logits for three classes: background, the prompted object and any other object. The full-resolution head uses the image, the prompt, full-resolution backbone features and refinement features to predict a residual correction to the linearly upsampled logits. Thresholding and selection of the component at the prompt yield the instance candidate.

## 2. Related work

### 2.1 Instance segmentation of cells and nuclei

StarDist represents each object by the distances from its centre to the boundary along a fixed set of rays: a star-convex polygon in 2D (Schmidt et al., 2018) and a star-convex polyhedron in 3D (Weigert et al., 2020).

Later work refined the StarDist representation with context sampled along each ray in CPP-Net (Chen et al., 2023), contours that need not be star-convex in SplineDist (Mandal and Uhlmann, 2021) and mask voting over retained and suppressed polygons (Weigert and Schmidt, 2022); none of them relates objects of different types.

Cellpose predicts flows towards object centres and groups pixels by following them, which supports shapes that are not star-convex (Pachitariu and Stringer, 2022; Stringer et al., 2021); Cellpose-SAM replaces its encoder with the SAM image encoder (Pachitariu et al., 2025). Cellpose can use a nuclear channel to guide whole-cell segmentation. Nuclear and cell instances are predicted separately and can then be linked by overlap (Stirling et al., 2021).

### 2.2 Detect-then-segment and promptable segmentation

Mask R-CNN detects objects as boxes and predicts a mask for each box with a jointly trained head (He et al., 2020), and nucleAIzer refines the masks of a Mask R-CNN nucleus detector with a separate U-Net (Hollandi et al., 2020).

The Segment Anything model (SAM) predicts masks from points or boxes, with three quality-scored candidates in its multimask mode (Kirillov et al., 2023). Its adaptations to microscopy differ in where the prompts come from. micro-SAM jointly trains interactive segmentation and an additional decoder for automatic instance segmentation, which obtains instances from foreground and distance predictions by watershed (Archit et al., 2025). CellSAM places box prompts with a separately trained DETR-type detector (Carion et al., 2020) and fine-tunes part of SAM in a second stage (Marks et al., 2025). PromptNucSeg learns a prompter that places one point per nucleus and fine-tunes SAM in a separate procedure (Shui et al., 2025). micro-SAM and CellSAM extend 2D predictions to volumes through slice-based workflows. Native 3D models support interactive prompting (Isensee et al., 2025; Wang et al., 2025), while AutoProSAM learns prompts automatically (Li et al., 2025).

The closest design to ours is InstanSeg (Goldsborough et al., 2024b). It predicts a map of seeds, and for each seed a small network, trained jointly with the backbone, predicts the mask of that object from pixel embeddings. CytoNucs shares the idea of a jointly trained head that predicts one mask per detected object. In CytoNucs, however, the detections are StarDist proposals that also set the prompt size, the mask branch predicts the quality of its own mask, and the method runs natively in 3D.

### 2.3 Joint segmentation of nested objects

#### Two-level instance models

Mesmer predicts nuclei and whole cells with one network and turns two outputs per level into instances by watershed; it was trained on TissueNet (Greenwald et al., 2022). InstanSeg was extended to nuclei and cells in multiplexed fluorescence with one decoder per level (Goldsborough et al., 2024a). Its loss uses only annotated levels; optional post-processing matches cells to nuclei by overlap and adjusts their masks. Cyto R-CNN derives each cell from the proposal of its nucleus in a Mask R-CNN (Raufeisen et al., 2024); CytoNucs also takes parents from their own proposals and assembles the two sources together. Other two-level designs parse cells into their parts (Chen et al., 2024) or search for nuclei within predicted cells (Jiang et al., 2023).

#### HydraStarDist

HydraStarDist is the most closely related StarDist-based method (De et al., 2025a,b). It shares an encoder between two StarDist decoders, one for nuclei and one for cytoplasm; its within-boundary regularisation variant (HSD-WBR) penalises predicted nuclear foreground outside the predicted cytoplasm foreground. The authors evaluated pair recovery on their HeLaCytoNuc dataset. Its outputs remain star-convex polygons, the method is 2D, and the hierarchy has two levels.

#### Nested classes and parts

Semantic methods encode nested classes through multi-level activations (Piraud et al., 2019), penalise invalid containment and adjacency between classes (Gupta et al., 2022) or segment nested star-shaped structures from diameter annotations (Camarasa et al., 2023), but they produce no instances and so cannot tell which nucleus belongs to which cell. In natural images, part-aware panoptic segmentation treats objects and their parts as a two-level task with a joint metric (de Geus et al., 2021).

### 2.4 Instance segmentation in 3D

StarDist-3D adapts its ray directions to anisotropic object shapes (Weigert et al., 2020), and Cellpose segments volumes by combining 2D flows predicted in the three orthogonal planes (Stringer et al., 2021). Other 3D methods cluster pixel embeddings, as EmbedSeg (Lalit et al., 2021), partition predicted cell boundaries, as PlantSeg (Wolny et al., 2020), combine StarDist-3D seeds with a seeded watershed, as VollSeg (Kapoor and Carabaña, 2021), or train StarDist-3D on synthetic volumes, as AnyStar (Dey et al., 2024). For organoids, 3DCellScope grows cells from the segmented nuclei by a seeded watershed on an actin channel (Ong et al., 2025); the nuclei steer the cell segmentation, but the cell masks are not learned. For organs and lesions in CT and MRI, nnU-Net is the reference method (Isensee et al., 2021); it produces semantic masks, from which instances are obtained as connected components. These methods do not directly output a hierarchy of linked instances.

CytoNucs combines parent masks predicted from child prompts with independent parent proposals and applies this design to successive pairs of levels in 2D and 3D. Classical pipelines such as CellProfiler relate objects across levels and can use nuclei to guide cell segmentation, without jointly learning the levels (Stirling et al., 2021). CytoNucs builds on StarDist and HydraStarDist for detection and nesting, and on promptable segmentation for the masks.

## 3. Method

### 3.1 Problem formulation

An image contains objects at *L* nested levels. For every level, the method returns an instance label map. For every object below the outermost level, it also returns the identifier of its parent (the object of the next level up that contains it), or none if no parent is found. A parent may contain any number of children, including none. The levels are defined only by the annotation: in microscopy they may be the cytoplasm and the nucleus, in CT the kidney (parent) and the renal mass (child). Nuclear and whole-cell boundaries are annotated separately and may cross. Across the 457 annotated pairs of the spheroid, the median fraction of the nucleus inside its assigned cell was 97.7% (Supplementary Table S3). CytoNucs therefore predicts the link and does not require exact geometric containment: a child can be linked to its parent even when part of it extends beyond the parent boundary. Sections 3.2-3.5 describe one pair of adjacent levels, a parent level and a child level; Section 3.6 extends the method to more levels. The method should both segment every level accurately and link the levels correctly; Section 4.2 measures the first by AP and both together by the linked JTPR.

Throughout this work, we use “cytoplasm mask” to denote the parent-level cell mask, including the nuclear region, rather than the extranuclear compartment alone. This terminology also covers the whole-cell annotations in TissueNet and the cell outlines in BBBC020. “Cell” refers to the biological object.

### 3.2 Shared network and StarDist proposals

#### Backbone

The backbone is a U-Net (Ronneberger et al., 2015) with one encoder shared by both levels and one decoder per level, with group normalisation (Wu and He, 2018) after each convolution. The parent decoder also receives, at every resolution, a one-channel map of the children: a learned projection of the child decoder features, detached from the child decoder and scaled by a learned gate (Figure 2A).

#### Heads

Each level has the two heads of StarDist (Schmidt et al., 2018; Weigert et al., 2020): an object probability and *R* distances from the voxel to the object boundary along fixed ray directions. A third, semantic head predicts whether a voxel belongs to any object of the level. It adds foreground supervision alongside the centre-weighted StarDist losses, following the broader use of semantic branches in instance segmentation (Cheng et al., 2020; Graham et al., 2019). Inspired by VarifocalNet (H. Zhang et al., 2021), we make the probability target IoU-aware (in the 2D and CT models; the spheroid and synthetic models keep the target of StarDist, Supplementary Table S2). At each object voxel, the target is scaled by the radial overlap of the true and the predicted rays, which in 2D is a smoothed version of the Polar IoU used in PolarMask (Xie et al., 2020). The radial overlap is also trained as a ray loss. Both are defined in Supplementary Section S1.1. In the recipe ablation, each changed AP and JTPR by less than 0.01 (Supplementary Section S5.1); both are kept in the final recipe.

#### Proposals

Proposals are the local maxima of the probability map above a threshold; the rays at each maximum give the size of the object. Unlike StarDist, we do not suppress overlapping polygons: duplicate proposals of one object are resolved later, on the masks (Section 3.5).

### 3.3 Prompted mask refinement

#### Prompts

A proposal at position *c* becomes the Gaussian prompt:

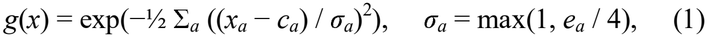

where *e_a_* is the full extent, from the lowest to the highest vertex, of the predicted polygon (in 3D, polyhedron) along axis *a*, so that the prompt follows the anisotropy of the data (Figure 2B). Positions, extents and widths are measured in voxels of the input, also for proposals found on the coarser output grid of the heads. Each prompt has a child and a parent channel. A child proposal fills both channels, so that one prompt asks for the child and for the parent that contains it; a parent proposal fills the parent channel only.

#### Mask refinement

The branch of a level multiplies the decoder features of that level by a gate computed from the prompt, one value per channel and voxel. It also receives the prompt, the offset of every voxel from the prompt centre, and the StarDist probability and rays of the level (without gradient; the rays compressed by a learned 1 × 1 convolution). The parent branch additionally receives the child map of Section 3.2. The offsets give the shallow branch its position relative to the prompt, which its small receptive field cannot provide. A small U-Net then predicts three classes: background, the prompted object and any other object of the level. The third class distinguishes neighbouring instances from background during training. The gradient from the branch into the shared decoder is down-weighted, so that the mask loss shapes the shared features without dominating detection.

#### Full resolution and quality

The branch works on the grid of the StarDist heads. A residual head brings each mask to the input resolution: it upsamples the coarse logits and adds a correction computed from the branch features, full-resolution backbone features, the image and the prompt. As in Mask Scoring R-CNN (Huang et al., 2019), the quality head estimates mask IoU. Its target is the IoU of the coarse mask after upsampling, thresholding and keeping the component at the prompt. The score therefore estimates the accuracy of the coarse mask and serves as a proxy for the refined mask in gating and assembly. On the validation candidates, its Spearman correlation with the IoU of the refined mask is 0.51 for nuclei and 0.63 for cells on HeLaCytoNuc and 0.73 and 0.75 on TissueNet. The backbone runs once per image region and the branch once per prompt, so each prompt costs only a pass of the branch.

### 3.4 Training

#### Prompts during training

Each training crop carries several prompts. A prompt is placed on a child, in both channels, with that child and its parent as targets; parents without children are prompted on themselves, and some prompts are centred on the parent. Centres and widths are jittered. Because test prompts come from the detector, annotated prompts are partly replaced by peaks of the current detector inside the target object, with widths from their predicted rays. Negative prompts, placed on voxels outside all children, have an empty child target and the parent under them as parent target; they teach the branch to reject false detections. Several prompts may fall on the same object, which the consistency term below uses.

#### Detection losses

The probability head is trained with binary cross-entropy on the IoU-aware target and two object-level terms. The first averages the cross-entropy within each object and then over objects, so that small objects weigh as much as large ones. The second, a peak term, compares the maximum probability of each object with the maximum of its target, because a proposal needs one confident peak rather than a good average. The rays are trained with the L1 error weighted by the distance-transform target of StarDist, not by the IoU-aware target, plus the radial overlap loss −log *Q* (Supplementary Eq. S1) with the same weights. The semantic head is trained with cross-entropy and the Lovász loss (Berman et al., 2018). Together these terms form *L*_det_ of each level.

#### Mask and quality losses

The coarse and full-resolution masks are trained with the three-class cross-entropy and the Lovász loss on the prompted object. In 3D, a Dice loss computed per slice of the refined masks is added (Supplementary Table S2). Two prompts on the same object must give the same mask: we penalise the mean squared difference of their coarse mask probabilities, weighted per voxel by the largest of the target and the two predictions and averaged over the prompt pairs of a crop that share a target. For two prompts on different parents, every voxel of parent *i* must prefer its own prompt, through the penalty softplus(*z_j_* − *z_i_*) on the foreground log-odds *z*. These terms form *L*_mask_. The target *q*\* of the quality head is the IoU defined above, computed from the coarse mask and the target object; it is zero for a prompt whose target is empty, such as a negative prompt, so that the gate learns to reject such masks. Besides the squared error, the head is trained with the ranking loss

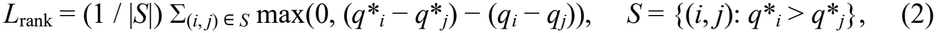

over all prompts of a batch, for each level separately and with pairs across images, where q is the predicted quality. The loss penalises predicted quality differences that are smaller than the target differences; it is zero when no two prompts differ in their target, and the targets carry no gradient. The squared error and the ranking loss form *L*_qual_. At inference, the predicted scores determine which masks are retained and in what order they are assembled (Section 3.5).

#### Nesting losses

Inspired by the within-boundary regularisation of HydraStarDist (De et al., 2025a), whose penalty depends on the predicted probabilities of both levels, we penalise child probability outside the annotated objects, a region fixed by the annotation:

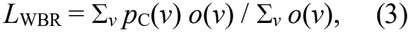

where *p*_C_ is the child probability and *o*(*v*) is one at voxels outside every annotated child and parent and outside regions where the parent annotation is unknown. The term is the mean child probability over this outside region, and zero when the region is empty. Its normaliser does not depend on the prediction, so the gradient per voxel stays bounded, and the detection loss counteracts suppression of the child probability inside annotated children. A containment term *L*_cont_ adds the same outside probability averaged over all voxels and a hinge that keeps the parent probability at the centres of annotated children from falling below its target:

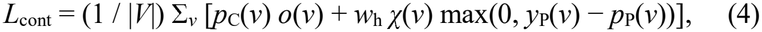

where *V* is the set of voxels of the batch on the output grid of the parent level, to which *p*_C_ is resampled, *p*_P_ is the parent probability, *y*_P_ and *y*_C_ are the distance-transform targets of StarDist for the parent and the child level, χ(*v*) is one where *y*_C_(*v*) > ½, in the central part of an annotated child, and *w*_h_ = 0.15. Supplementary Section S1.2 gives the grid on which both terms are evaluated, the behaviour of the hinge where a level is not annotated and the overlap of both terms with the detection losses. *L*_WBR_ and *L*_cont_ are phased in together with the IoU-aware target (Section 4.4). Both terms are optional and are used in all final models. With full annotation they largely overlap with the detection losses, so they act mainly where an annotation is missing (Section 3.6); their effect is examined in Section 4.8.

#### Total loss and model selection

The detector and the mask refinement branch are trained jointly with

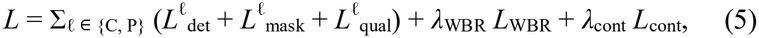

where *C* and *P* denote the child and the parent level, and each per-level term is a weighted sum of the terms above, with the same weights for all datasets except in three respects (Supplementary Table S2): the spheroid and synthetic models use neither the radial overlap term nor the IoU-aware target, and the spheroid, synthetic and KiTS23 models add the per-slice Dice term with weight 0.1. The checkpoint is selected on the validation set by an estimate of what the inference pipeline of Section 3.5 outputs. At each full validation the masks are predicted without quality gates, the gates are calibrated on these predictions, and the score is half the linked JTPR plus half the mean AP of the two levels after the gates; Supplementary Section S1.3 compares this estimate with the exact score. The other inference settings are calibrated after training or fixed (Section 3.5).

### 3.5 Inference and linking

#### Prompting

The StarDist heads run on the whole image or volume, in overlapping tiles where it is large, as in StarDist (Supplementary Section S1.6). Every proposal is then prompted in a region of interest sized from its predicted extent; neighbouring prompts share regions, so that the backbone runs once per region. A parent mask that reaches the border of its region is predicted again in a larger region. Proposals are prompted in order of probability, and one that lies inside the polygon of a stronger proposal of the same level is prompted only if no accepted mask covers it. Each mask is thresholded and reduced to its connected component at the prompt centre; if the centre falls on background, the nearest component within two prompt widths σ (Equation 1) is kept, and otherwise the mask is empty. Masks are drawn at full resolution, and those whose predicted quality falls below a gate are dropped.

#### Assembly

For each level, the masks are written into one label map in order of predicted quality. A mask takes only voxels that no earlier object holds, and it is written only if its largest free connected part holds at least half of its voxels; only that part is written. A mask that shares at least 95% of the smaller of the two masks with an object already written is a second prompt on that object and is dropped. This replaces non-maximum suppression and works for masks of any shape.

#### Links

Each child is linked to the parent that holds the largest share of its voxels, if this share is at least 0.1; when two parents hold the same share, the child goes to the one written first, which has the higher estimated IoU. Otherwise, the child is linked through the prompts. If the written child matches the child mask of a prompt at IoU ≥ 0.5 and the parent mask predicted with that prompt matches a written parent at IoU ≥ 0.25, the child is linked to that parent; if several prompts or parents qualify, the highest IoU decides. Children without such evidence stay unlinked (Figure 2C). On the 2D test sets, 95-99% of the predicted children are linked by the overlap rule, at most 0.5% through the prompts, and the rest stay unlinked, so the prompts act mainly through the parent candidates they contribute (Section 4.8). There is no fallback to the nearest parent, and a parent may receive any number of children. Two optional filters use the nesting directly. A parent is kept only if it holds a minimum share of some child, which removes parent fragments without a child, and a child is kept only if a minimum share of it lies inside parents, which removes, for example, renal masses predicted outside the kidneys. Where parents without children are real, such as anucleate cells, the first filter stays off. Both filters run once, after assembly and before linking, the parent filter first and the child filter on the parents that remain.

#### Calibration

As in StarDist, the inference settings are chosen on the validation set, with the checkpoint metric as objective, half the linked JTPR plus half the mean AP of the two levels (the balanced operating point), which weighs the two aims of the method equally. The quality gate and minimum object size of each level are calibrated at every full validation (Section 3.4), the mask thresholds after training, and the proposal thresholds and nesting filters for the 2D models only; they are fixed for the 3D and CT models (Supplementary Section S1.3; Table S1 lists representative settings).

### 3.6 More levels, partial annotation and volumes

#### More than two levels

A hierarchy of *L* levels runs as its *L* − 1 adjacent pairs, for example nucleolus-nucleus and nucleus-cytoplasm, through one network with shared weights. Constant input channels, one per pair, tell the network which pair the child and parent roles hold, and training batches alternate between the pairs. At inference the pipeline runs once per pair. Each level except the outermost is taken from the pair in which it is the child, and the outermost from the last pair. Adjacent levels are linked by the largest overlap (any non-zero overlap counts, ties go to the parent with the higher label, children without overlap stay unlinked, and there is no prompt fallback). The middle level is predicted in both roles with shared weights, but the two predictions are not explicitly constrained to agree. Overlap-based linking allows a child mask to extend beyond its assigned parent. For the synthetic three-level experiments, we used the final checkpoint at epoch 120 and calibrated the inference settings of each adjacent pair on the validation volumes with the objective of Section 3.5.

#### Partial annotation

If a training image lacks the annotation of a whole level, the loss terms of that level are switched off for it, while the nesting terms use the annotation that exists. If only part of a level is annotated, unannotated regions are marked as unknown and excluded from the voxelwise losses and mask cross-entropy. Supplementary Section S1.4 describes how the remaining terms handle these regions.

#### Volumes

The same network handles 2D images and anisotropic 3D volumes. As in StarDist-3D, the rays follow the anisotropy of the annotated objects, measured from their median extents along each axis in the training data and rounded to an integer, which also sets the output grid of the heads; a model initialised from a checkpoint keeps the ray geometry of that checkpoint. The pooling follows the voxel spacing, and prompts and regions of interest are defined per axis in voxels. Two prompts at different axial positions on the same object are trained to produce the same mask, with the aim of reducing sensitivity to prompt position along elongated objects.

## 4. Experiments

### 4.1 Data

We evaluated CytoNucs on four public 2D microscopy datasets, a 3D microscopy volume, synthetic volumes with three levels and abdominal CT (Table 1). In every dataset the parent level is the outer object and the child level the object it contains. For cells, the parent level, called cytoplasm after the datasets, is the whole-cell mask, which contains the nucleus. CytoNucs checkpoints were selected and its inference settings calibrated on validation data, except that the synthetic experiments used the final checkpoint at epoch 120 (Section 3.6).

**Table 1.**
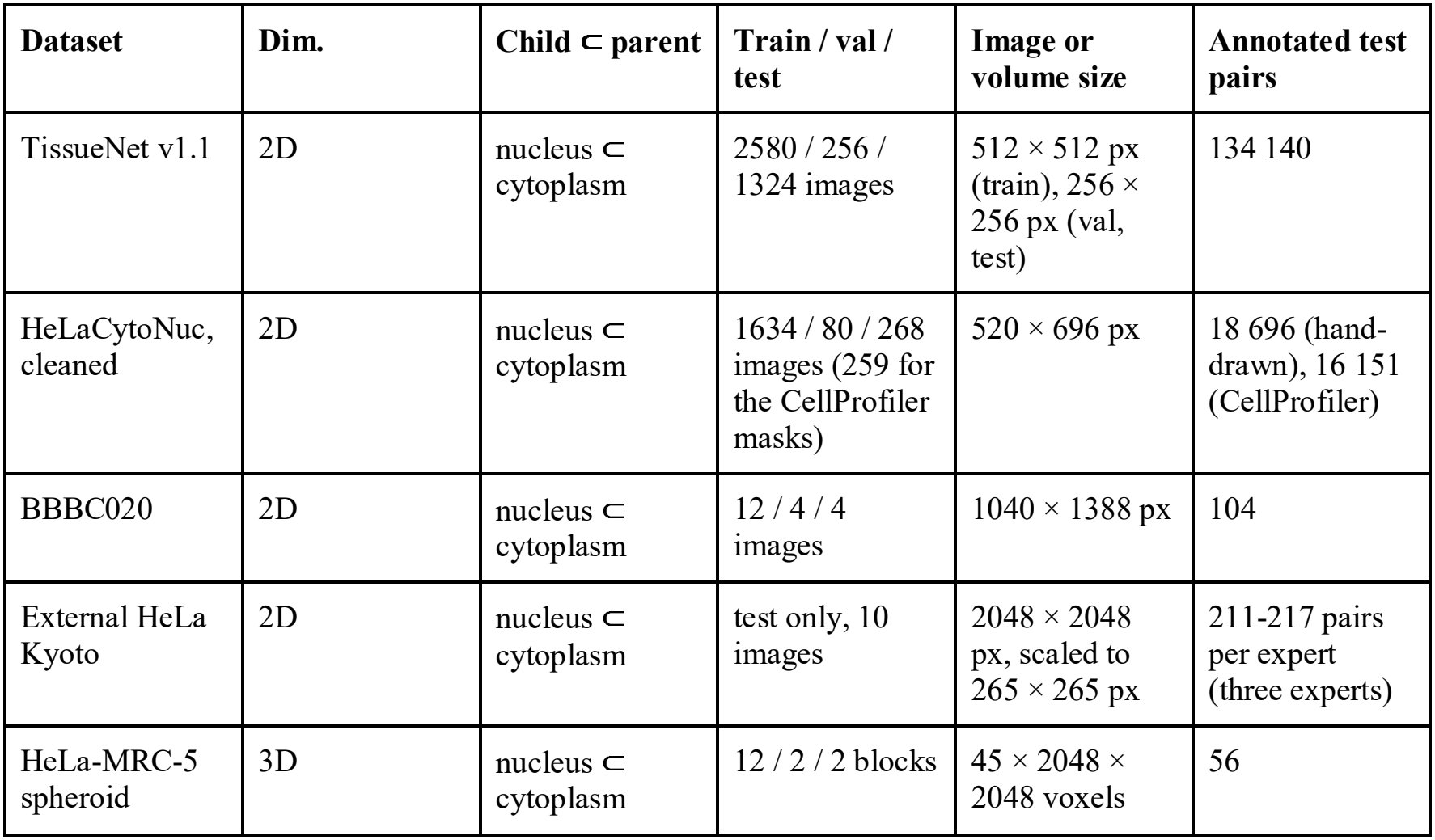
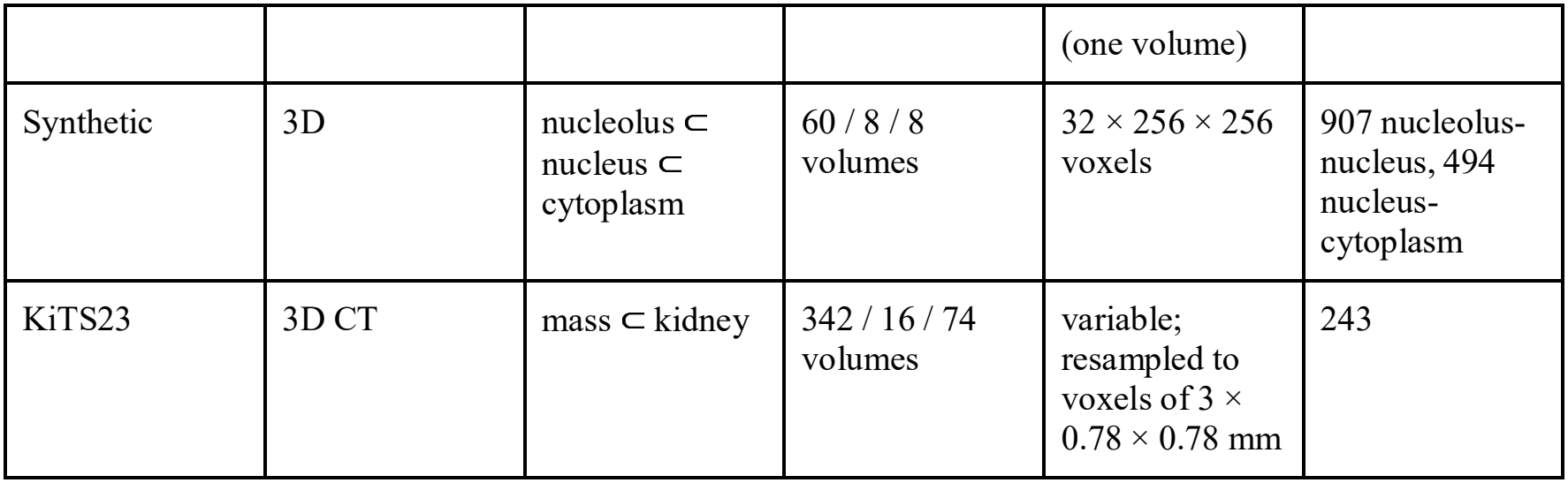
Datasets. Train / val / test: images, blocks or volumes; val counts only those used for checkpoint selection and calibration (KiTS23: 16 of 73 validation cases; all 73 served for the error analysis behind the containment filter, Supplementary Section S1.3). Annotated test pairs: child-parent pairs in the test annotation, the denominator of JTPR (Section 4.2).

| **Dataset** | **Dim.** | **Child ⊂ parent** | **Train / val / test** | **Image or volume size** | **Annotated test pairs** |
|---|---|---|---|---|---|
| TissueNet v1.1 | 2D | nucleus ⊂ cytoplasm | 2580 / 256 / 1324 images | 512 × 512 px (train), 256 × 256 px (val, test) | 134 140 |
| HeLaCytoNuc, cleaned | 2D | nucleus ⊂ cytoplasm | 1634 / 80 / 268 images (259 for the CellProfiler masks) | 520 × 696 px | 18 696 (hand-drawn), 16 151 (CellProfiler) |
| BBBC020 | 2D | nucleus ⊂ cytoplasm | 12 / 4 / 4 images | 1040 × 1388 px | 104 |
| External HeLa Kyoto | 2D | nucleus ⊂ cytoplasm | test only, 10 images | 2048 × 2048 px, scaled to 265 × 265 px | 211-217 pairs per expert (three experts) |
| HeLa-MRC-5 spheroid | 3D | nucleus ⊂ cytoplasm | 12 / 2 / 2 blocks | 45 × 2048 × 2048 voxels (one volume) | 56 |
| Synthetic | 3D | nucleolus ⊂ nucleus ⊂ cytoplasm | 60 / 8 / 8 volumes | 32 × 256 × 256 voxels | 907 nucleolus-nucleus, 494 nucleus-cytoplasm |
| KiTS23 | 3D CT | mass ⊂ kidney | 342 / 16 / 74 volumes | variable; resampled to voxels of 3 × 0.78 × 0.78 mm | 243 |

#### TissueNet

TissueNet v1.1 (Greenwald et al., 2022) contains multiplexed tissue images from several imaging platforms, with a nuclear and a membrane channel and annotations of nuclei and whole cells. We merge the two channels into one colour image and use the published splits: 2580 training images of 512 × 512 pixels and 1324 test tiles of 256 × 256 pixels; 256 of the 3118 validation tiles, drawn at random, serve for checkpoint selection and calibration. The remaining 2862 validation tiles, which we did not use for training, checkpoint selection or calibration, serve as additional evaluation tiles (Section 4.5). They are separated from the selection tiles by tile, not by source image: 2806 of them come from the 15 experiments that also contribute selection tiles, so they test other tiles of largely the same experiments rather than transfer to new ones. Each nucleus is paired with the cell that holds the largest share of it, provided at least half of the nucleus lies in cells, which holds for 99% of the test nuclei.

#### HeLaCytoNuc

HeLaCytoNuc (De et al., 2024) contains 520 × 696 colour images of HeLa cells with annotated nuclei and cytoplasm, split 70/20/10 into 1873 training, 535 validation and 268 test images. The training and validation masks were produced with CellProfiler; the test images were annotated by hand, and their CellProfiler masks serve as an alternative annotation of the same test images. Scored against the hand-drawn masks of the same 259 images, the CellProfiler masks reach AP of 0.668 for nuclei and 0.498 for cells and a linked JTPR of 0.849 (Section 4.2), a reference for the agreement between the two annotations. These masks come from the CellProfiler pipeline with which the dataset authors annotated the whole dataset, test images included, so their agreement is not the score of a method on held-out images; the dataset description does not state whether the hand-drawn masks were drawn from scratch or by correcting the CellProfiler output. On some training and validation images, CellProfiler annotated only a few of the visible cells, so we exclude images in which fewer than half of the visible nuclei are annotated (239 training images, 48 of the 128 validation images drawn at random from the 535 for checkpoint selection and calibration, and 9 CellProfiler test images). We also relabel three hand-drawn test masks whose 8-bit labels had overflowed (Supplementary Section S2.1). All models trained or fine-tuned on HeLaCytoNuc use the cleaned training set, and all methods are evaluated on the corrected test sets.

#### BBBC020

BBBC020 (Ljosa et al., 2012) provides cell and nuclear annotations for 20 of its 25 images of murine bone-marrow macrophages (DAPI and CD11b); its website reports missing nuclear-outline images. We split the images at random into 12 training, 4 validation and 4 test images. Cells without an annotated nucleus are regions of unknown nuclear annotation: they are ignored by the nuclear terms in training, and predicted nuclei inside them are left out of the scores. With only 104 annotated pairs in its test images, BBBC020 serves as a small additional test set (Table 1).

#### External HeLa Kyoto test set

Ten confocal images of HeLa Kyoto cells (2048 × 2048 pixels of 0.103 µm) released with an earlier study (Hollandi et al., 2024; Piccinini and Diosdi, 2024a), with nuclei and cells annotated manually by three experts, serve as an external test set for the HeLaCytoNuc models. The input follows the HeLaCytoNuc convention, with the cell stain (Alexa Fluor 488) in the red channel, an empty green channel and DAPI in the blue channel, and the images are scaled by 0.1292 so that their median nuclear diameter matches that of the HeLaCytoNuc training masks. This single factor, taken from the experts’ annotation, plays the role of the object diameter given to Cellpose. Predictions are enlarged back and scored at the native resolution against each expert (Supplementary Section S4.12).

#### HeLa-MRC-5 spheroid

Nuclei and cytoplasm were annotated manually in a light-sheet microscopy volume of a co-culture spheroid comprising HeLa Kyoto cells and MRC-5 human lung fibroblasts. The images were released with an earlier study (Hollandi et al., 2024) and are publicly available (Piccinini and Diosdi, 2024b). For acquisition 012, we merged the four source RGB stacks into one RGB volume of 45 × 2048 × 2048 voxels (Z × Y × X), with a lateral pixel size of 0.144 µm and a z-step of 3.7 µm (Supplementary Section S2.4). To evaluate spatially held-out regions, the volume is divided laterally into blocks that span its full depth: 12 for training, 2 for validation and 2 for testing, with 56 annotated nucleus-cytoplasm pairs in the test blocks; block coordinates and the treatment of objects crossing block borders are given in Supplementary Section S2.4. The spheroid occupies the central blocks; seven of the twelve training blocks lie outside it and contain no annotated objects. Training uses the volume at half lateral resolution; predictions are scored at the resolution of the annotation.

#### Synthetic three-level volumes

No annotated three-level data are available to us, so we generated 76 volumes of 32 × 256 × 256 voxels (60 training, 8 validation and 8 test) with nucleoli inside nuclei inside cells. Each cell is resampled with its nuclei from an annotated cell of the training blocks of the spheroid and given a new outline and position, and nucleoli, which are not annotated anywhere, are added with assumed numbers, sizes and darkness (Supplementary Section S2.2; the generator is released as dataset_prep/synthetic). The test volumes contain 907 nucleolus-nucleus and 494 nucleus-cytoplasm pairs. All splits draw their donor cells from the same pool, so the experiment tests the three-level mechanism, not the segmentation of real nucleoli.

#### KiTS23

KiTS23 (Heller et al., 2023; KiTS23, 2023) provides de-identified abdominal CT scans with consensus segmentations of kidneys, tumours and cysts. We define the parent level as the kidney, a connected region of kidney, tumour and cyst voxels, and the child level as the renal mass, a connected tumour or cyst inside it, so that every mass has its kidney as parent. The volumes are resampled to 3 × 0.78 × 0.78 mm, clipped to an intensity window of -200 to 400 HU and cropped to the body without using the annotation. The 489 cases of the public KiTS23 training cohort (KiTS23, 2023) are split at random into 342 training, 73 validation and 74 test cases; 16 of the validation cases serve for checkpoint selection and calibration, and all 73 for the error analysis that fixed the containment filter (Supplementary Section S1.3).

### 4.2 Metrics

#### Per-level accuracy

In each test image, predicted and annotated objects of a level are matched one-to-one at an IoU threshold τ, as in the evaluations of StarDist and Cellpose: a Hungarian assignment maximises the number of matches above τ and then their summed IoU. Following their convention, we call the mean matching accuracy over ten IoU thresholds AP; it is not the area under the precision-recall curve of confidence-ranked detections used, for example, in COCO (Lin et al., 2014). With the counts pooled over all test images, it is

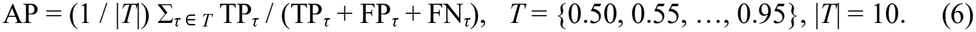

#### Linked JTPR

Let *A* be the set of annotated pairs (*c*, *p*) of a child and its parent, *m* the one-to-one matching described above, performed at IoU 0.5 separately for each level and image, and ℓ the parent that the prediction assigns to a predicted child. A pair is a joint true positive when both objects are found and the prediction links them (Figure 1B):

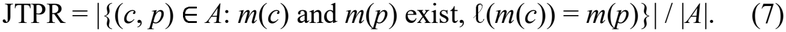

Both counts are summed over all test images. Pair precision is the share of the predicted links that join a matched child to its matched parent, and pair F1 is the harmonic mean of pair precision and linked JTPR. IoU 0.5 is used throughout; Section 4.5 repeats the comparison at 0.3 and 0.7. The joint rate of HydraStarDist (De et al., 2025a) counts a pair when both objects are found, without the link. Supplementary Table S6 reports the corresponding child- and parent-based rates for the 2D microscopy comparisons. Annotated pairs come from the annotation, or, where it gives none, from the parent that holds the largest share of the child (on TissueNet only if at least half of the child lies in parents, Section 4.1). For methods that output no links, each predicted child is linked to the predicted parent it overlaps most, provided the overlap exceeds 1% of the child (on a tie, the parent with the lower label), and otherwise to the parent whose centroid is nearest to its own if they are at most 100 pixels or voxels apart, measured in voxel units without correction for anisotropy. This fallback makes at most 0.8% of the links on TissueNet, 3.6-7.4% on BBBC020 and 0.5-10.9% on HeLaCytoNuc; without it the linked JTPR of every method changes by at most 0.001, and the links it adds are mostly wrong, so it lowers the pair precision of these methods (Section 4.5). Linking the masks of CytoNucs by the same rule instead of its own links changes its linked JTPR by at most 0.001 on TissueNet, HeLaCytoNuc and BBBC020 and lowers its pair precision by 0.006-0.011 (Supplementary Section S4.5), so the comparison of linked JTPR does not depend on the linking rule. On KiTS23, the linked JTPR of the baselines is the same without the fallback and with its radius measured in physical units, as is that of StarDist-3D on the spheroid for each of its three training seeds (Supplementary Section S4.5).

#### Failure categories

An annotated pair that is not a joint true positive fails in one of three ways: the child is not matched at IoU 0.5 (child unmatched), the child is matched but its parent is not (parent unmatched), or both are matched but the prediction links the child to another parent or to none (wrong or missing link). We report the shares of the annotated pairs in each case; with JTPR they sum to one. Predicted objects with more than half of their voxels in regions of unknown annotation are removed before matching and left out of all scores.

### 4.3 Baselines

#### Per-level models

StarDist (Schmidt et al., 2018; Weigert et al., 2020) is trained as one model per level, at two budgets: the default StarDist U-Net (depth 3, 32 filters, 8 crops per step), and a variant with the backbone size and training length of CytoNucs (depth 4, 64 filters, 32 crops per step, 400 epochs of 100 steps). Each per-level model thus matches CytoNucs in backbone depth and width, crops per step and training steps, so the two models together train for twice as many steps as CytoNucs. Compared with the default recipe, the larger budget gives StarDist practically the same scores on HeLaCytoNuc, higher AP on TissueNet and lower JTPR on BBBC020 (Supplementary Table S13). Cellpose 3 (Stringer and Pachitariu, 2025) is fine-tuned per level from the pretrained cyto3 (cells) and nuclei models with its own recipe for 300 epochs of 800 crops and the mean diameter of the training masks, and is also evaluated with the pretrained models alone, which estimate the diameter per image. Cellpose-SAM (Pachitariu et al., 2025), which uses the SAM ViT-L image encoder (305 M parameters per model), is fine-tuned in the same way from its pretrained weights with the recipe of Cellpose 4 (100 epochs of 800 crops of 256 px), without a diameter, at the scale of the images. The thresholds of every baseline, including HydraStarDist below, are chosen on the validation set with the objective of its own code (Supplementary Section S4.3), none of which uses JTPR; CytoNucs is calibrated for half JTPR plus half AP (Section 3.5). To separate the methods from their operating points, StarDist, HydraStarDist, fine-tuned Cellpose, Cellpose-SAM and InstanSeg are also calibrated for the objective of CytoNucs, for each of their three training seeds: each searches its own thresholds on the validation set and keeps the child and parent settings with the highest half linked JTPR plus half mean AP, with links assigned by the rule of Section 4.2 or, for InstanSeg, by its own linking (Supplementary Section S4.3). This recalibration changes only inference settings: each baseline keeps the checkpoint retained by its own training code, whereas the checkpoint of CytoNucs is selected with its balanced objective (Section 3.4).

#### Joint model

HydraStarDist (De et al., 2025a,b) is trained with the authors’ code as published (400 epochs, 32 crops per step, Adam (Kingma and Ba, 2015) with learning rate 3·10^−4^ and decay on plateau), with our augmentation and the 2 × 2 output grid of the other StarDist models. A gradient check showed that the within-boundary regularisation in the released code (napari-hydra, commit c68ae35) has zero gradient, so HydraStarDist trains without it (Supplementary Section S3.1). We therefore also report HydraStarDist+WBR, trained with our differentiable implementation of the loss of their Eq. 5, computed on the probability maps of the two branches in place of binary masks and with its ratio capped at 0.99. In a single run on the TissueNet test tiles, HydraStarDist+WBR reached AP 0.010 for nuclei and 0.100 for whole cells and a linked JTPR of 0.021. On HeLaCytoNuc, its linked JTPR was 0.716, compared with 0.702 without the regularisation (Supplementary Table S13).

#### 3D and CT

On the spheroid we compare with StarDist-3D, trained per level with the augmentation of CytoNucs, as a U-Net at full and half lateral resolution, with a ResNet backbone, and with a larger U-Net using 64 base filters at half lateral resolution. The latter was evaluated under both training protocols of CytoNucs. Thresholds were optimised on the validation blocks. We also compare with Cellpose 3D, fine-tuned per level from the cyto3 and nuclei models on the XY planes and every eighth XZ and YZ plane, whose mode (3D flows or stitched planes) and thresholds were selected per level on the validation blocks. Cellpose-SAM is fine-tuned separately for each level on the same training planes as Cellpose 3D, with the inference mode and thresholds selected by validation AP (Supplementary Table S16). For both Cellpose models on KiTS23, a containment filter retains masses with at least 50% of their volume inside a predicted kidney, with this threshold selected by validation mass AP. On the synthetic volumes, StarDist-3D is trained once per level, for nucleoli, nuclei and cytoplasm, with the crop size, batch size, number of training steps, backbone depth and width and augmentation of the three-level CytoNucs model, with thresholds from its own search on the validation volumes, and adjacent levels are linked by the rule of Section 4.2. On KiTS23 we add nnU-Net v2 (Isensee et al., 2021) in its 3d_fullres configuration, as a single model (fold 0) trained on the kidney, tumour and cyst labels of the training split with the validation cases as its validation fold and the default schedule, and applied with its default mirroring test-time augmentation and without its postprocessing step; its output is turned into kidney and mass instances by the rule that defines our labels. For partial annotation (Section 4.7), StarDist-3D is trained on the same selected cells and unknown masks as CytoNucs in two variants: with unknown voxels taken as background, and with a masked loss (ours) that leaves unknown voxels out of every loss term, namely the probability cross-entropy, the distance loss and the background regulariser of the distances. The masked terms are normalised over the known voxels, so that with full annotation they equal the losses of StarDist, and foreground crops are drawn only around annotated objects. Both variants take their checkpoint and thresholds from the fully annotated validation blocks, as CytoNucs does.

#### InstanSeg

InstanSeg (Goldsborough et al., 2024a) predicts both levels with one network and links each cell to its nucleus. We train it from scratch on each dataset with its own code and default recipe, keeping the checkpoint with the best F1 of its own validation, choose its two post-processing thresholds on the validation set and score its own links. InstanSeg builds each mask in a window of 128 pixels around its seed, which most BBBC020 cells exceed; on this dataset its input is therefore downscaled four-fold through its own pixel-size setting, and the masks are scored at the native resolution. We also apply its pretrained model for fluorescent nuclei and cells, with the pixel size and the two thresholds chosen on the validation set. Supplementary Table S16 lists the training settings of all baselines.

### 4.4 Implementation details

CytoNucs is implemented in TensorFlow 2.18 and trained on one NVIDIA RTX A5000 with 24 GB. The backbone is a U-Net of depth 4 with 64 base filters in 2D and 32 in 3D and group normalisation, pooled 2 × 2 at each level in 2D and by (1, 2, 2), (2, 2, 2), (2, 2, 2) and (1, 2, 2) in 3D; each level has 32 rays, evenly spaced in 2D and on a golden spiral scaled by the ray anisotropy in 3D. The mask branch has 64 filters and two refinement blocks, and its gradient into the shared decoder is scaled by 0.1. The refinement ROI is the larger of 256 × 256 pixels (160 × 160 laterally on the spheroid, 64 × 256 × 256 on KiTS23) and three times the longest ray extent of the prompt, capped at 1.5 times the 99th-percentile extent of large training objects; for cells it is doubled, at most twice, along a face that the mask touches; training uses three prompts per crop (two on KiTS23; Supplementary Table S16). We train with AdamW (Loshchilov and Hutter, 2019) at a learning rate of 3·10^−4^ after a three-epoch warm-up, decaying by a factor of 0.85 every 6667 steps (5000 in 3D), with weight decay 0.05 on the kernels, and validate and test with an exponential moving average of the weights (decay 0.999). In 2D a step holds 32 crops of 256 × 256 pixels with three prompts each, and training runs for 400 epochs of 100 steps; crops are centred on a random object with probability 0.9. Augmentation consists of flips and 90° rotations, elastic deformation, intensity scaling and offset, gamma, blur and Gaussian noise. Images are normalised per channel to their 1st and 99.8th percentiles.

Detector prompts replace annotated ones from epoch 10, in the last prompt slot and with probability 0.25 in the others; negative prompts are drawn with probability 0.1. The IoU-aware target and the nesting terms are switched on at epoch 30 and phased in linearly until epoch 60. A full validation for checkpoint selection and gate calibration (Section 3.4) runs every 40 epochs (every 20 for the spheroid). The models on the synthetic volumes (Section 4.7) are trained for 120 epochs without weight decay and without the moving average of the weights, and are evaluated at their last epoch, with the gates and thresholds calibrated on the validation volumes. In 3D, the encoder starts at 32 filters and a step holds two crops. Spheroid crops are 16 × 160 × 160 voxels, without the radial overlap terms. The main spheroid model (Section 4.6) is trained for 1000 epochs from a network pretrained for 40 epochs on the synthetic volumes, as is StarDist-3D (Supplementary Table S16), with 30% of its training crops drawn from them; the models with reduced annotation (Section 4.7), including the from-scratch model, are trained for 200 epochs without pretraining. KiTS23 crops are 48 × 192 × 192 voxels, and training runs for 600 epochs, with crops centred on a mass in 40% and on a kidney in 30% of the steps. The 2D network has 44.9 million parameters. All loss weights are listed in Supplementary Table S2.

#### AI-assisted software development

Claude Opus 5.5 (Anthropic) was used as a programming assistant during the development of CytoNucs, supporting code implementation, debugging and refinement. The authors directed the development process, reviewed and modified the AI-assisted code, and retained responsibility for the final implementation and its reported results. The source code and experimental configurations are publicly available to support reproducibility.

### 4.5 2D results

#### Common calibration objective

We compared CytoNucs and five trained baselines at a common validation objective that gave equal weight to linked JTPR and mean per-level AP (Table 2, Figure 3A). On TissueNet, CytoNucs recovered more annotated pairs than InstanSeg (linked JTPR 0.887 vs 0.872, 95% bootstrap interval for the difference 0.006 to 0.033), and both reached a pair F1 of 0.871. On the manually annotated HeLaCytoNuc test set, their pair recall was similar (0.739 vs 0.735, interval −0.004 to 0.011), although CytoNucs achieved higher whole-cell AP (0.325 vs 0.290). CytoNucs had the highest mean pair F1 on both the manual and CellProfiler annotations. Adding the two nesting filters of CytoNucs (Section 3.5) to this calibration raised the linked JTPR of StarDist, HydraStarDist and both fine-tuned Cellpose models by at most 0.010, leaving each below CytoNucs on every dataset; with them, fine-tuned Cellpose reached a whole-cell AP of 0.426 on the CellProfiler masks, against 0.422 for CytoNucs (Supplementary Section S4.3).

**Table 2.** Nucleus and whole-cell segmentation and pair recovery on the 2D microscopy test sets. AP averages TP/(TP + FP + FN) over IoU thresholds of 0.50-0.95 (Equation 6). Linked JTPR, pair precision and pair F1 assess correctly segmented and linked pairs. Arrows show each baseline at its original settings and after validation calibration for the common objective (Section 4.3). Values are means over three training seeds, with SD given for the calibrated settings. CytoNucs is shown at its balanced operating point. The two HeLaCytoNuc evaluations use the corrected manual and CellProfiler annotations of the cleaned test split. On the external HeLa Kyoto images, the frozen HeLaCytoNuc models keep the weights and inference settings chosen on HeLaCytoNuc (for the baselines, both their original and calibrated settings), and one image scale derived from the experts’ nuclear annotations is applied to all methods. Scores are averaged over the three experts within each training seed, and SD is across seeds.

| **Data** | **Method** | **AP nuc** | **AP cell** | **Linked JTPR (pair recall)** | **Pair precision** | **Pair F1** |
|---|---|---|---|---|---|---|
| TissueNet | CytoNucs | 0.648 ± 0.004 | 0.529 ± 0.007 | 0.887 ± 0.002 | 0.855 ± 0.005 | 0.871 ± 0.003 |
| TissueNet | StarDist, CytoNucs budget | 0.630 → 0.628 ± 0.002 | 0.509 → 0.504 ± 0.002 | 0.836 → 0.866 ± 0.001 | 0.887 → 0.860 ± 0.000 | 0.861 → 0.863 ± 0.001 |
| TissueNet | HydraStarDist | 0.641 → 0.638 ± 0.001 | 0.518 → 0.514 ± 0.004 | 0.840 → 0.869 ± 0.000 | 0.895 → 0.867 ± 0.000 | 0.867 → 0.868 ± 0.000 |
| TissueNet | Cellpose 3, fine-tuned | 0.608 → 0.605 ± 0.000 | 0.501 → 0.496 ± 0.001 | 0.836 → 0.847 ± 0.001 | 0.889 → 0.884 ± 0.001 | 0.861 → 0.865 ± 0.000 |
| TissueNet | InstanSeg | 0.642 → 0.636 ± 0.008 | 0.500 → 0.494 ± 0.007 | 0.863 → 0.872 ± 0.005 | 0.887 → 0.871 ± 0.002 | 0.875 → 0.871 ± 0.003 |
| TissueNet | Cellpose-SAM, fine-tuned | 0.597 → 0.592 ± 0.000 | 0.512 → 0.505 ± 0.001 | 0.853 → 0.862 ± 0.001 | 0.880 → 0.871 ± 0.001 | 0.866 → 0.867 ± 0.001 |
| HeLaCytoNuc | CytoNucs | 0.490 ± 0.005 | 0.325 ± 0.002 | 0.739 ± 0.004 | 0.755 ± 0.002 | 0.747 ± 0.001 |
| HeLaCytoNuc | StarDist, CytoNucs budget | 0.479 → 0.476 ± 0.003 | 0.260 → 0.255 ± 0.023 | 0.696 → 0.721 ± 0.008 | 0.718 → 0.711 ± 0.014 | 0.707 → 0.716 ± 0.010 |
| HeLaCytoNuc | HydraStarDist | 0.483 → 0.480 ± 0.004 | 0.275 → 0.269 ± 0.004 | 0.702 → 0.729 ± 0.005 | 0.715 → 0.720 ± 0.008 | 0.709 → 0.724 ± 0.002 |
| HeLaCytoNuc | Cellpose 3, fine-tuned | 0.479 → 0.478 ± 0.020 | 0.333 → 0.320 ± 0.001 | 0.677 → 0.713 ± 0.003 | 0.722 → 0.746 ± 0.012 | 0.699 → 0.729 ± 0.006 |
| HeLaCytoNuc | InstanSeg | 0.494 → 0.493 ± 0.005 | 0.286 → 0.290 ± 0.004 | 0.716 → 0.735 ± 0.004 | 0.720 → 0.731 ± 0.008 | 0.718 → 0.733 ± 0.005 |
| HeLaCytoNuc | Cellpose-SAM, fine-tuned | 0.492 → 0.477 ± 0.025 | 0.318 → 0.306 ± 0.001 | 0.693 → 0.719 ± 0.004 | 0.730 → 0.747 ± 0.010 | 0.711 → 0.733 ± 0.003 |
| HeLaCytoNuc, CellProfiler masks | CytoNucs | 0.695 ± 0.002 | 0.422 ± 0.003 | 0.838 ± 0.000 | 0.806 ± 0.004 | 0.822 ± 0.002 |
| HeLaCytoNuc, CellProfiler masks | StarDist, CytoNucs budget | 0.674 → 0.664 ± 0.003 | 0.272 → 0.265 ± 0.037 | 0.764 → 0.784 ± 0.019 | 0.746 → 0.735 ± 0.025 | 0.755 → 0.759 ± 0.022 |
| HeLaCytoNuc, CellProfiler masks | HydraStarDist | 0.646 → 0.639 ± 0.005 | 0.299 → 0.290 ± 0.008 | 0.773 → 0.798 ± 0.004 | 0.747 → 0.750 ± 0.009 | 0.760 → 0.773 ± 0.003 |
| HeLaCytoNuc, CellProfiler masks | Cellpose 3, fine-tuned | 0.673 → 0.671 ± 0.009 | 0.434 → 0.417 ± 0.001 | 0.780 → 0.815 ± 0.002 | 0.777 → 0.805 ± 0.011 | 0.778 → 0.810 ± 0.005 |
| HeLaCytoNuc, CellProfiler masks | InstanSeg | 0.682 → 0.678 ± 0.004 | 0.364 → 0.367 ± 0.002 | 0.806 → 0.824 ± 0.003 | 0.765 → 0.773 ± 0.007 | 0.785 → 0.798 ± 0.004 |
| HeLaCytoNuc, CellProfiler masks | Cellpose-SAM, fine-tuned | 0.667 → 0.663 ± 0.011 | 0.426 → 0.409 ± 0.001 | 0.789 → 0.818 ± 0.004 | 0.788 → 0.806 ± 0.010 | 0.789 → 0.812 ± 0.004 |
| BBBC020 | CytoNucs | 0.533 ± 0.007 | 0.467 ± 0.003 | 0.923 ± 0.010 | 0.694 ± 0.004 | 0.792 ± 0.005 |
| BBBC020 | StarDist, CytoNucs budget | 0.532 → 0.532 ± 0.023 | 0.354 → 0.301 ± 0.017 | 0.667 → 0.827 ± 0.010 | 0.657 → 0.616 ± 0.006 | 0.661 → 0.706 ± 0.006 |
| BBBC020 | HydraStarDist | 0.534 → 0.534 ± 0.013 | 0.320 → 0.234 ± 0.015 | 0.747 → 0.862 ± 0.039 | 0.678 → 0.636 ± 0.015 | 0.710 → 0.732 ± 0.022 |
| BBBC020 | Cellpose 3, fine-tuned | 0.577 → 0.577 ± 0.001 | 0.561 → 0.561 ± 0.004 | 0.891 → 0.891 ± 0.011 | 0.825 → 0.825 ± 0.004 | 0.857 → 0.857 ± 0.005 |
| BBBC020 | InstanSeg | 0.497 → 0.493 ± 0.014 | 0.327 → 0.323 ± 0.023 | 0.881 → 0.885 ± 0.017 | 0.597 → 0.592 ± 0.020 | 0.712 → 0.710 ± 0.019 |
| BBBC020 | Cellpose-SAM, fine-tuned | 0.598 → 0.598 ± 0.011 | 0.507 → 0.501 ± 0.008 | 0.821 → 0.830 ± 0.015 | 0.785 → 0.778 ± 0.010 | 0.803 → 0.803 ± 0.008 |
| External HeLa Kyoto | CytoNucs | 0.532 ± 0.015 | 0.469 ± 0.014 | 0.846 ± 0.015 | 0.887 ± 0.011 | 0.866 ± 0.012 |
| External HeLa Kyoto | StarDist, CytoNucs budget | 0.469 → 0.502 ± 0.009 | 0.422 → 0.439 ± 0.022 | 0.737 → 0.837 ± 0.033 | 0.883 → 0.865 ± 0.015 | 0.803 → 0.851 ± 0.024 |
| External HeLa Kyoto | HydraStarDist | 0.534 → 0.541 ± 0.043 | 0.422 → 0.440 ± 0.005 | 0.784 → 0.843 ± 0.021 | 0.901 → 0.884 ± 0.020 | 0.838 → 0.863 ± 0.006 |
| External HeLa Kyoto | Cellpose 3, fine-tuned | 0.394 → 0.397 ± 0.057 | 0.375 → 0.374 ± 0.017 | 0.662 → 0.692 ± 0.044 | 0.859 → 0.830 ± 0.045 | 0.748 → 0.755 ± 0.045 |
| External HeLa Kyoto | InstanSeg | 0.464 → 0.489 ± 0.027 | 0.348 → 0.362 ± 0.030 | 0.696 → 0.743 ± 0.029 | 0.810 → 0.813 ± 0.016 | 0.748 → 0.776 ± 0.014 |
| External HeLa Kyoto | Cellpose-SAM, fine-tuned | 0.527 → 0.497 ± 0.079 | 0.408 → 0.410 ± 0.006 | 0.755 → 0.792 ± 0.017 | 0.877 → 0.838 ± 0.028 | 0.812 → 0.814 ± 0.022 |

**Figure 3.**
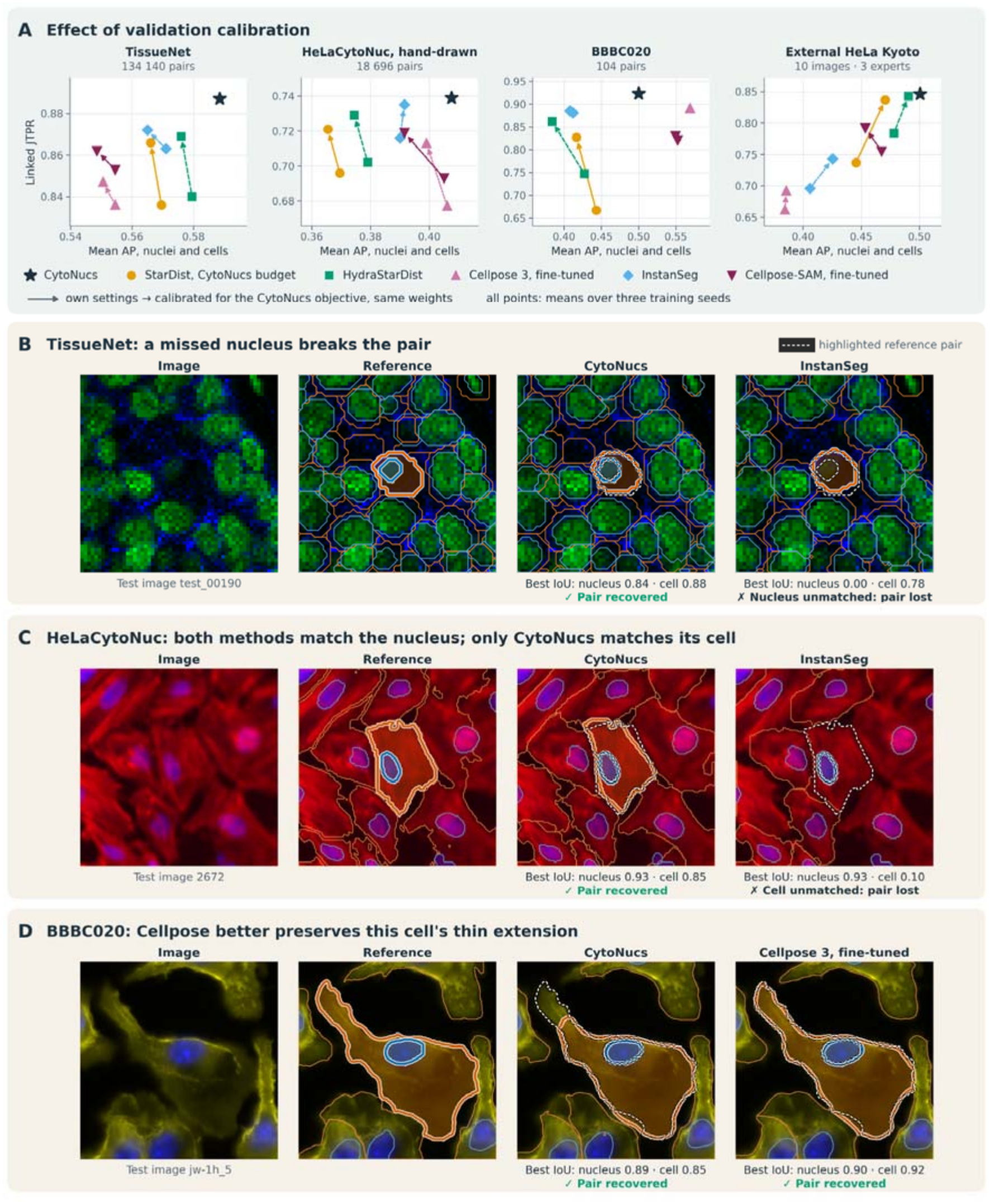
Pair recovery and segmentation accuracy in 2D microscopy. **(A)** Mean nucleus and whole-cell AP versus linked JTPR on TissueNet, HeLaCytoNuc (hand-drawn test), BBBC020 and the external HeLa Kyoto images (mean over three experts). Arrows connect each baseline’s original and calibrated settings with the same model weights; on HeLa Kyoto the HeLaCytoNuc models are applied unchanged. Points are means over three training seeds. Axis ranges differ by dataset. (B-D) Example pairs at the original settings. On TissueNet, InstanSeg recovers the cell but misses its nucleus **(B)**. On HeLaCytoNuc, both methods recover the nucleus, but only CytoNucs recovers the cell **(C)**. On BBBC020, both recover the pair, and Cellpose better follows a thin cell extension **(D)**. Nuclei are blue and cells vermilion. Dashed outlines show the reference masks. IoUs and pair outcomes were computed on the full images before cropping.

On BBBC020, CytoNucs recovered more pairs than fine-tuned Cellpose (linked JTPR 0.923 vs 0.891, 95% interval for the difference 0.008 to 0.058; with only four test images, a bootstrap over the 104 pairs of the first training seeds gives a wider interval, 0.000 to 0.087, Supplementary Section S4.4). Fine-tuned Cellpose achieved higher pair precision (0.825 vs 0.694) and pair F1 (0.857 vs 0.792). Bootstrap intervals account for variation across training seeds and test images, or imaging experiments for TissueNet (Supplementary Table S12).

On ten external HeLa Kyoto images, we evaluated the frozen HeLaCytoNuc models against annotations from three experts, with the image scale derived from the experts’ nuclear annotations (Section 4.1). Model weights and inference thresholds were fixed on HeLaCytoNuc. At matched calibration, CytoNucs, HydraStarDist and StarDist recovered similar fractions of reference pairs (0.846, 0.843 and 0.837; Table 2), and CytoNucs had the highest whole-cell AP (0.469 vs 0.440). Mean linked JTPR between experts was 0.920 (Supplementary Section S4.12).

#### Method-specific calibration

At each method’s original settings, CytoNucs had the highest mean linked JTPR on the TissueNet test and additional evaluation tiles and on both HeLaCytoNuc annotations (Supplementary Table S13, Figure 3A). The margin depended on calibration. On the manually annotated HeLaCytoNuc test, for example, CytoNucs recovered 0.739 of reference pairs, compared with 0.716 for InstanSeg at its original settings and 0.735 after calibration to the common objective (Table 2). On BBBC020, pretrained Cellpose recovered one more pair than CytoNucs (0.933 vs 0.923).

#### Operating points

Calibrating the CytoNucs quality gates and minimum sizes for AP alone, with the checkpoint and all other settings kept (Supplementary Section S1.3), had different effects across datasets. On TissueNet, AP-only calibration raised nuclear AP to 0.669 and whole-cell AP to 0.541, both above the best baseline values at the baselines’ original settings. Linked JTPR fell from 0.887 to 0.851. On manually annotated HeLaCytoNuc, whole-cell AP rose to 0.333, comparable to fine-tuned Cellpose, but linked JTPR fell from 0.739 to 0.648. The stricter gates discarded correctly detected cells: the fraction of reference pairs with a matched nucleus but no matched cell rose from 15.2% to 23.5%. On BBBC020, AP-only calibration lowered both whole-cell AP and pair recall. Flip test-time augmentation changed all scores by at most 0.005 (Supplementary Section S4.3).

#### Matching threshold

At their original settings, CytoNucs retained the highest linked JTPR among the methods evaluated at IoU 0.3 and 0.7 on TissueNet, HeLaCytoNuc and the external HeLa Kyoto images (Supplementary Table S5). On manually annotated HeLaCytoNuc, recalibrated StarDist and HydraStarDist matched or slightly exceeded CytoNucs at IoU 0.3, but both fell behind at IoU 0.7 (0.371 and 0.430 vs 0.478). Averaged over IoU 0.50-0.95, CytoNucs remained first on HeLaCytoNuc and TissueNet. On BBBC020, its mean linked JTPR was close to fine-tuned Cellpose (0.554 vs 0.556), while pretrained Cellpose scored highest (0.578, one run). Per-level F1 and panoptic quality are reported in Supplementary Section S4.1.

#### Pair precision

On TissueNet, CytoNucs recovered more reference pairs than InstanSeg at the methods’ original settings, but it also predicted more links, and the two methods had similar pair F1 (0.871 vs 0.875). CytoNucs had the highest mean pair F1 among the trained methods on both HeLaCytoNuc annotations. On BBBC020, fine-tuned Cellpose recovered fewer pairs but achieved higher precision and F1. Removing the centroid fallback improved precision for the affected baselines and changed pair recall by at most 0.001 (Supplementary Section S4.5, Table S8).

### 4.6 3D results

#### HeLa-MRC-5 spheroid

On two held-out blocks of one spheroid, CytoNucs recovered more nucleus-cell pairs than StarDist-3D under both training protocols (Table 3, Figure 4A-B). When trained from scratch for 200 epochs, CytoNucs recovered 67.3% of the 56 annotated pairs on average across three seeds, compared with 36.3% for StarDist-3D. Both nuclear and whole-cell AP were also higher for CytoNucs.

**Table 3.** Nuclear AP, whole-cell AP and linked JTPR on two held-out blocks of the HeLa-MRC-5 spheroid (56 annotated pairs). All predictions were scored at the annotation resolution. Values with SD are means over three training seeds. Other values are single runs.

| **Method** | **AP nuc** | **AP cell** | **Linked JTPR** |
|---|---|---|---|
| CytoNucs, half XY resolution, synthetic pretraining and 30% synthetic crops | 0.311 ± 0.010 | 0.250 ± 0.011 | 0.661 ± 0.031 |
| CytoNucs, half XY resolution, from scratch | 0.299 ± 0.014 | 0.241 ± 0.008 | 0.673 ± 0.055 |
| CytoNucs, full resolution | 0.283 | 0.192 | 0.554 |
| StarDist-3D U-Net, half XY resolution, from scratch | 0.110 ± 0.011 | 0.076 ± 0.006 | 0.363 ± 0.027 |
| StarDist-3D U-Net, CytoNucs budget, from scratch | 0.129 | 0.083 | 0.375 |
| StarDist-3D U-Net, half XY resolution, synthetic pretraining and 30% synthetic crops | 0.159 ± 0.016 | 0.113 ± 0.012 | 0.452 ± 0.045 |
| StarDist-3D U-Net, CytoNucs budget, synthetic pretraining and 30% synthetic crops | 0.229 | 0.115 | 0.482 |
| StarDist-3D U-Net, full resolution | 0.102 | 0.070 | 0.304 |
| StarDist-3D ResNet, full resolution | 0.097 | 0.026 | 0.161 |
| Cellpose 3D, fine-tuned | 0.129 | 0.092 | 0.321 |
| Cellpose-SAM 3D, fine-tuned | 0.125 | 0.071 | 0.179 |

**Figure 4.**
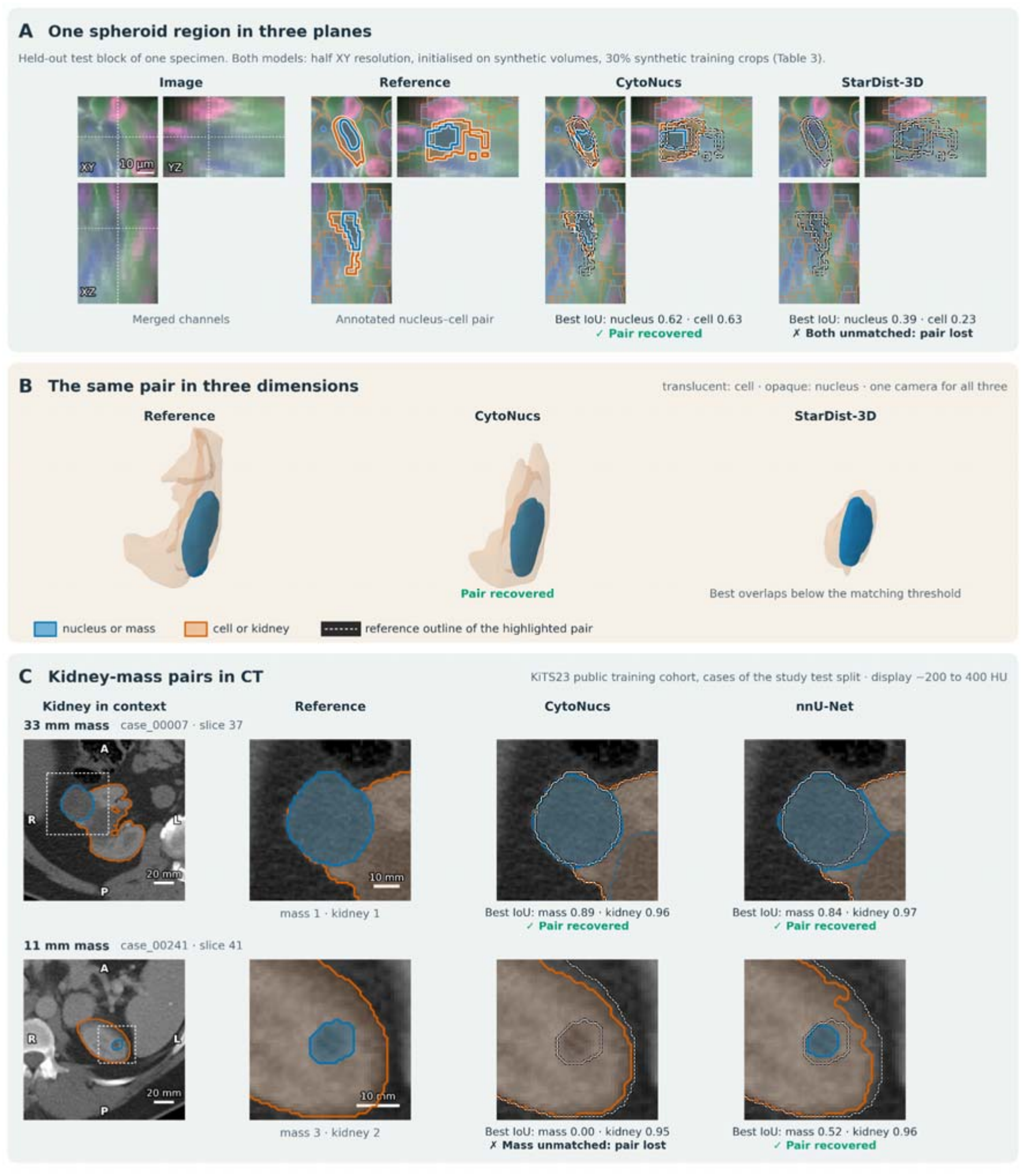
Recovery of nucleus-cell and kidney-mass pairs in 3D. **(A)** Orthogonal sections through the same point in a held-out spheroid block, shown at the physical aspect ratio with reference masks and predictions from CytoNucs and StarDist-3D trained under the same protocol. **(B)** The same reference pair, its CytoNucs prediction and the StarDist-3D objects with the greatest overlap, rendered from a common viewpoint. **(C)** Two held-out KiTS23 cases showing each kidney and a magnified view of the mass with reference and predicted masks. Mass diameters are volume-equivalent sphere diameters. IoUs and pair outcomes were computed on the full 3D blocks or volumes. H2B-mCherry, the red channel of the input volume (Supplementary Section S2.4), is shown in magenta. The CT display window is −200 to 400 HU.

With synthetic pretraining and 30% synthetic crops during 1000 epochs of training, CytoNucs recovered 66.1% of reference pairs on average across three seeds, compared with 45.2% for StarDist-3D. Mean nuclear and whole-cell AP were also higher for CytoNucs (0.311 and 0.250 vs 0.159 and 0.113). The CytoNucs-budget StarDist-3D used 64 base filters at half XY resolution, with 33.7 million parameters across the two networks compared with 34.8 million for CytoNucs. In one run per setting, it recovered 37.5% of pairs from scratch and 48.2% with synthetic pretraining and 30% synthetic crops. Fine-tuned Cellpose 3D and Cellpose-SAM 3D recovered 18 and 10 of the 56 pairs, respectively.

With the same synthetic pretraining and 30% synthetic crops during training, CytoNucs recovered more nucleus-cell pairs than StarDist-3D in each of the four spatial folds of the spheroid (Supplementary Section S4.4, Table S7). Only F0 and F1 excluded their test blocks from the synthetic donor pool; across these two folds, mean linked JTPR was 0.643 for CytoNucs and 0.525 for StarDist-3D (0.679 vs 0.500 and 0.608 vs 0.549). F2 and F3, whose test blocks were donors, are exploratory comparisons, and their pair recall may be optimistic.

#### KiTS23

Applied to abdominal CT with the same architecture and loss formulation, CytoNucs recovered 62.1% of annotated kidney-mass pairs, compared with 73.3% for nnU-Net (Table 4, Figure 4C). The 3D microscopy baselines recovered at most 14.0% of pairs. For CytoNucs and nnU-Net, every missed pair contained an unmatched mass, most often a small one (Supplementary Table S11). Because the kidney label includes its masses, a correctly segmented mass could generally be assigned to its kidney by overlap. Pair recovery on this task therefore depended primarily on mass segmentation.

**Table 4.** KiTS23, test cases of the public training cohort, excluded from model fitting (Section 4.1); 74 volumes, 243 annotated kidney-mass pairs: AP of kidneys and masses and linked JTPR. AP as in Table 2. Both Cellpose models keep only masses with at least 50% of their volume inside a predicted kidney (Section 4.3).

| **Method** | **Kidney AP** | **Mass AP** | **Linked JTPR** |
|---|---|---|---|
| nnU-Net v2, 3d_fullres | 0.919 | 0.247 | 0.733 |
| CytoNucs | 0.838 | 0.166 | 0.621 |
| Cellpose 3D, fine-tuned | 0.151 | 0.033 | 0.140 |
| Cellpose-SAM 3D, fine-tuned | 0.262 | 0.020 | 0.099 |
| StarDist-3D | 0.073 | 0.000 | 0.000 |

### 4.7 Three levels and partial annotation

#### Three levels

On eight synthetic test volumes, a single CytoNucs network recovered complete nucleolus-nucleus-cell chains for 48.8% of annotated nucleoli on average across three training seeds (Table 5, Figure 5C). Three separately trained StarDist-3D models, one per level and linked after segmentation, recovered 30.9% in a single run. Most incomplete chains could be traced to an unmatched nucleolus. Once CytoNucs recovered a nucleolus and linked it to the correct nucleus, 96-97% of these pairs also linked to the correct cell.

**Table 5.** Three-level segmentation on eight synthetic test volumes containing 907 nucleolus-nucleus pairs and 494 nucleus-cell pairs. Whole-chain recall is the fraction of reference nucleoli for which all three objects match at IoU ≥ 0.5 and both links are correct. All 60 training volumes have whole-cell annotations. Columns 2 and 3 specify the available nucleolus and nucleus annotations. CytoNucs results are means ± SD over three seeds at epoch 120; 3 × StarDist-3D is a single run. The two-level model was trained on the same volumes without nucleolus annotations.

| **Method** | **Nucleoli annotated** | **Nuclei annotated** | **AP nucleolus** | **AP nucleus** | **AP cell** | **Linked JTPR nucleolus-nucleus** | **Linked JTPR nucleus-cytoplasm** | **Whole-chain recall nucleolus-nucleus-cytoplasm** |
|---|---|---|---|---|---|---|---|---|
| CytoNucs | all | all | 0.132 ± 0.029 | 0.531 ± 0.014 | 0.574 ± 0.018 | 0.505 ± 0.053 | 0.854 ± 0.008 | 0.488 ± 0.052 |
| CytoNucs | in 30 of 60 volumes | all | 0.077 ± 0.023 | 0.520 ± 0.038 | 0.580 ± 0.013 | 0.396 ± 0.069 | 0.842 ± 0.011 | 0.382 ± 0.063 |
| CytoNucs without nesting losses | in 30 of 60 volumes | all | 0.072 ± 0.033 | 0.521 ± 0.029 | 0.580 ± 0.013 | 0.373 ± 0.072 | 0.843 ± 0.013 | 0.359 ± 0.074 |
| CytoNucs | in 10% of the nuclei | all | 0.056 ± 0.019 | 0.511 ± 0.016 | 0.582 ± 0.001 | 0.359 ± 0.004 | 0.840 ± 0.002 | 0.349 ± 0.003 |
| CytoNucs | all | in 30 of 60 volumes | 0.149 ± 0.011 | 0.482 ± 0.004 | 0.555 ± 0.032 | 0.530 ± 0.011 | 0.832 ± 0.006 | 0.510 ± 0.004 |
| CytoNucs | in 25% of the annotated nuclei | in 25% of the cells | 0.068 ± 0.025 | 0.449 ± 0.014 | 0.545 ± 0.019 | 0.413 ± 0.010 | 0.829 ± 0.003 | 0.397 ± 0.011 |
| 3 × StarDist-3D, linked afterwards | all | all | 0.125 | 0.337 | 0.326 | 0.327 | 0.733 | 0.309 |
| CytoNucs, two levels | none | all | - | 0.588 ± 0.004 | 0.675 ± 0.005 | - | 0.865 ± 0.001 | - |

**Figure 5.**
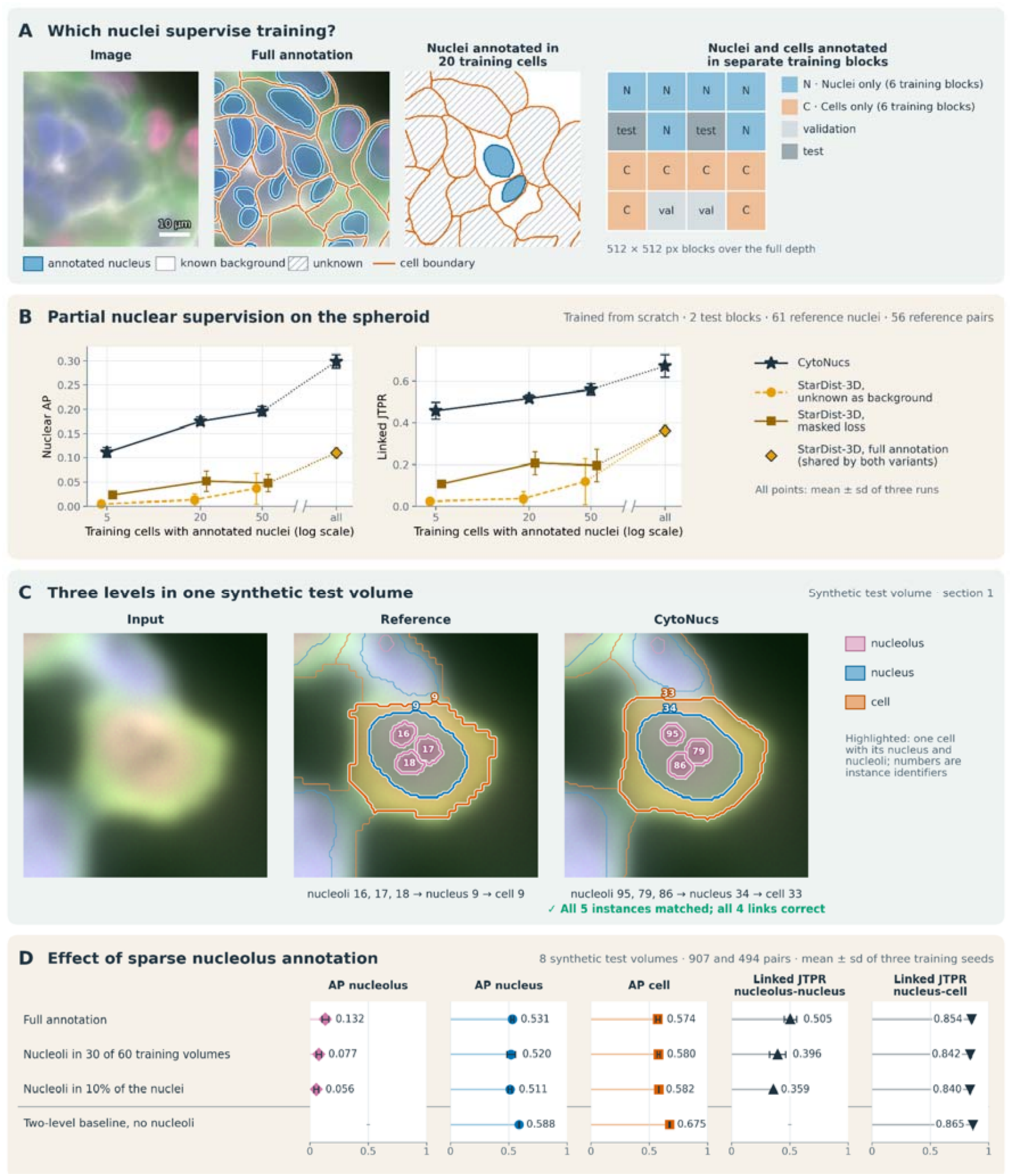
Partial training annotations and three-level segmentation. **(A)** A spheroid section with complete annotations and the training target when nuclei are annotated in 20 cells. The block map shows the separate experiment with nuclear (N) and cell (C) annotations in disjoint training regions. **(B)** Nuclear AP and linked JTPR as a function of the number of training cells with nuclear annotations. Points show means ± SD across three runs. The diamond marks the fully supervised model shared by the two StarDist-3D variants. **(C)** A reference nucleolus-nucleus-cell chain and its prediction from a fully annotated three-level CytoNucs model. Assignments were evaluated on the full volume. **(D)** Per-level AP and adjacent-pair recall under sparse nucleolus annotation, with the two-level model for comparison (mean ± SD across three seeds, Table 5).

Reducing nucleolus annotations mainly affected the innermost level (Figure 5D). Whole-chain recall fell from 48.8% with full annotation to 38.2% and 34.9% under reduced nucleolus annotation. With nuclei annotated in half the training volumes and nucleoli in all volumes, chain recall remained comparable to full annotation (51.0%). When both levels were sparsely annotated, chain recall reached 39.7%. Across all annotation settings, nucleus-cell pair recall remained between 82.9% and 85.4%.

At the same total training budget, the three-level model achieved lower nuclear and whole-cell AP than the two-level model (0.531 vs 0.588 and 0.574 vs 0.675), while nucleus-cell pair recall remained close (85.4% vs 86.5%). The three-level model alternated between adjacent pairs and therefore received about half as many updates on the nucleus-cell task.

For the fully annotated three-level CytoNucs model, 46.6% of all reference chains had an unmatched nucleolus, 2.5% an unmatched nucleus, 1.6% an unmatched cell and 0.5% an incorrect link (means across three seeds).

#### Partial nuclear annotation

On the HeLa-MRC-5 spheroid, we retained all 391 whole-cell masks that reach into the training blocks and kept nuclear annotations in only 50, 20 or 5 cells, drawn at random for each run from the 307 cells that are centred in a training block and contain an annotated nucleus (Table 6, Figure 5A-B). CytoNucs recovered 67.3% of test pairs with full annotation and 56.0%, 51.8% and 45.8% with nuclei annotated in 50, 20 and 5 cells, respectively. With only five annotated cells, its mean pair recall remained above that of StarDist-3D trained with full annotation (45.8% vs 36.3% across three runs). Nuclear segmentation nevertheless deteriorated: nuclear AP fell from 0.299 under full annotation to 0.111 with five annotated cells. Even without nuclear annotations, the cytoplasm-only CytoNucs model achieved a higher whole-cell AP than StarDist-3D (0.247 vs 0.076, Table 6), so the pair-recall comparison with StarDist-3D also reflects a difference in whole-cell segmentation. Paired with this cytoplasm-only model, a nucleus-only network trained on the same nuclei recovered fewer pairs than the joint network in five of six runs and as many in the sixth, with a gap in linked JTPR that grew from 0.065 with 20 annotated cells to 0.143 with 5 (Table 6; Supplementary Section S4.10). Excluding unknown nuclear voxels from the StarDist-3D loss improved its pair recall at every annotation level.

**Table 6.**
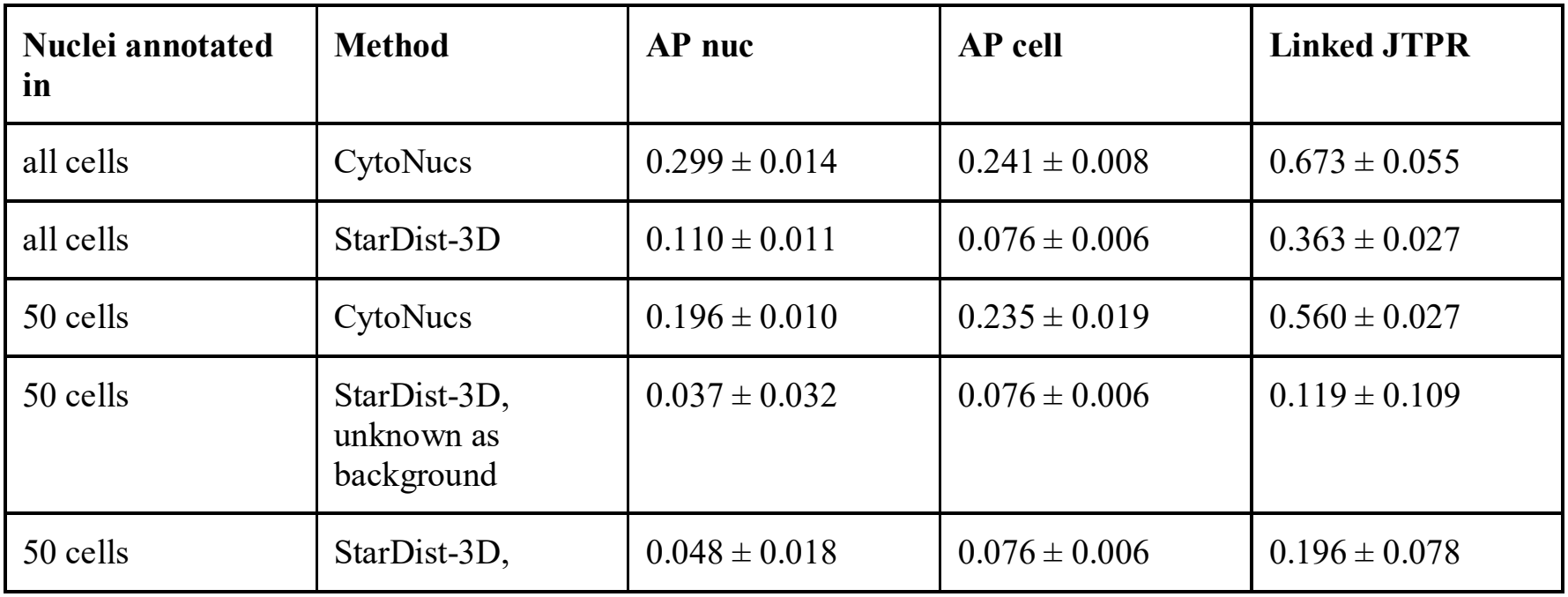
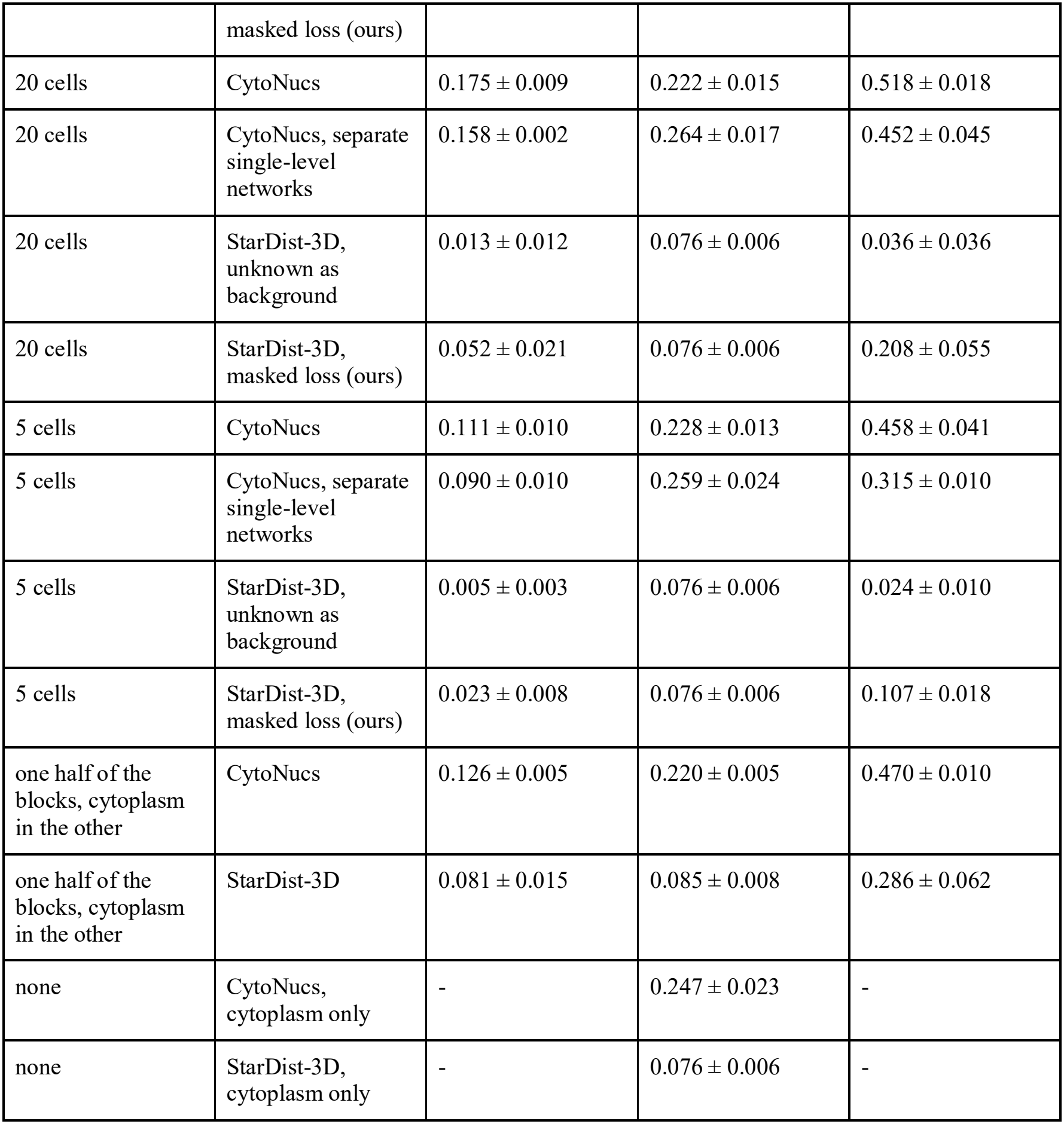
Spheroid segmentation with partial training annotations, evaluated on two held-out blocks containing 61 annotated nuclei and 56 nucleus-cell pairs. In the 50-, 20- and 5-cell settings, each training seed used a different subset of nuclear annotations, shared across methods. All whole-cell masks were retained, and StarDist-3D reused the corresponding fully supervised cell model. In the disjoint setting, nuclei and cells were annotated in separate halves of the training blocks. All CytoNucs models were trained from scratch for 200 epochs. Separate single-level networks: a nucleus-only CytoNucs network trained on the same nuclear annotations, linked to the cytoplasm-only model of the same seed (Section 4.2) and calibrated on the validation blocks. Values are means ± SD over three runs.

We also tested whether the two levels could be learned from different regions of the same specimen. With nuclei annotated in one half of the training blocks and cells in the other, CytoNucs recovered 47.0% of test pairs and StarDist-3D recovered 28.6% (three runs, Welch’s p = 0.03). Both experiments used fully annotated validation blocks for checkpoint selection and calibration.

### 4.8 Ablations

#### Mask refinement

Prompted refinement improved nuclear and whole-cell AP on TissueNet, HeLaCytoNuc and the spheroid (Table 7, Supplementary Table S15). On the manually annotated HeLaCytoNuc test set, it increased nuclear AP by 0.025 and whole-cell AP by 0.032 across three seeds, while linked JTPR remained 0.739. On the CellProfiler annotations, linked JTPR rose from 0.821 to 0.838. Refinement also increased pair recall in the TissueNet and full-resolution spheroid configurations evaluated in Supplementary Table S15.

**Table 7.** Ablations on the cleaned HeLaCytoNuc test split and comparison of joint and separate networks on TissueNet (mean ± SD over three training seeds). F denotes the full CytoNucs model. Without mask refinement: trained without the mask branch; its instances are the polygons of its StarDist heads, with thresholds and nesting filters calibrated on the validation set. Candidate-source restrictions and recalibration reuse the corresponding trained weights; for the candidate-source restrictions, recalibration searches the proposal thresholds and nesting filters again and keeps the quality gates of F. Separate networks predict one level each, and their masks are linked using the rule in Section 4.2. The extended calibration search adds the nuclear mask threshold and two nesting filters to the standard search and is applied to both architectures.

| **Configuration** | **AP nuc** | **AP cell** | **Linked JTPR** |
|---|---|---|---|
| Final recipe (F) | 0.490 ± 0.005 | 0.325 ± 0.002 | 0.739 ± 0.004 |
| F without mask refinement | 0.465 ± 0.011 | 0.293 ± 0.003 | 0.739 ± 0.001 |
| F, parents only from their own proposals, settings of F | 0.490 ± 0.005 | 0.326 ± 0.002 | 0.725 ± 0.006 |
| F, parents only from their own proposals, recalibrated | 0.490 ± 0.005 | 0.324 ± 0.002 | 0.729 ± 0.003 |
| F, parents only from nucleus prompts, settings of F (recalibration keeps them) | 0.490 ± 0.005 | 0.324 ± 0.002 | 0.737 ± 0.004 |
| F without nesting losses | 0.491 ± 0.001 | 0.326 ± 0.001 | 0.740 ± 0.001 |
| F, one prompt per crop (K = 1) | 0.493 ± 0.002 | 0.325 ± 0.001 | 0.737 ± 0.002 |
| Separate single-level networks with recipe F, paired by overlap, own settings | 0.497 ± 0.002 | 0.322 ± 0.001 | 0.640 ± 0.004 |
| Separate single-level networks, paired by overlap, calibrated for the objective of F without the nesting filters | 0.495 ± 0.002 | 0.308 ± 0.002 | 0.736 ± 0.001 |
| Separate single-level networks, calibrated for the objective of F with the nesting filters | 0.497 ± 0.002 | 0.322 ± 0.002 | 0.737 ± 0.002 |
| F, recalibrated in the same way | 0.493 ± 0.002 | 0.323 ± 0.001 | 0.740 ± 0.004 |
| TissueNet test: final recipe (F), paired by overlap | 0.648 ± 0.004 | 0.529 ± 0.007 | 0.887 ± 0.002 |
| TissueNet test: separate single-level networks, own settings | 0.667 ± 0.001 | 0.537 ± 0.002 | 0.856 ± 0.001 |
| TissueNet test: separate single-level networks, calibrated for the objective of F without the nesting filters | 0.652 ± 0.003 | 0.531 ± 0.001 | 0.884 ± 0.001 |
| TissueNet test: separate single-level networks, calibrated with the nesting filters | 0.653 ± 0.001 | 0.529 ± 0.005 | 0.885 ± 0.001 |
| TissueNet test: F, recalibrated in the same way | 0.652 ± 0.003 | 0.530 ± 0.005 | 0.887 ± 0.002 |

#### Parent candidates from child prompts

On HeLaCytoNuc, we disabled nucleus-derived cell candidates while allowing the same predicted masks to continue supporting link assignment. Linked JTPR fell from 0.739 to 0.725 and reached 0.729 after recalibration (Table 7, Figure 6B). Across three seeds, disabling these candidates lost 379 ± 83 previously matched cells and gained 50 ± 5. For 74% of the lost matches (69-82% across seeds), the nucleus prompt had recovered a cell for which the cell detector produced no nearby candidate (Figure 6D).

**Figure 6.**
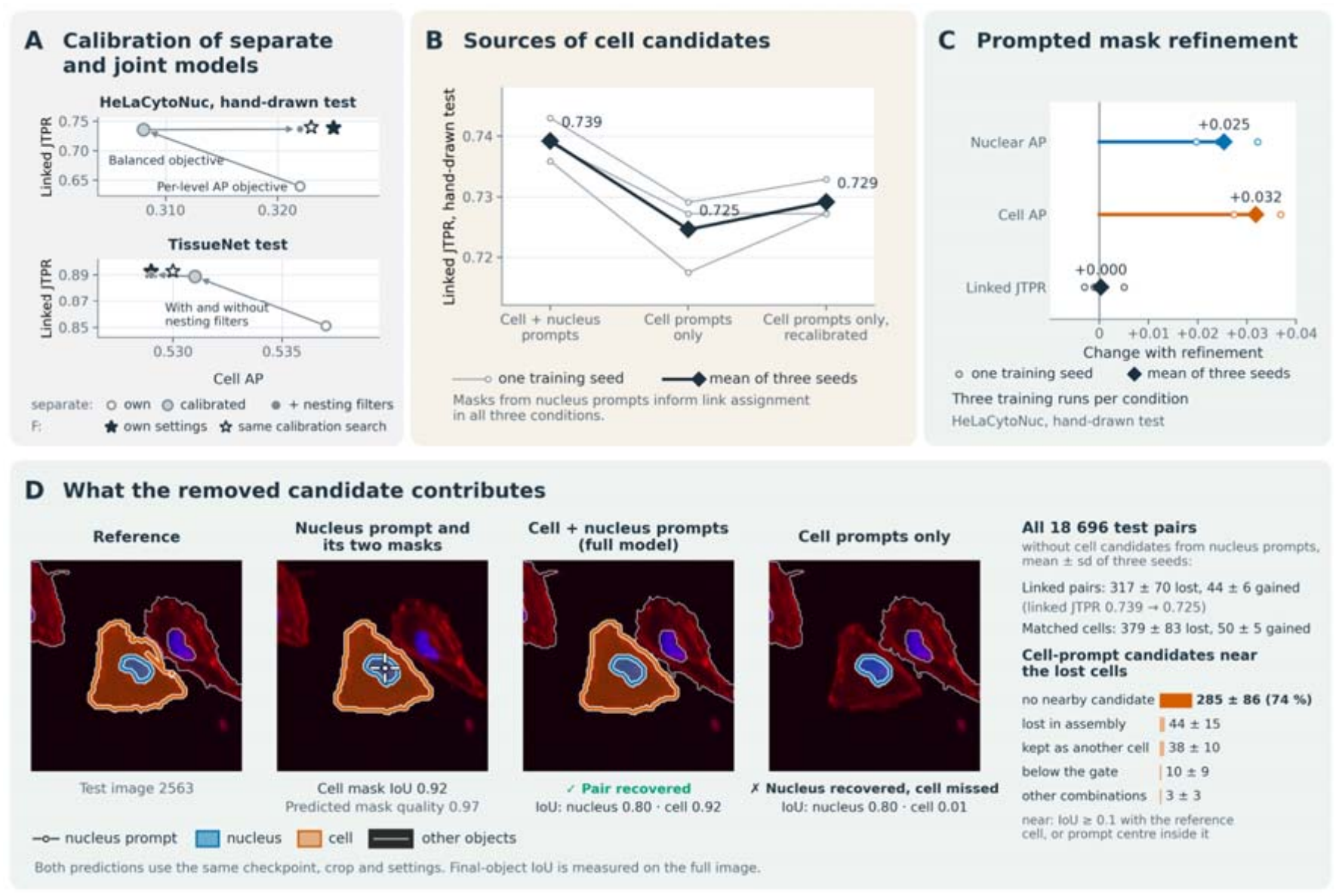
Effects of calibration, candidate source and mask refinement. **(A)** Whole-cell AP and linked JTPR for separate networks (circles) and full CytoNucs (F, stars), averaged across three seeds. Open, grey and filled circles show the separate networks at their own settings, after balanced calibration and after the extended search, which adds the nesting filters (Table 7), respectively. Filled and open stars show F at its own settings and after the same extended search. **(B)** Pair recall with both candidate sources and with cell-prompt candidates alone, before and after recalibration. Lines connect results from the same seed, and diamonds mark means. **(C)** Paired differences between F and models trained without refinement. Positive values favour F. **(D)** A nucleus prompt recovers a cell missed by cell-prompt candidates at the same checkpoint and settings. The bars group lost cell matches by the fate of nearby cell-prompt candidates. A candidate is nearby if its prompt centre lies inside the reference cell or its mask overlaps that cell at IoU ≥ 0.1.

The contribution of each candidate source varied with the image and cell type. On the spheroid, for the checkpoint used in this ablation, disabling nucleus-derived cell candidates left the same 38 test pairs correctly linked. On TissueNet, after the extended calibration search, linked JTPR was 0.886 without these candidates and 0.887 with them (three seeds; Supplementary Section S4.10). On HeLaCytoNuc, using nucleus-derived candidates alone yielded a linked JTPR of 0.737, close to 0.739 with both sources. Adding the cell detector’s own proposals improved cell recall more for multinucleated cells (0.374 to 0.387) than for mononucleated cells (0.832 to 0.834).

#### Joint and separate networks

On manually annotated HeLaCytoNuc, separate nucleus and cell networks recovered 0.640 of reference pairs when their inference settings were selected for per-level AP. Recalibrating the same weights for the balanced objective raised pair recall to 0.736, close to 0.739 for the joint model (Figure 6A). When both architectures underwent the same extended calibration search, separate and joint networks reached 0.737 and 0.740 on HeLaCytoNuc and 0.885 and 0.887 on TissueNet. On the spheroid, they recovered 37 and 38 of 56 test pairs, respectively, in one run per configuration. Calibration thus accounted for most of the initial gap in pair recall on HeLaCytoNuc. On HeLaCytoNuc, at the same extended calibration, a matched nucleus lacked a matched cell in 14.9% of pairs for the joint model and 15.2% for the separate networks, and in 16.0% for the joint model without nucleus-derived candidates (means over three seeds). With both candidate sources, the joint model achieved pair recall comparable to that of the two separate networks with a single encoder and checkpoint and 30% fewer parameters (44.9 million vs 63.8 million; Table 7, Supplementary Section S4.10).

#### Nesting losses

With complete annotations, removing the nesting losses had little effect on per-level AP or pair recall on HeLaCytoNuc and TissueNet. When nucleoli were annotated in only half of the synthetic training volumes, the losses increased nucleolus-nucleus pair recall in all three seeds, from 0.373 to 0.396 on average, and whole-chain recall from 0.359 to 0.382 (Table 5). The pair-recall gain was small relative to variation across seeds (paired p = 0.18), and nucleolus AP showed no consistent change.

#### Training recipe

We used one training recipe across the 2D datasets, with checkpoints and inference settings selected on validation data. The largest gains on TissueNet were observed with a wider network and a larger training budget. Changes to prompt placement, radial overlap and the IoU-aware target each shifted AP and linked JTPR by less than 0.01 (Supplementary Table S14).

### 4.9 Runtime and resources

On one RTX A5000, CytoNucs processed a TissueNet tile in 0.80 s, a HeLaCytoNuc image in 1.00 s and a spheroid block in 84 s (Table 8). Prompted mask refinement accounted for 91%, 76% and 96% of inference time, respectively. Instance assembly and linking took less than one second per input on all three datasets. Peak device memory reached 16.2 GB on the spheroid. CytoNucs was the slowest method in 2D; on the spheroid it was slower than StarDist-3D and Cellpose-SAM but faster than Cellpose 3D. Training times are reported in Supplementary Section S5.3.

**Table 8.** Model size, inference time and peak GPU memory on one RTX A5000. Time is the median of three passes after two warm-up inputs, averaged within each pass over 300 TissueNet tiles, 268 HeLaCytoNuc images or two spheroid blocks. CytoNucs timing includes link assignment. Brackets give separately measured linking time where available. Memory values report peak framework allocation and observed device usage. Each method used its accuracy-evaluation configuration. On the spheroid, CytoNucs and StarDist-3D used half lateral resolution, whereas Cellpose 3D and Cellpose-SAM used native resolution. Parameter counts sum both networks for methods trained separately per level.

| **Method** | **Parameters (M)** | **TissueNet tile (s)** | **HeLaCytoNuc image (s)** | **Spheroid test block (s)** | **Peak GPU memory, framework / device (GB)** |
|---|---|---|---|---|---|
| CytoNucs | 44.9 (2D), 34.8 (3D) | 0.801 | 0.996 | 84.3 | 4.1 / 8.25 (2D), 3.52 / 16.22 (3D) |
| StarDist, CytoNucs budget (2D) / StarDist-3D U-Net (3D) | 44.3 (2D), 8.5 (3D) | 0.145 (+0.042) | 0.474 (+0.021) | 64.1 (+0.12) | 0.25-0.29 / 2.25 (2D), 1.03 / 4.25 (3D) |
| StarDist-3D U-Net, CytoNucs budget | 33.7 (3D) | - | - | 41.7 (+0.13) | 3.09 / 16.50 (3D) |
| InstanSeg | 3.8 | 0.023 | 0.037 | - | 0.11-0.18 / 0.57-0.63 (2D) |
| HydraStarDist | 30.2 | 0.101 (+0.041) | 0.332 (+0.021) | - | 0.25-0.41 / 1.75 |
| Cellpose 3 / Cellpose 3D | 13.2 | 0.148 | 0.438 | 91.7 | 0.54 / 0.95 (2D), 1.96 / 2.65 (3D) |
| Cellpose-SAM | 609.3 | 0.297 | 0.795 | 74.1 | 1.59-2.04 / 3.14-3.56 (2D), 2.04 / 3.54 (3D) |

### 4.10 Failure modes and cell-level measurements

#### Where pairs are lost

On TissueNet, the main difference was nuclear recovery: 5.8% of reference pairs had an unmatched nucleus with CytoNucs, compared with 8.7% for InstanSeg, 9.5% for Cellpose-SAM and 11.1-11.5% for StarDist, HydraStarDist and fine-tuned Cellpose (Table 9). On manually annotated HeLaCytoNuc, the difference arose mainly at the cell level. A matched nucleus lacked a matched cell in 15.2% of pairs for CytoNucs and 17.6% for InstanSeg. Once both objects were matched, every method in Supplementary Table S6 assigned at least 98% of pairs correctly on these two datasets.

**Table 9.** Outcomes for reference pairs at IoU ≥ 0.5. Each pair belongs to one of four categories: recovered, unmatched child, matched child with an unmatched parent, or two matched objects with an incorrect or missing link. The 2D comparisons use each method’s original settings (Supplementary Table S13). HeLaCytoNuc uses the corrected manual annotations. Values are means over three seeds for the 2D datasets, for CytoNucs and both default StarDist-3D U-Nets on the spheroid, and for fully annotated three-level CytoNucs. The remaining 3D results are single runs. The additional TissueNet tiles are the 2862 validation tiles described in Section 4.1.

| **Dataset** | **Method** | **Linked JTPR** | **Child unmatched** | **Parent unmatched, child matched** | **Wrong or missing link** |
|---|---|---|---|---|---|
| TissueNet | CytoNucs | 0.887 | 0.058 | 0.038 | 0.017 |
| TissueNet | StarDist, CytoNucs budget | 0.836 | 0.115 | 0.036 | 0.012 |
| TissueNet | HydraStarDist | 0.840 | 0.113 | 0.034 | 0.013 |
| TissueNet | Cellpose 3, fine-tuned | 0.836 | 0.111 | 0.046 | 0.007 |
| TissueNet | InstanSeg | 0.863 | 0.087 | 0.037 | 0.014 |
| TissueNet | Cellpose-SAM, fine-tuned | 0.853 | 0.095 | 0.042 | 0.010 |
| TissueNet, additional evaluation tiles | CytoNucs | 0.855 | 0.083 | 0.047 | 0.015 |
| TissueNet, additional evaluation tiles | StarDist, CytoNucs budget | 0.804 | 0.141 | 0.046 | 0.009 |
| TissueNet, additional evaluation tiles | HydraStarDist | 0.805 | 0.144 | 0.041 | 0.010 |
| TissueNet, additional evaluation tiles | Cellpose 3, fine-tuned | 0.799 | 0.141 | 0.054 | 0.006 |
| TissueNet, additional evaluation tiles | InstanSeg | 0.811 | 0.138 | 0.041 | 0.010 |
| TissueNet, additional evaluation tiles | Cellpose-SAM, fine-tuned | 0.833 | 0.113 | 0.045 | 0.009 |
| HeLaCytoNuc | CytoNucs | 0.739 | 0.099 | 0.152 | 0.009 |
| HeLaCytoNuc | StarDist, CytoNucs budget | 0.696 | 0.115 | 0.182 | 0.006 |
| HeLaCytoNuc | HydraStarDist | 0.702 | 0.106 | 0.185 | 0.006 |
| HeLaCytoNuc | HydraStarDist+WBR | 0.716 | 0.109 | 0.169 | 0.006 |
| HeLaCytoNuc | Cellpose 3, fine-tuned | 0.677 | 0.128 | 0.187 | 0.008 |
| HeLaCytoNuc | InstanSeg | 0.716 | 0.098 | 0.176 | 0.010 |
| HeLaCytoNuc | Cellpose-SAM, fine-tuned | 0.693 | 0.124 | 0.175 | 0.008 |
| BBBC020 | CytoNucs | 0.923 | 0.000 | 0.038 | 0.038 |
| BBBC020 | StarDist, CytoNucs budget | 0.667 | 0.006 | 0.321 | 0.006 |
| BBBC020 | HydraStarDist | 0.747 | 0.019 | 0.234 | 0.000 |
| BBBC020 | Cellpose 3, fine-tuned | 0.891 | 0.000 | 0.090 | 0.019 |
| BBBC020 | InstanSeg | 0.881 | 0.003 | 0.093 | 0.022 |
| BBBC020 | Cellpose-SAM, fine-tuned | 0.821 | 0.022 | 0.144 | 0.013 |
| HeLa-MRC-5 spheroid | CytoNucs, from scratch | 0.673 | 0.167 | 0.143 | 0.018 |
| HeLa-MRC-5 spheroid | CytoNucs, synthetic pretraining | 0.661 | 0.161 | 0.143 | 0.036 |
| HeLa-MRC-5 spheroid | StarDist-3D U-Net, from scratch | 0.363 | 0.387 | 0.250 | 0.000 |
| HeLa-MRC-5 spheroid | StarDist-3D U-Net, synthetic pretraining | 0.452 | 0.321 | 0.208 | 0.018 |
| HeLa-MRC-5 spheroid | StarDist-3D U-Net, CytoNucs budget, from scratch | 0.375 | 0.339 | 0.286 | 0.000 |
| HeLa-MRC-5 spheroid | StarDist-3D U-Net, CytoNucs budget, synthetic pretraining | 0.482 | 0.268 | 0.232 | 0.018 |
| HeLa-MRC-5 spheroid | Cellpose 3D, fine-tuned | 0.321 | 0.554 | 0.125 | 0.000 |
| HeLa-MRC-5 spheroid | Cellpose-SAM 3D, fine-tuned | 0.179 | 0.554 | 0.268 | 0.000 |
| Synthetic, nucleolus-nucleus | CytoNucs | 0.505 | 0.466 | 0.025 | 0.005 |
| Synthetic, nucleolus-nucleus | StarDist-3D | 0.327 | 0.655 | 0.017 | 0.001 |
| Synthetic, nucleus-cytoplasm | CytoNucs | 0.854 | 0.114 | 0.028 | 0.004 |
| Synthetic, nucleus-cytoplasm | StarDist-3D | 0.733 | 0.227 | 0.038 | 0.002 |
| KiTS23 | CytoNucs | 0.621 | 0.379 | 0.000 | 0.000 |
| KiTS23 | nnU-Net | 0.733 | 0.267 | 0.000 | 0.000 |
| KiTS23 | Cellpose 3D, fine-tuned | 0.140 | 0.856 | 0.004 | 0.000 |
| KiTS23 | StarDist-3D | 0.000 | 0.996 | 0.004 | 0.000 |
| KiTS23 | Cellpose-SAM 3D, fine-tuned | 0.099 | 0.897 | 0.004 | 0.000 |

On the spheroid, CytoNucs trained from scratch lost fewer pairs than StarDist-3D through both unmatched nuclei and unmatched cells. On the synthetic volumes, unmatched nucleoli accounted for most lost nucleolus-nucleus pairs, while incorrect or missing links accounted for at most 0.5% of reference pairs at either level. On BBBC020, CytoNucs lost four of 104 pairs through unmatched cells and four through incorrect or missing links. Stratifying cells by solidity showed that CytoNucs retained the highest or joint-highest pair recall in the least convex third on both HeLaCytoNuc and BBBC020, compared with fine-tuned Cellpose and InstanSeg at their original settings (Supplementary Section S4.11).

#### Cell-level measurements

On the manually annotated HeLaCytoNuc test set, CytoNucs provided nuclear counts and nuclear-to-whole-cell area ratios for 81.6% of the 17 674 cells with at least one annotated nucleus (Supplementary Table S10). A cell has a readout when it is matched at IoU 0.5 and at least one predicted nucleus is linked to it. The area ratio was calculated by dividing the summed area of all nuclei assigned to a cell by its whole-cell area. CytoNucs had a mean absolute error of 0.035 in this ratio. At the common calibration objective, InstanSeg achieved similar coverage (81.5%). Among cells measured by both methods at these operating points, the area-ratio errors were practically equal (lower for CytoNucs by 0.0009, 95% interval 0.0005 to 0.0013; Supplementary Section S4.6).

Nuclear counts were most reliable for mononucleated cells. At the original settings, InstanSeg, which assigns one nucleus to each cell, had a lower overall count error than CytoNucs on cells measured by both methods (0.016 vs 0.022 nuclei per cell). On their shared multinucleated cells, the errors rose to 1.09 and 1.02 nuclei per cell, respectively.

CytoNucs matched 83.4% of mononucleated cells and 38.7% of multinucleated cells. Measurements restricted to recovered cells therefore underrepresent the multinucleated population. The CellProfiler training masks assign exactly one nucleus to each of their 106 174 cells, so multinucleated cells were absent from training.

Cells without an annotated nucleus were seldom recovered by any method. CytoNucs matched 1.7% of these cells at its selected operating point, which retains a cell only when it contains a predicted nucleus. About three quarters of these cells (2024 of 2665) are objects smaller than 10 pixels in the hand-drawn masks (Supplementary Section S4.11); for the others, the annotations do not establish whether a nucleus was present.

## 5. Discussion

Across TissueNet and HeLaCytoNuc, at least 98% of the reference pairs whose two objects were matched were also linked correctly by every method in Supplementary Table S6. Pairs were lost mainly because the nucleus or the cell was missed or segmented too inaccurately (Table 9), and the advantage of CytoNucs lies mainly in reducing these losses. On HeLaCytoNuc, nucleus-derived cell masks contributed directly: of the cells that lost their match when these masks were disabled, 74% had no nearby candidate from the cell detector (Figure 6D). Incomplete recovery can exclude cells from compartment-based measurements or underestimate the number of structures assigned to each parent. On the hand-drawn HeLaCytoNuc annotations, CytoNucs provides a readout for 81.6% of the cells with at least one annotated nucleus, but coverage varies with the number of nuclei: 83.4% of the cells with one nucleus and 38.7% of those with several are matched, and 1.7% of the cells without an annotated nucleus, three quarters of which are fragments smaller than 10 pixels (Section 4.10). Quantifying nuclear multiplicity from the recovered cells alone may therefore underestimate the prevalence of multinucleated cells, which were absent from the CellProfiler training masks. Such linked measurements underlie, for example, single-cell YAP1 nuclear-to-cytoplasmic ratios in three-dimensional spheroids (Vitacolonna et al., 2024) and nucleolar counts per nucleus used to identify regulators of ribosome biogenesis (Bryant et al., 2024), the two hierarchies studied here.

Nucleus prompts provided a second opportunity to recover a cell when the cell detector missed it. Cyto R-CNN derives each cell from a nuclear proposal (Raufeisen et al., 2024). CytoNucs also generates independent cell proposals, allowing the contribution of each source to be tested at fixed model weights. In contrast to HeLaCytoNuc, cell proposals alone recovered all 38 pairs found by the full model on the two spheroid test blocks, for the checkpoint used in this ablation, and almost the same share of pairs on TissueNet (0.886 vs 0.887). The value of the second candidate source thus varied across datasets.

Calibration also affected how much of an apparent gain could be attributed to joint training. On HeLaCytoNuc, changing the validation objective raised linked JTPR from 0.640 to 0.736 for the same separate networks. After the same extended calibration search, joint and separate networks achieved similar pair recall on HeLaCytoNuc and TissueNet (Table 7). The joint model provides both levels through one encoder, one checkpoint and 30% fewer parameters than two separate networks, and its nucleus prompts give cells missed by its own cell proposals a second route to detection (Section 4.8). The benefit of joint training thus depends on the annotation: with complete annotation it reached the pair recall of separate networks with one network instead of two, and with sparse nuclear annotation it recovered more pairs in five of six runs (Section 4.7). Removing prompted refinement lowered nuclear and whole-cell AP on TissueNet, HeLaCytoNuc and the spheroid. On the hand-drawn HeLaCytoNuc test set, pair recall remained unchanged (Table 7 and Supplementary Table S15).

Learning from incomplete annotation is particularly relevant when supervision must cover several related object types. Sparse volumetric annotation has long motivated losses that exclude unlabelled regions (Çiçek et al., 2016), and methods such as DoDNet address the complementary problem of combining datasets annotated for different organs or tumours (J. Zhang et al., 2021). Hierarchical instance segmentation adds a further requirement: selected objects must be delineated and their relationships identified, even when the surrounding image is not exhaustively annotated. With nuclei annotated in 5, 20 or 50 training cells, CytoNucs recovered more pairs than StarDist-3D even when the StarDist-3D loss excluded unknown voxels (Table 6); this comparison also reflects the whole-cell segmentation advantage observed without nuclear annotations (Section 4.7). Paired with the cytoplasm-only CytoNucs model, a separately trained nucleus network recovered fewer pairs than the joint network, most clearly with five annotated cells (linked JTPR 0.315 vs 0.458, Table 6). A practical workflow would annotate all nuclei within selected, already delineated cells and mark the remaining nuclear regions as unknown, so that the unit of annotation is one selected cell with all its nuclei (Section 3.6; Supplementary Section S1.4). On the spheroid, with nuclei annotated in 50 training cells, linked JTPR was 0.560 ± 0.027 over three runs, vs 0.673 ± 0.055 with complete annotation (Table 6). These experiments reduce only the nuclear annotation of the training blocks: every training cell keeps its whole-cell mask, and the validation blocks remain fully annotated. The disjoint-annotation and synthetic experiments further show that hierarchical recovery remains possible when annotations are distributed unevenly across two or three levels (Tables 5-6). The present formulation requires complete masks for supervised instances and explicit exclusion of unknown regions; extending it to point or scribble annotations would require different training objectives. Its practical effectiveness will also depend on representative object selection and the availability of sufficiently complete validation annotations.

Several aspects of the current approach leave room for improvement. Refinement cannot reconstruct a child instance for which no prompt is generated, and inaccurate proposal extents can restrict the region available for mask prediction (Sections 3.3 and 3.5). Very large objects can reach the size limit of this region. On KiTS23, the region is enlarged for 13.4% of the kidney prompts, and the same share reaches the limit; for cell prompts, it is enlarged for none on TissueNet, 0.3% on HeLaCytoNuc and 31% on BBBC020, whose cells are large. Per-prompt processing adds computational cost, with refinement dominating the measured runtime in 2D and 3D (Section 4.9; Table 8).

On TissueNet, CytoNucs recovered more pairs than InstanSeg at matched calibration, with lower pair precision and the same pair F1. On BBBC020, fine-tuned Cellpose achieved higher pair precision and F1 (Table 2). Across methods, most multinucleated HeLaCytoNuc cells were split or missed (Supplementary Table S10). On hand-drawn HeLaCytoNuc, CytoNucs and InstanSeg achieved similar pair recall, with higher whole-cell AP for CytoNucs. On ten external HeLa Kyoto images, the frozen CytoNucs model achieved the highest mean whole-cell AP (0.469 vs 0.440 for HydraStarDist) and similar mean pair recall (0.846 vs 0.843), averaged over three experts’ annotations (Table 2). On KiTS23, both CytoNucs and nnU-Net correctly linked every matched renal mass to its kidney. The difference in pair recall therefore arose from mass segmentation, with small masses accounting for most missed pairs (Tables 4 and 9 and Supplementary Table S11). Separate 3D networks with the same refinement and calibration link about as many test pairs as the joint model (37 and 38 of 56 after the same calibration search, one training run each; Section 4.8). At the same training budget, the three-level model, which shares its updates between two pairs of levels, reached a lower nuclear and whole-cell AP than the two-level one (by 0.057 and 0.101 over three seeds each) and linked slightly fewer nucleus-cytoplasm pairs (0.854 vs 0.865), and the nucleoli reached an AP of only 0.132 ± 0.029 with full annotation (Table 5). Finally, more than two levels were evaluated on synthetic volumes, and 3D microscopy on held-out regions of one annotated spheroid; further annotated data will be needed to confirm these results across specimens and for real three-level hierarchies.

A broader implication is that an object-conditioned segmentation model can be trained to predict a local hierarchy rather than a single isolated mask. Region-based mask prediction in Mask R-CNN (He et al., 2020) and prompt-conditioned segmentation in SAM (Kirillov et al., 2023) provide potential architectural foundations for investigating this principle beyond StarDist. Related work in natural images also offers a direct conceptual connection: part-aware panoptic segmentation evaluates objects together with their constituent parts (de Geus et al., 2021), and TAPPS uses shared queries to predict object masks and their associated part masks jointly (de Geus and Dubbelman, 2024). Semantic parts and separately identifiable nested instances, however, require different outputs. In CytoNucs, the adjacent-pair formulation provides an initial mechanism for reusing one network across hierarchical roles, and the synthetic experiment demonstrates its operation beyond two levels (Section 3.6; Table 5). Further development could introduce explicit consistency between the predictions of intermediate levels and explore learned aggregation of parent candidates generated by multiple children, complementing the current assembly procedure. Branching hierarchies would additionally require relation-specific outputs and suitable assignment rules. Faster processing of many prompts and quality estimates computed on the refined masks are further directions (Sections 3.3 and 4.9; Table 8). Such extensions could support the analysis of organelles within cells or lesions within anatomical structures, but should be assessed through complete hierarchical recovery and downstream measurements as well as segmentation accuracy at individual levels.

## 6. Conclusion

CytoNucs uses parent-child relationships to guide instance segmentation in 2D and 3D. A shared encoder generates features for StarDist proposals and prompted mask refinement. Each child prompt predicts masks for both the child and its parent, while independent parent proposals allow a parent mask to be proposed even when no child is detected. In microscopy, this design allowed a detected nucleus to guide the recovery of a cell missed by the cell detector. Prompted refinement improved nuclear and whole-cell segmentation accuracy.

CytoNucs achieved the highest mean pair recall on TissueNet and recovered more pairs than StarDist-3D on held-out blocks of the spheroid. On external HeLa Kyoto images, it achieved the highest mean whole-cell AP, with pair recall similar to the strongest calibrated baselines.

The resulting masks and links support measurements that depend on knowing which objects belong together, including the number of nuclei per cell and the ratio of total nuclear area to whole-cell area. In a 3D spheroid, CytoNucs retained 83% of its full-supervision pair recall with nuclei annotated in 50 training cells and 68% with nuclei annotated in five. The same framework recovered complete nucleolus-nucleus-cell chains in synthetic volumes and linked renal masses to their kidneys in abdominal CT, where nnU-Net achieved higher accuracy.

## Declaration of generative AI and AI-assisted technologies in the manuscript preparation process

During the preparation of this work the authors used ChatGPT Astra 6.2 (OpenAI) and Claude Opus 5.5 (Anthropic) to improve readability and check grammar. The use of Claude for software development is described in Section 4.4. After using these tool services, the authors reviewed and edited the content as needed and took full responsibility for the content of the published article.

## Code availability

The code of CytoNucs, including training, inference and the scoring of AP and linked JTPR, and the configurations of the reported models are available at https://github.com/podtyazhki1337/Cyto-Nucs-Stardist-2D-3D and archived at Zenodo (Maiurov and Horváth, 2026; https://doi.org/10.5281/zenodo.24581960). The trained weights of CytoNucs are available at https://huggingface.co/Podtyazhki1337/cytonucs and can be loaded directly by the inference code, the weights of the trained baselines at https://huggingface.co/Podtyazhki1337/cytonucs-baselines, and a Docker image with the code and its environment is available at https://hub.docker.com/r/podtyazhki1337/cytonucs.

## Data availability

The external HeLa Kyoto test images and their annotations by three experts are available at https://doi.org/10.6084/m9.figshare.24982062 (Piccinini and Diosdi, 2024a). The source images and instance annotations for the HeLa-MRC-5 spheroid are available at https://doi.org/10.6084/m9.figshare.24982227 (Piccinini and Diosdi, 2024b). For acquisition 012, *channels.zip* contains the four source RGB stacks, and *masks2.zip* contains the nuclear and whole-cell instance labels in the files ending in *ch00_mask.tif* and *ch03_mask.tif*, respectively. The script *dataset_prep/hela_spheroid_from_figshare.py* in the code repository downloads this record and rebuilds the merged volume used here, and *dataset_prep/hela_spheroid_blocks.json* gives its division into training, validation and test blocks. The synthetic three-level volumes are available at https://huggingface.co/datasets/Podtyazhki1337/cytonucs-synthetic. The split, selection and exclusion lists of all datasets are in dataset_prep/splits of the code repository. TissueNet v1.1 (Greenwald et al., 2022), HeLaCytoNuc (De et al., 2024), BBBC020 (Ljosa et al., 2012) and KiTS23 (KiTS23, 2023) are publicly available from their original sources.

## Author contributions

**Miroslav Maiurov:** Conceptualization, Methodology, Software, Formal analysis, Investigation, Validation, Data curation, Writing - original draft, Visualization, Writing - review & editing. **Peter Horvath:** Conceptualization, Supervision, Project administration, Funding acquisition, Resources, Writing - review & editing.

## Acknowledgements

We thank Akos Diosdi for providing the HeLa-MRC-5 spheroid imaging dataset and helping to make it publicly available (Piccinini and Diosdi, 2024b). We also thank Emese Recsanyi for annotating the spheroid volume and Nora Hapek for the 2D annotations used in the early development of the method. The authors acknowledge support from the TKP2021-EGA09 (TKP-31-8/PALY-2021), TKCS-2024/73, Horizon-BIALYMPH (2023-1.2.1-ERA_NET-2023-00002), Horizon - SYMMETRY (2019-2.1.7-ERA-NET-2022-00044), Horizon-RIA - SWEEPICS (101135053), Horizon 2020 - FAIR CHARM (101016457), HAS-NAP3 (NAP2022-I-6/2022), PerMel-AI (EPPERMED2024-590), OTKA-SNN_21 (139455/ARRS), NKKP (ADVANCED_24_151202) and 2026-4.1.1-MISSZIÓK-2026-00025. The funders had no role in the study design, data collection, analysis or interpretation, writing of the manuscript, or decision to submit it for publication.

