## Supplementary material for "CytoNucs: Hierarchical Instance Segmentation in 2D and 3D with StarDist-Guided Mask Refinement"

Tables and equations numbered S1, S2, ... belong to this supplement; all other numbers refer to the main text.

### **S1 Methods**

#### **S1.1 IoU-aware probability target and radial overlap**

The IoU-aware target of Section 3.2 is computed as follows. At each object voxel v we compute the radial overlap of the true and the predicted rays,

*Q*(*v*) = (Σ*_k_* min(*d_k_*, *d̂_k_*) + 1) / (Σ*_k_* max(*d_k_*, *d̂_k_*) + 1), (S1)

where *d_k_* and *d̂_k_* are the true and predicted distances along ray *k*, and replace the normalised distance-transform target *y*(*v*) of StarDist by

*t*(*v*) = *y*(*v*) (1 − *α* + *α Q*(*v*)^γ^), (S2)

where α is zero until epoch 30, while the rays are still poor, and then rises linearly to 1 at epoch 60, and Q is treated as a constant in this target; the rays receive its gradient through the radial overlap loss (Section 3.4). The exponent γ is 1 for the 2D and KiTS23 models; for the spheroid and synthetic models γ = 0, so their probability heads are trained on the target of StarDist (Table S2). Probability peaks then form at voxels whose rays fit the object. Since the ray head has a linear output, negative predicted distances are set to zero in the radial overlap, which keeps it in (0, 1]. In the recipe ablation of Table S14, the IoU-aware target and the radial overlap term each change AP and JTPR by less than 0.01; they are kept as part of the final recipe.

#### **S1.2 Nesting losses**

All quantities in Equations (3) and (4) of the main text, including the outside region and the child centres, are evaluated on the output grid of the parent level, to which the child probability is resampled. The hinge vanishes wherever the child or the parent is not annotated, since its child mask or its target is zero there. It uses the distance-transform target of the parent, not the IoU-aware target of the parent detection loss; being one-sided, it only raises a parent probability that falls below that target at the centres of annotated children.

With full annotation the two terms largely overlap with the detection losses: the outside region of Equation (3) is background, where the binary cross-entropy of the child already has target zero, and the hinge acts at the centres of annotated children, where the detection loss of the parent already raises its probability. They add a separate signal where an annotation is missing: in an image without the child level, the losses of the child level are switched off, and the nesting terms, which penalise child probability outside the annotated parents, are its only supervision (Section 3.6 of the main text; Section S1.4).

#### **S1.3 Calibration**

As in StarDist, the inference settings are chosen on the validation set, in stages. The quality gate and a minimum object size of each level are calibrated at every full validation (Section 3.4) and kept for the selected checkpoint. After training, the mask threshold of each level is chosen in a separate pass over the validation images; then the probability thresholds of the proposals and the shares of the two nesting filters, where they are set to automatic, are searched on as many validation images as fit a time budget of five minutes. On HeLaCytoNuc and BBBC020 these are all validation images (80 and four), on TissueNet 135-141 of the 256 selection tiles for the final models, and for the model without mask refinement 22-40 of the HeLaCytoNuc images. With the default proposal thresholds and no nesting filters, before this search, the full model exceeds the model without mask refinement on all 80 validation images by 0.027-0.041 in nuclear AP and 0.079-0.092 in whole-cell AP (three seeds). Within each pass every image is predicted once, and other values re-assemble the cached candidates; on HeLaCytoNuc, a full inference with the calibrated settings gives the same validation metric as this re-assembly (0.667). Only settings marked as automatic are optimised. The mask thresholds are searched between 0.25 and 0.9, and the default of 0.45 is kept unless the checkpoint metric improves; for the main spheroid model (all three seeds), the search range contains only this default, so it uses 0.45. The proposal thresholds and the filters are searched for HeLaCytoNuc, TissueNet and BBBC020: on TissueNet the search keeps the fixed values of the next sentence, on HeLaCytoNuc it raises the parent threshold to 0.6-0.65 (by seed) and sets the filter of parents containing a child to 0.1, and on BBBC020 it raises the parent threshold to 0.7 and sets the same filter to 0.1. For the 3D and CT models the proposal thresholds are fixed at 0.4 for the child level and 0.3 for the parent level (for the main spheroid model, a threshold search on the validation blocks as in StarDist kept these values), and both filters are off, except on KiTS23, where a child is kept only if at least 10% of it lies inside a parent, a share chosen by hand from the errors of an earlier model on the validation cases. Between the final KiTS23 model and a variant trained with additional hard negative prompts, we kept the final model for its higher validation mass AP (0.142 vs 0.053), although the variant scored higher on the checkpoint metric (0.503 vs 0.485). No non-maximum suppression is applied to the proposals: they are the local maxima of each probability map above its threshold, found with a maximum filter whose window scales with the measured object extent, and a flat plateau gives one proposal. Duplicates are resolved in the assembly (Section 3.5), which writes the masks one at a time in order of predicted quality; a mask is dropped if at least 95% of the smaller of it and an object already written overlap, and is written only if its largest free connected part covers at least half of the mask. Representative inference settings are listed in Table S1. The objective is the checkpoint metric, half the linked JTPR plus half the mean AP of the two levels (the balanced operating point). At the AP-calibrated operating point (Section 4.5), only the quality gates and minimum sizes are calibrated again, for AP alone, from the logged full validation of the selected checkpoint; the checkpoint and all other settings are kept.

*Checkpoint estimate.* The checkpoint metric of Section 3.4 subtracts the pairs lost to the gate of each level separately, so a pair removed by both gates counts twice, and it takes the AP of each level after its own gate only, ignoring that removing a child can also remove its parent through the nesting filter. We compared this estimate with the exact score, obtained by applying both gates to the cached validation predictions of the selected checkpoint and assembling and matching again, for every final model (on TissueNet for the first seed). The exact objective is never below the estimate and exceeds it by 0 to 0.005: by 0.0022-0.0025 on HeLaCytoNuc over the three seeds, 0.0008 on TissueNet, 0-0.0028 on BBBC020, 0 on the spheroid and 0.0052 on KiTS23. Pairs removed by both gates are rare: 20 of the 21 868 validation pairs on TissueNet (0.0009, which changes the objective by 0.0005), one of 4371 for the first HeLaCytoNuc seed and none for the other models. Most of the difference therefore comes from the AP terms; on HeLaCytoNuc, for example, the nuclear gate also removes cells through the nesting filter (whole-cell AP 0.401 with the cell gate alone and 0.410 with both, first seed). Over all logged full validations the double count lowers the estimate by at most 0.0014 on HeLaCytoNuc and 0.0027 on TissueNet and not at all for the spheroid and KiTS23 models, in which one of the two gates removes no pairs at the selected epoch; the BBBC020 runs do not log the pair losses. This bound covers only the double count: by itself it could reorder checkpoints whose stored scores differ by less, as the runner-up does for two of the three HeLaCytoNuc seeds and all three TissueNet seeds (by 0.0001-0.0010), whereas the coupling of the AP terms is not recorded in the training histories, and since only the selected and the last checkpoints are kept, the ranking of the others cannot be checked. For the spheroid and KiTS23 models the double count is zero at every logged validation. An exact joint search of both gates keeps the calibrated gates on TissueNet and KiTS23 and elsewhere raises the validation objective by 0.0004-0.0078, mostly by dropping the cell gate on HeLaCytoNuc (by 0.0004-0.0011) and by changing the size gates on the four BBBC020 validation images.

**Table S1.** Inference settings of the final CytoNucs models: quality gate and minimum object size of the child and of the parent level (pixels or voxels on the output grid of the network; the spheroid at half lateral resolution), mask thresholds of the two levels and the epoch of the selected checkpoint. Proposal thresholds are 0.4 for the child and 0.3 for the parent level, except on HeLaCytoNuc (0.4, and 0.65, 0.6 and 0.6 for the parent level of the three seeds) and on BBBC020 (0.4 and 0.7). Nesting filters (child inside a parent / parent containing a child) are 0 / 0.1 on HeLaCytoNuc and on BBBC020, 0.1 / 0 on KiTS23 and off elsewhere. No non-maximum suppression is applied to the proposals (Section S1.3); on KiTS23 at most 64 prompts per head are used.

| **Model** | **Child gate / min. size** | **Parent gate / min. size** | **Mask threshold child / parent** | **Epoch** |
| --- | --- | --- | --- | --- |
| TissueNet, seed 0 | 0.002 / 8 | 0.428 / 12 | 0.45 / 0.35 | 400 |
| TissueNet, seed 1 | 0.001 / 8 | 0.346 / 14 | 0.35 / 0.35 | 400 |
| TissueNet, seed 2 | 0.002 / 8 | 0.367 / 13 | 0.55 / 0.25 | 360 |
| HeLaCytoNuc, seed 0 | 0.110 / 49 | 0.339 / 94 | 0.55 / 0.35 | 400 |
| HeLaCytoNuc, seed 1 | 0.085 / 45 | 0.342 / 81 | 0.60 / 0.45 | 360 |
| HeLaCytoNuc, seed 2 | 0.160 / 49 | 0.317 / 92 | 0.35 / 0.35 | 360 |
| BBBC020, seed 0 | 0.000 / 1215 | 0.000 / 5291 | 0.75 / 0.25 | 120 |
| BBBC020, seed 1 | 0.694 / 1245 | 0.399 / 5361 | 0.65 / 0.25 | 80 |
| BBBC020, seed 2 | 0.000 / 1214 | 0.643 / 5270 | 0.50 / 0.25 | 80 |
| Spheroid, synthetic pretraining, seed 0 | 0.505 / - | 0.228 / 581 | 0.45 / 0.45 | 440 |
| Spheroid, synthetic pretraining, seed 1 | 0.000 / 168 | 0.376 / 301 | 0.45 / 0.45 | 360 |
| Spheroid, synthetic pretraining, seed 2 | 0.441 / 345 | 0.342 / 556 | 0.45 / 0.45 | 200 |
| Spheroid, from scratch, seed 0 | 0.005 / 213 | 0.000 / 768 | 0.35 / 0.45 | 200 |
| Spheroid, from scratch, seed 1 | 0.269 / 200 | 0.282 / - | 0.50 / 0.45 | 160 |
| Spheroid, from scratch, seed 2 | 0.000 / 213 | 0.193 / 674 | 0.35 / 0.35 | 200 |
| Spheroid, nuclei in 50 cells, seed 0 | 0.448 / 122 | 0.160 / 672 | 0.35 / 0.45 | 160 |
| Spheroid, nuclei in 20 cells, seed 0 | 0.509 / - | 0.185 / - | 0.25 / 0.25 | 120 |
| Spheroid, nuclei in 5 cells, seed 0 | 0.000 / 198 | 0.131 / - | 0.25 / 0.50 | 100 |
| Spheroid, levels in different halves, seed 0 | 0.460 / 545 | 0.442 / 2649 | 0.25 / 0.25 | 160 |
| Spheroid, levels in different halves, seed 1 | 0.441 / 523 | 0.492 / 2117 | 0.45 / 0.35 | 100 |
| Spheroid, levels in different halves, seed 2 | 0.515 / 556 | 0.336 / - | 0.35 / 0.25 | 140 |
| Spheroid, cytoplasm only, seed 0 | - | 0.555 / 3115 | - / 0.35 | 180 |
| Spheroid, cytoplasm only, seed 1 | - | 0.176 / - | - / 0.35 | 200 |
| Spheroid, cytoplasm only, seed 2 | - | 0.128 / 1188 | - / 0.25 | 180 |
| Spheroid, separate nucleus network, synthetic pretraining | 0.563 / 511 | - | 0.45 / - | 440 |
| Spheroid, separate cell network, synthetic pretraining | - | 0.629 / - | - / 0.45 | 560 |
| Spheroid, nucleus only, nuclei in 20 cells, seed 0 | 0.487 / 434 | - | 0.25 / - | 60 |
| Spheroid, nucleus only, nuclei in 5 cells, seed 0 | 0.261 / 469 | - | 0.25 / - | 120 |
| KiTS23 (mass / kidney) | 0.608 / 120 | 0.961 / 1983 | 0.60 / 0.70 | 520 |

#### **S1.4 Partial annotation**

If a training image lacks the annotation of a whole level, the loss terms of that level are switched off for it, while the nesting terms stay and use the annotation that exists: without children, the hinge of Equation (4) has no voxels and the outside region of Equation (3) is everything outside the annotated parents; without parents, the hinge target is zero, so the hinge vanishes, and the outside region is everything outside the annotated children. If part of a level is unannotated, for example children labelled in only some parents, those voxels carry an unknown label. The voxel terms of the level then average over known voxels only, the mask cross-entropy ignores unknown voxels, and a prompt with an empty target is skipped when it touches unknown voxels, since an empty target there may only mean that the object was not annotated. The Lovász term and the IoU target of the quality head compare a mask only with its own annotated object, whose extent is known, and are therefore computed over all voxels; a skipped prompt is also left out of the quality loss. Unknown regions within an incomplete parent annotation are treated as possible parents and excluded from the outside region of Equation (3). A missing parent level, in contrast, is not marked as unknown: the outside region is then defined by the child annotation alone, which must therefore be complete in such images. For unannotated children, the outside-region penalties assume that they lie within annotated parents or within regions where the parent annotation is unknown; parts of unannotated children beyond these areas are penalised as background.

#### **S1.5 Loss weights**

Table S2 lists the weight of every loss term of the final 2D, spheroid, synthetic and KiTS23 models; terms with weight zero in every final model are omitted.

**Table S2.** Loss weights of the final models. The 2D models of TissueNet, HeLaCytoNuc and BBBC020 share one set of weights; the spheroid model is the main model of Table 3 and the KiTS23 model that of Table 4; the synthetic three-level models use the weights of the spheroid column. A term marked as added is summed into the term above it and shares its weight; the radial overlap loss is scaled by the median object size. The IoU-aware target and the two nesting terms are zero until epoch 30 and reach their full weight linearly at epoch 60; the mask losses have no warm-up, and the background regulariser of StarDist on the rays keeps its default weight of 10⁻⁴.

| **Term** | **2D (recipe F)** | **Spheroid, synthetic** | **KiTS23** |
| --- | --- | --- | --- |
| Probability head, binary cross-entropy (child / parent) | 1.0 / 1.0 | 1.0 / 1.0 | 1.0 / 1.0 |
| IoU-aware target, exponent γ of Q in Eq. S2 (0: target of StarDist) | 1.0 | 0 | 1.0 |
| Object-averaged cross-entropy, added to the binary cross-entropy (child / parent) | 0.25 / 0.25 | 0.25 / 0.25 | 0.25 / 0.25 |
| Peak term, added to the binary cross-entropy | 0.25 | 0.25 | 0.25 |
| Ray distances, L1 (child / parent) | 0.2 / 0.5 | 0.2 / 0.5 | 0.2 / 0.5 |
| Radial overlap loss −log Q, added to the ray term | 1.0 | 0 | 1.0 |
| Outside term LWBR, Eq. (3) | 0.15 | 0.15 | 0.15 |
| Containment term Lcont, Eq. (4) | 0.1 | 0.1 | 0.1 |
| Hinge weight wh in Eq. (4) | 0.15 | 0.15 | 0.15 |
| Mask refinement, 0.5 three-class cross-entropy + 0.5 Lovász, coarse and full-resolution masks (child / parent) | 0.4 / 0.4 | 0.4 / 0.4 | 0.4 / 0.4 |
| Weight of a prompt with an empty target in that cross-entropy | 0.25 | 0.25 | 0.25 |
| Prompt consistency (K > 1) | 0.1 | 0.1 | 0.1 |
| Separation of the parent prompts (K > 1) | 0.1 | 0.1 | 0.1 |
| Mask quality, squared error against the mask IoU | 0.1 | 0.1 | 0.1 |
| Quality ranking, Eq. (2) | 0.1 | 0.1 | 0.1 |
| Semantic head, 0.5 binary cross-entropy + 0.5 Lovász | 1.0 | 1.0 | 1.0 |
| Per-slice Dice of the refined masks (child / parent) | 0 / 0 | 0.1 / 0.1 | 0.1 / 0.1 |

#### **S1.6 Tiling and reproducibility of the inference**

As in StarDist, the tiles of the StarDist heads overlap by at least the receptive field of the heads; in 3D the windows along Z have the size of the training crop and are blended with a Hann window.

TensorFlow selects the cuDNN convolution algorithms by timing them, so two runs of the same CytoNucs model on the same input can differ in a few boundary pixels. On 40 test inputs, up to about 60 of 3000-4800 objects differed between two runs, each with an IoU of at least 0.92 with its counterpart, and AP differed by a few 10⁻⁴. With the environment variable TF_CUDNN_USE_AUTOTUNE=0, two runs give identical labels at the same speed. All reported experiments used the default setting.

### **S2 Data**

#### **S2.1 HeLaCytoNuc clean-up**

On part of the training and validation images CellProfiler annotated only a few of the visible cells. We exclude an image when fewer than half of the nuclei visible in the nuclear channel are annotated, which removes 239 training images, 48 of the 128 validation images drawn at random from the 535 and 9 CellProfiler test images. Visible nuclei are counted automatically on the nuclear channel by local thresholding, keeping components of 0.3-4 times the median annotated nucleus area; on the hand-drawn test images, whose annotation is complete, this rule flags none. The list of excluded images is included in the code repository (Code availability). In three hand-drawn test masks with more than 255 objects, the 8-bit labels had overflowed, so that one label named two distant nuclei; we relabelled them by connected component; the original and corrected masks are included in the code repository. All models trained or fine-tuned on HeLaCytoNuc use the cleaned training set, and all methods are evaluated on the corrected test sets.

#### **S2.2 Synthetic three-level volumes**

We sampled whole donor cells together with their nuclei from the training blocks of the HeLa-MRC-5 spheroid. To vary their outlines, we randomised the phases of Fourier modes 3-24 of the log radial contours while preserving their amplitudes (Theiler et al., 1992). We varied object size using log-normal scale factors with a bandwidth estimated from donor log-volumes (Silverman, 1986). We packed cells by Eden-like cluster growth (Eden, 1961) using the measured gaps and directions between neighbouring cells and kept each nucleus inside its cell. We used donor colours and calibrated texture, blur and intensity-dependent noise against the training blocks, estimating noise variance with the method of Immerkær (1996). To compare real and synthetic shapes, we calculated sphericity from surface areas obtained by marching cubes (Lorensen and Cline, 1987). Nucleoli are not annotated anywhere and are added with assumed numbers (one to three per nucleus), sizes and darkness. The test volumes contain 907 nucleolus-nucleus and 494 nucleus-cytoplasm pairs. The generator is released with the code of CytoNucs (dataset_prep/synthetic); the synthetic cells are rounder and about 19% larger than the annotated ones. All three synthetic splits draw their donors from the same pool of whole annotated cells, so the test volumes contain new outlines and arrangements of the same donors rather than independent data; the synthetic experiment tests the three-level mechanism, not the segmentation of real nucleoli.

#### **S2.3 Nesting in the annotations**

Table S3 measures in the annotations how far each child lies inside its parent. The share of the child inside its own parent, and whether at least 99% of it lies inside, are computed per annotated pair; the centroid offset is the distance between the centroids of child and parent in units of the equivalent radius of the parent, measured in the whitened coordinates of the parent so that it does not depend on the voxel size; the share of child pixels or voxels outside every parent is computed per image. The CellProfiler training masks of HeLaCytoNuc grow each cell from its nucleus, so that their nuclei are contained by construction, whereas in TissueNet nuclei and cells were annotated separately. The nuclei of HeLaCytoNuc are not more central than those of the other datasets. On BBBC020 the pixels outside every parent belong to nuclei without an annotated cell, and on KiTS23 the kidney mask includes its masses, which lie near its edge.

**Table S3.** Nesting of the child level in the parent level in the annotations: median [interquartile range] over the annotated pairs (child inside its parent, centroid offset) or over the images (child outside every parent), and the share of pairs with at least 99% of the child inside its parent. The training masks of HeLaCytoNuc are CellProfiler masks, the test masks are drawn by hand; the spheroid is measured at half lateral resolution. External HeLa Kyoto: median over the three experts, with their range in brackets.

| **Dataset** | **Pairs** | **Child inside its parent** | **Pairs with ≥ 99% inside** | **Centroid offset / parent radius** | **Child outside every parent** |
| --- | --- | --- | --- | --- | --- |
| TissueNet (all splits) | 1 077 862 | 0.982 [0.932, 1.000] | 0.414 | 0.136 [0.075, 0.239] | 0.009 [0.002, 0.030] |
| HeLaCytoNuc, training (CellProfiler) | 106 174 | 1.000 [1.000, 1.000] | 0.931 | 0.280 [0.177, 0.404] | 0.000 |
| HeLaCytoNuc, test (hand-drawn) | 18 696 | 1.000 [1.000, 1.000] | 0.791 | 0.316 [0.203, 0.453] | 0.010 [0.006, 0.014] |
| BBBC020 (all images) | 529 | 1.000 [1.000, 1.000] | 0.853 | 0.281 [0.180, 0.392] | 0.208 [0.143, 0.328] |
| External HeLa Kyoto (three experts) | 211-217 | 1.000 [1.000, 1.000] | 0.945 (0.915-0.962) | 0.341 (0.339-0.349) | 0.000 (0.000-0.002) |
| HeLa-MRC-5 spheroid (whole annotated volume) | 457 | 0.977 [0.902, 0.999] | 0.392 | 0.322 [0.240, 0.437] | 0.004 |
| Synthetic, nucleolus-nucleus (all volumes) | 8 928 | 1.000 | 1.000 | 0.435 [0.325, 0.538] | 0.000 |
| Synthetic, nucleus-cytoplasm (all volumes) | 4 807 | 1.000 | 1.000 | 0.264 [0.183, 0.375] | 0.000 |
| KiTS23, mass-kidney (all cases) | 1 350 | 1.000 | 1.000 | 0.789 [0.627, 0.902] | 0.000 |

#### **S2.4 Blocks of the HeLa-MRC-5 spheroid**

The annotated spheroid volume (45 × 2048 × 2048 voxels) is divided laterally into a grid of 4 × 4 blocks of 512 × 512 pixels, each spanning the full depth (Table S4). The validation and test blocks are predicted over the full depth with 192 pixels of the surrounding volume as image context, whose labels are not used. An object belongs to the block whose lateral area holds its centroid: the annotated objects of a block, complete from the annotation of the whole volume, are matched with the predicted objects whose centroid lies in it, so that an object crossing a block border is scored once and as a whole.

Four channels were acquired, each stored as one source RGB stack: DAPI (excitation 405 nm, source channel ch00), EGFP-α-tubulin (488 nm, ch01), H2B-mCherry (552 nm, ch02) and actin (638 nm, ch03), with the laser intensity adjusted separately for each channel. For acquisition 012, we combined the four source RGB stacks (“ch00”-“ch03”) into a single RGB volume of 45 × 2048 × 2048 voxels (Z × Y × X). We independently scaled each stack to [0, 1] using its minimum and maximum across all voxels and RGB components. We then summed the four stacks component-wise at each voxel, clipped the result to [0, 1], multiplied by 255 and saved the volume as an 8-bit RGB TIFF with one page per z-slice. In the merged RGB volume, DAPI appears in the blue component, EGFP-α-tubulin in the green component and H2B-mCherry in the red component. DAPI labels nuclei, whereas EGFP-α-tubulin and H2B-mCherry are expressed in the HeLa Kyoto cells and visualise microtubules and chromatin, respectively. Imaging used a 25×/0.95 detection objective with a mounted 2.5-mm mirror device, a 2.5×/0.07 illumination objective and a Leica DFC9000 sCMOS camera, with a lateral pixel size of 0.144 µm and a z-step of 3.7 µm. Nuclear and cytoplasm annotations are stored in separate TIFF label volumes, with unique instance identifiers within each volume.

**Table S4.** Split of the 4 × 4 lateral blocks of the spheroid volume; rows and columns give the pixel ranges in y and x.

| **y \ x** | **0-512** | **512-1024** | **1024-1536** | **1536-2048** |
| --- | --- | --- | --- | --- |
| 0-512 | train | train | train | train |
| 512-1024 | test | train | test | train |
| 1024-1536 | train | train | train | train |
| 1536-2048 | train | validation | validation | train |

### **S3 Baselines**

#### **S3.1 HydraStarDist with the within-boundary regularisation**

In the released code (github.com/plaque2/napari-hydra, commit c68ae35: the layer ActivityRegularizationLayer of blocks_hydra with the loss masked_loss_wbr of base_hydra) the within-boundary regularisation has no gradient: the layer receives the input image as its mask and binarises the sigmoid outputs. A gradient check confirms this: wired as in the released code, the loss is 1.0 for any prediction, and its gradient is exactly zero with respect to both probability maps and to every trainable weight of the network. HydraStarDist therefore trains without it, and we also report HydraStarDist+WBR, trained with our differentiable implementation of the loss of their Eq. 5, computed on the probability maps of the two branches in place of binary masks and with its ratio capped at 0.99. This loss equals 1/(1 + ε − r) with ε = 10⁻⁷, where r is the child probability weighted by one minus the parent probability, summed over the crop and divided by its ground-truth background area. The same check shows that our implementation matches central finite differences (relative error below 10⁻⁶) and the closed-form derivative of this expression, and that its gradient reaches both probability heads but not the ray heads. As r approaches the cap from below, the loss approaches approximately 100 and its derivative with respect to r approaches approximately 10⁴; above the cap the derivative is zero. In the dense TissueNet crops the background area is small, so r is large from the start of training (the loss averages 3.6 in the first epoch, against 1.1 on HeLaCytoNuc), and we hypothesise that the failure of this run on TissueNet is related to the scale and optimisation dynamics of this term on dense crops; the loss values alone do not establish the mechanism. Our implementation, the gradient check (baselines/hydrastardist/check_wbr_gradient.py) and the training configurations are included in the code repository (Code availability).

On TissueNet this run reaches AP 0.010 for nuclei and 0.100 for whole cells and a linked JTPR of 0.021 on the test tiles, and 0.009, 0.081 and 0.017 on the additional evaluation tiles; on HeLaCytoNuc it trains normally (Table S13).

### **S4 Results**

#### **S4.1 Matching threshold**

At the settings of Table S13, CytoNucs also links the most pairs of the methods in Table S5 on TissueNet, its additional evaluation tiles and HeLaCytoNuc when pairs are matched at IoU 0.3 or 0.7. On the HeLaCytoNuc CellProfiler masks, the gap in linked JTPR between CytoNucs and HydraStarDist increased from 0.047 at IoU 0.3 to 0.130 at IoU 0.7. On the hand-drawn masks, InstanSeg (0.460), Cellpose-SAM (0.458) and fine-tuned Cellpose (0.457) came closest to CytoNucs (0.478) at IoU 0.7. On the TissueNet test tiles, InstanSeg, the strongest baseline at IoU 0.3 and 0.5, falls slightly behind HydraStarDist at 0.7 (0.720 ± 0.008 against 0.724 ± 0.002), so the pairs it finds are matched less closely. On the additional evaluation tiles Cellpose-SAM is the strongest baseline at all three thresholds and comes closest at IoU 0.7 (0.686 ± 0.001 against 0.691 ± 0.002 for CytoNucs). Calibrated for the objective of CytoNucs, StarDist and HydraStarDist reach or slightly exceed it on the HeLaCytoNuc test at IoU 0.3 (0.873 and 0.875 against 0.870), but not at 0.7 (0.371 and 0.430 against 0.478): the pairs they gain at the more permissive setting are matched loosely. On BBBC020 pretrained Cellpose links at least as many pairs as any other method at every threshold, about one pair more than CytoNucs at IoU 0.3 and 0.5 and three more at 0.7 (0.808 against 0.776 ± 0.015), and at IoU 0.7 fine-tuned Cellpose is slightly ahead of CytoNucs (0.795 ± 0.020 against 0.776 ± 0.015, about two pairs); with 104 pairs, one pair changes JTPR by about 0.01.

Table S5 counts the pairs at one threshold at a time. Averaged over IoU 0.50-0.95, as AP is (Equation 6), linked JTPR keeps CytoNucs first on HeLaCytoNuc and TissueNet (means over three seeds; CytoNucs at the operating point of Table 2, the baselines at their original settings and calibrated for the objective of CytoNucs): 0.397 and 0.522 on the hand-drawn and CellProfiler HeLaCytoNuc tests, against at most 0.387 and 0.509, and 0.627 and 0.560 on the TissueNet test and additional evaluation tiles, against at most 0.608 and 0.544 (the additional tiles at the original settings only). On BBBC020 fine-tuned Cellpose is level with CytoNucs (0.556 ± 0.003 against 0.554 ± 0.012) and pretrained Cellpose ahead (0.578, first seed). A pair counts at a threshold if both of its objects are matched in the one-to-one matching at IoU 0.5 with at least that IoU and are linked; matching anew at every threshold changes these values by at most 0.0013. Per level, the F1 score at IoU 0.5 and the panoptic quality (PQ, the F1 score times the mean IoU of the matched objects; Kirillov et al., 2019) give a similar picture. On TissueNet CytoNucs has the highest PQ at both levels (0.817 and 0.750 on the test tiles, against at most 0.814 and 0.740). On the hand-drawn HeLaCytoNuc test it has the highest cytoplasm F1 (0.755 against at most 0.747) and the same cytoplasm PQ as fine-tuned Cellpose at its original settings (0.587), while InstanSeg at its original settings is level or slightly ahead at the nuclear level (F1 0.900 and PQ 0.732 against 0.899 and 0.730). On BBBC020 fine-tuned Cellpose and Cellpose-SAM are ahead at both levels (PQ 0.784 and 0.762, and 0.794 and 0.720, against 0.760 and 0.686).

**Table S5.** Linked JTPR with pairs matched at IoU 0.3, 0.5 and 0.7, at the settings of Table S13; ± SD over the three training seeds; pretrained Cellpose is not trained and has no spread. External HeLa Kyoto: the frozen HeLaCytoNuc models at the settings of their own code, mean over the three experts for each seed. At the operating points of Table 2, StarDist and HydraStarDist reach 0.873 and 0.875 at IoU 0.3 and 0.371 and 0.430 at IoU 0.7 on the HeLaCytoNuc test.

| **Dataset** | **Method** | **IoU 0.3** | **IoU 0.5** | **IoU 0.7** |
| --- | --- | --- | --- | --- |
| TissueNet | CytoNucs | 0.924 ± 0.001 | 0.887 ± 0.002 | 0.752 ± 0.003 |
| TissueNet | StarDist, CytoNucs budget | 0.866 ± 0.003 | 0.836 ± 0.003 | 0.715 ± 0.003 |
| TissueNet | StarDist, default recipe | 0.855 ± 0.003 | 0.820 ± 0.004 | 0.675 ± 0.003 |
| TissueNet | HydraStarDist | 0.867 ± 0.001 | 0.840 ± 0.001 | 0.724 ± 0.002 |
| TissueNet | Cellpose 3, fine-tuned | 0.873 ± 0.001 | 0.836 ± 0.001 | 0.695 ± 0.000 |
| TissueNet | Cellpose 3, pretrained | 0.700 | 0.649 | 0.455 |
| TissueNet | InstanSeg | 0.903 ± 0.005 | 0.863 ± 0.005 | 0.720 ± 0.008 |
| TissueNet | Cellpose-SAM, fine-tuned | 0.890 ± 0.001 | 0.853 ± 0.001 | 0.712 ± 0.001 |
| TissueNet, additional evaluation tiles | CytoNucs | 0.903 ± 0.003 | 0.855 ± 0.001 | 0.691 ± 0.002 |
| TissueNet, additional evaluation tiles | StarDist, CytoNucs budget | 0.843 ± 0.000 | 0.804 ± 0.001 | 0.648 ± 0.003 |
| TissueNet, additional evaluation tiles | StarDist, default recipe | 0.834 ± 0.001 | 0.790 ± 0.001 | 0.622 ± 0.002 |
| TissueNet, additional evaluation tiles | HydraStarDist | 0.842 ± 0.003 | 0.805 ± 0.003 | 0.659 ± 0.001 |
| TissueNet, additional evaluation tiles | Cellpose 3, fine-tuned | 0.843 ± 0.000 | 0.799 ± 0.000 | 0.646 ± 0.001 |
| TissueNet, additional evaluation tiles | Cellpose 3, pretrained | 0.674 | 0.623 | 0.425 |
| TissueNet, additional evaluation tiles | InstanSeg | 0.859 ± 0.006 | 0.811 ± 0.006 | 0.653 ± 0.007 |
| TissueNet, additional evaluation tiles | Cellpose-SAM, fine-tuned | 0.872 ± 0.001 | 0.833 ± 0.000 | 0.686 ± 0.001 |
| HeLaCytoNuc | CytoNucs | 0.870 ± 0.004 | 0.739 ± 0.004 | 0.478 ± 0.005 |
| HeLaCytoNuc | StarDist, CytoNucs budget | 0.828 ± 0.006 | 0.696 ± 0.013 | 0.391 ± 0.027 |
| HeLaCytoNuc | HydraStarDist | 0.829 ± 0.012 | 0.702 ± 0.010 | 0.419 ± 0.005 |
| HeLaCytoNuc | HydraStarDist+WBR | 0.858 ± 0.001 | 0.716 ± 0.002 | 0.405 ± 0.010 |
| HeLaCytoNuc | Cellpose 3, fine-tuned | 0.770 ± 0.009 | 0.677 ± 0.007 | 0.457 ± 0.011 |
| HeLaCytoNuc | Cellpose 3, pretrained | 0.667 | 0.523 | 0.297 |
| HeLaCytoNuc | InstanSeg | 0.844 ± 0.020 | 0.716 ± 0.011 | 0.460 ± 0.001 |
| HeLaCytoNuc | Cellpose-SAM, fine-tuned | 0.796 ± 0.004 | 0.693 ± 0.002 | 0.458 ± 0.001 |
| HeLaCytoNuc, CellProfiler masks | CytoNucs | 0.937 ± 0.001 | 0.838 ± 0.000 | 0.613 ± 0.001 |
| HeLaCytoNuc, CellProfiler masks | StarDist, CytoNucs budget | 0.895 ± 0.008 | 0.764 ± 0.023 | 0.443 ± 0.050 |
| HeLaCytoNuc, CellProfiler masks | HydraStarDist | 0.890 ± 0.012 | 0.773 ± 0.010 | 0.483 ± 0.011 |
| HeLaCytoNuc, CellProfiler masks | HydraStarDist+WBR | 0.917 ± 0.002 | 0.783 ± 0.005 | 0.466 ± 0.013 |
| HeLaCytoNuc, CellProfiler masks | Cellpose 3, fine-tuned | 0.852 ± 0.008 | 0.780 ± 0.006 | 0.595 ± 0.003 |
| HeLaCytoNuc, CellProfiler masks | Cellpose 3, pretrained | 0.703 | 0.574 | 0.368 |
| HeLaCytoNuc, CellProfiler masks | InstanSeg | 0.905 ± 0.018 | 0.806 ± 0.012 | 0.589 ± 0.007 |
| HeLaCytoNuc, CellProfiler masks | Cellpose-SAM, fine-tuned | 0.864 ± 0.004 | 0.789 ± 0.002 | 0.593 ± 0.001 |
| BBBC020 | CytoNucs | 0.923 ± 0.010 | 0.923 ± 0.010 | 0.776 ± 0.015 |
| BBBC020 | StarDist, CytoNucs budget | 0.673 ± 0.067 | 0.667 ± 0.058 | 0.599 ± 0.078 |
| BBBC020 | StarDist, default recipe | 0.811 ± 0.070 | 0.792 ± 0.070 | 0.590 ± 0.073 |
| BBBC020 | HydraStarDist | 0.776 ± 0.063 | 0.747 ± 0.063 | 0.532 ± 0.048 |
| BBBC020 | Cellpose 3, fine-tuned | 0.891 ± 0.011 | 0.891 ± 0.011 | 0.795 ± 0.020 |
| BBBC020 | Cellpose 3, pretrained | 0.933 | 0.933 | 0.808 |
| BBBC020 | InstanSeg | 0.910 ± 0.020 | 0.881 ± 0.020 | 0.686 ± 0.031 |
| BBBC020 | Cellpose-SAM, fine-tuned | 0.827 ± 0.000 | 0.821 ± 0.006 | 0.718 ± 0.020 |
| External HeLa Kyoto | CytoNucs | 0.906 ± 0.011 | 0.846 ± 0.015 | 0.648 ± 0.027 |
| External HeLa Kyoto | StarDist, CytoNucs budget | 0.790 ± 0.031 | 0.737 ± 0.030 | 0.494 ± 0.044 |
| External HeLa Kyoto | StarDist, default recipe | 0.748 ± 0.022 | 0.680 ± 0.018 | 0.429 ± 0.013 |
| External HeLa Kyoto | HydraStarDist | 0.826 ± 0.053 | 0.784 ± 0.046 | 0.582 ± 0.031 |
| External HeLa Kyoto | HydraStarDist+WBR | 0.859 ± 0.021 | 0.808 ± 0.016 | 0.560 ± 0.021 |
| External HeLa Kyoto | Cellpose 3, fine-tuned | 0.725 ± 0.054 | 0.662 ± 0.057 | 0.432 ± 0.062 |
| External HeLa Kyoto | InstanSeg | 0.805 ± 0.032 | 0.696 ± 0.021 | 0.449 ± 0.041 |
| External HeLa Kyoto | Cellpose-SAM, fine-tuned | 0.807 ± 0.011 | 0.755 ± 0.011 | 0.553 ± 0.027 |

#### **S4.2 Pair recovery without the link**

The HydraStarDist paper counts a pair as recovered when both of its objects are matched, without asking for the predicted link, and divides either by the annotated children or by the annotated parents. Table S6 gives both rates next to our linked JTPR and to the pooled share of annotated pairs whose two objects are matched whatever the link. Under the rates of the HydraStarDist paper CytoNucs is first among the methods of Table S6 on every test set. Requiring the link lowers the pair rate by at most 0.019 for every method except CytoNucs and InstanSeg on BBBC020 (0.038 and 0.022). Among the pairs whose two objects are matched, at least 98% are linked correctly by every method of Table S6 on TissueNet and HeLaCytoNuc (CytoNucs 98.1% and 98.7%, means over three training seeds) and 96.0% by CytoNucs on BBBC020, so differences in linked JTPR come mainly from the segmentation of the two objects rather than from the parent assignment. On BBBC020 the rate over the children divides by all annotated nuclei, including the many nuclei without an annotated cell, and is therefore far below the pair-based rates.

**Table S6.** Pair recovery at IoU 0.5, mean over three training seeds (BBBC020: the final inference of Table S13; pretrained Cellpose, which is not trained, and HydraStarDist+WBR on TissueNet (Section S3.1): single runs): our linked JTPR, the pooled share of annotated pairs whose child and parent are both matched regardless of the predicted link, and the joint true-positive rates of the HydraStarDist paper over the annotated children and over the annotated parents, averaged over the images as in that paper. The SD over the seeds is at most 0.006 on TissueNet, 0.026 on HeLaCytoNuc and 0.075 on BBBC020. External HeLa Kyoto: the frozen HeLaCytoNuc models at the settings of their own code, mean over the three experts for each seed.

| **Dataset** | **Method** | **Linked JTPR** | **Both matched, any link** | **HydraStarDist rate, children** | **HydraStarDist rate, parents** |
| --- | --- | --- | --- | --- | --- |
| TissueNet | CytoNucs | 0.887 | 0.904 | 0.888 | 0.793 |
| TissueNet | StarDist, CytoNucs budget | 0.836 | 0.848 | 0.832 | 0.744 |
| TissueNet | StarDist, default recipe | 0.820 | 0.829 | 0.814 | 0.731 |
| TissueNet | HydraStarDist | 0.840 | 0.853 | 0.838 | 0.749 |
| TissueNet | HydraStarDist+WBR | 0.021 | 0.021 | 0.023 | 0.022 |
| TissueNet | Cellpose 3, fine-tuned | 0.836 | 0.843 | 0.832 | 0.749 |
| TissueNet | Cellpose 3, pretrained | 0.649 | 0.652 | 0.619 | 0.565 |
| TissueNet | InstanSeg | 0.863 | 0.877 | 0.868 | 0.781 |
| TissueNet | Cellpose-SAM, fine-tuned | 0.853 | 0.863 | 0.847 | 0.761 |
| HeLaCytoNuc | CytoNucs | 0.739 | 0.749 | 0.783 | 0.713 |
| HeLaCytoNuc | StarDist, CytoNucs budget | 0.696 | 0.702 | 0.732 | 0.668 |
| HeLaCytoNuc | HydraStarDist | 0.702 | 0.709 | 0.741 | 0.678 |
| HeLaCytoNuc | HydraStarDist+WBR | 0.716 | 0.723 | 0.750 | 0.686 |
| HeLaCytoNuc | Cellpose 3, fine-tuned | 0.677 | 0.685 | 0.719 | 0.652 |
| HeLaCytoNuc | Cellpose 3, pretrained | 0.523 | 0.529 | 0.504 | 0.456 |
| HeLaCytoNuc | InstanSeg | 0.716 | 0.726 | 0.759 | 0.691 |
| HeLaCytoNuc | Cellpose-SAM, fine-tuned | 0.693 | 0.701 | 0.734 | 0.668 |
| HeLaCytoNuc, CellProfiler masks | CytoNucs | 0.838 | 0.843 | 0.854 | 0.854 |
| HeLaCytoNuc, CellProfiler masks | StarDist, CytoNucs budget | 0.764 | 0.767 | 0.776 | 0.776 |
| HeLaCytoNuc, CellProfiler masks | HydraStarDist | 0.773 | 0.777 | 0.792 | 0.792 |
| HeLaCytoNuc, CellProfiler masks | HydraStarDist+WBR | 0.783 | 0.786 | 0.797 | 0.797 |
| HeLaCytoNuc, CellProfiler masks | Cellpose 3, fine-tuned | 0.780 | 0.786 | 0.786 | 0.786 |
| HeLaCytoNuc, CellProfiler masks | Cellpose 3, pretrained | 0.574 | 0.579 | 0.532 | 0.532 |
| HeLaCytoNuc, CellProfiler masks | InstanSeg | 0.806 | 0.813 | 0.826 | 0.826 |
| HeLaCytoNuc, CellProfiler masks | Cellpose-SAM, fine-tuned | 0.789 | 0.795 | 0.801 | 0.801 |
| BBBC020 | CytoNucs | 0.923 | 0.962 | 0.772 | 0.958 |
| BBBC020 | StarDist, CytoNucs budget | 0.667 | 0.673 | 0.574 | 0.715 |
| BBBC020 | StarDist, default recipe | 0.792 | 0.798 | 0.655 | 0.828 |
| BBBC020 | HydraStarDist | 0.747 | 0.747 | 0.620 | 0.786 |
| BBBC020 | Cellpose 3, fine-tuned | 0.891 | 0.910 | 0.736 | 0.926 |
| BBBC020 | Cellpose 3, pretrained | 0.933 | 0.942 | 0.751 | 0.951 |
| BBBC020 | InstanSeg | 0.881 | 0.904 | 0.727 | 0.914 |
| BBBC020 | Cellpose-SAM, fine-tuned | 0.821 | 0.833 | 0.662 | 0.843 |
| External HeLa Kyoto | CytoNucs | 0.846 | 0.853 | 0.849 | 0.800 |
| External HeLa Kyoto | StarDist, CytoNucs budget | 0.737 | 0.741 | 0.774 | 0.728 |
| External HeLa Kyoto | StarDist, default recipe | 0.680 | 0.683 | 0.734 | 0.694 |
| External HeLa Kyoto | HydraStarDist | 0.784 | 0.791 | 0.827 | 0.782 |
| External HeLa Kyoto | HydraStarDist+WBR | 0.808 | 0.816 | 0.830 | 0.786 |
| External HeLa Kyoto | Cellpose 3, fine-tuned | 0.662 | 0.665 | 0.680 | 0.645 |
| External HeLa Kyoto | InstanSeg | 0.696 | 0.706 | 0.724 | 0.680 |
| External HeLa Kyoto | Cellpose-SAM, fine-tuned | 0.755 | 0.762 | 0.757 | 0.713 |

#### **S4.3 Operating points and test-time augmentation**

On BBBC020, in one training run, quality gates calibrated for AP alone on top of the calibrated proposal thresholds lower both the whole-cell AP (0.443 vs 0.464 for the same run) and JTPR (0.750 vs 0.923). Flip test-time augmentation leaves the TissueNet scores unchanged; on BBBC020, with the calibrated thresholds, it changes AP by at most 0.005 and leaves JTPR unchanged, and on HeLaCytoNuc it changes nuclear AP by 0.001 and leaves whole-cell AP and JTPR unchanged (AP 0.492 and 0.324, JTPR 0.736, against 0.493, 0.324 and 0.736 for the first seed).

For their own operating points, StarDist and HydraStarDist use the threshold optimisation of StarDist (matching accuracy averaged over IoU 0.3, 0.5 and 0.7) and Cellpose a grid search for the highest AP (Section 4.3). For the objective of CytoNucs, StarDist and HydraStarDist search probability thresholds of 0.2-0.7 besides their own, the two fine-tuned Cellpose models their cell probability and flow thresholds, and InstanSeg, which sets both levels with one pair of seed and mask thresholds, searches that pair (seed thresholds 0.3-0.9, mask thresholds 0.3-0.6) with its own links.

The calibration for the objective of CytoNucs (Table 2) searches the settings of each level of the baselines but not the two nesting filters of Section 3.5. Adding both filters (0, 0.1, 0.25 or 0.5 each) to the search for StarDist, HydraStarDist and the two fine-tuned Cellpose models, on the same validation images and for each training seed, raises their linked JTPR on the test sets by at most 0.010 (StarDist on BBBC020, 0.827 to 0.837), so every baseline remains below CytoNucs on every dataset (hand-drawn HeLaCytoNuc 0.714-0.730 vs 0.739, CellProfiler masks 0.786-0.818 vs 0.838, TissueNet 0.847-0.869 vs 0.887, BBBC020 0.830-0.891 vs 0.923). The filters mainly raise the whole-cell AP of the StarDist models: on BBBC020 from 0.301 to 0.377 for StarDist and from 0.234 to 0.333 for HydraStarDist, and on the CellProfiler masks from 0.265 to 0.279 and from 0.290 to 0.303. For the fine-tuned Cellpose models they change whole-cell AP by -0.006 to +0.009, and on TissueNet the validation search selects no filter for either. Fine-tuned Cellpose then reaches a whole-cell AP of 0.426 on the CellProfiler masks, against 0.417 without the filters and 0.422 for CytoNucs, and 0.321 on the hand-drawn annotations, against 0.325. Nuclear AP changes by at most 0.002. InstanSeg, which links its levels itself, is not included.

#### **S4.4 Tests over seeds and pairs**

At the original settings of each method (Table S13), Welch’s t-test over the three training seeds gives p < 0.001 for the JTPR lead of CytoNucs on TissueNet over the StarDist models, HydraStarDist and fine-tuned Cellpose, and p = 0.04 for its JTPR lead over HydraStarDist on BBBC020 (p = 0.003 for whole-cell AP). Against InstanSeg, also trained with three seeds, the JTPR lead of CytoNucs gives p = 0.007 on the TissueNet test tiles, p = 0.004 on the additional evaluation tiles, p = 0.059 on the hand-drawn HeLaCytoNuc test, p = 0.043 on its CellProfiler test masks and p = 0.050 on BBBC020, and its whole-cell AP lead p = 0.006 and 0.018 on the two TissueNet sets, p < 0.001 on both HeLaCytoNuc tests and p = 0.003 on BBBC020. In nuclear AP the differences are small: CytoNucs is 0.006 and 0.005 higher on TissueNet (p = 0.42 and 0.46), InstanSeg 0.004 higher on the hand-drawn HeLaCytoNuc test (p = 0.50), and CytoNucs 0.013 higher on the CellProfiler masks (p = 0.017) and 0.036 higher on BBBC020 (p = 0.020). With three runs per method the tests have little power and are not corrected for the number of comparisons, so values on either side of 0.05 do not mark a sharp boundary; they describe the variability of training on a fixed test set, and Section S4.8 gives the uncertainty over the test images; the means and SD they rest on are given in Tables 2 and S13 and Section 4.5. These tests describe the variation from retraining on fixed data, not from new samples.

For the first training seeds on BBBC020, a paired bootstrap over the 104 pairs (10 000 resamples) puts CytoNucs ahead of StarDist and HydraStarDist in every resample (by 0.21-0.32), ahead of fine-tuned Cellpose in 94% of them (+0.038, 95% interval 0.000 to 0.087) and level with pretrained Cellpose (95% interval of the difference -0.048 to 0.029).

The two test blocks of the HeLa-MRC-5 spheroid hold 56 annotated pairs, 49 of them in one block, so a bootstrap over the pairs describes the variability within this sample, not across specimens. A paired bootstrap over the 56 pairs (10 000 resamples) puts CytoNucs with synthetic pretraining ahead of StarDist-3D trained in the same way (first seed of each) in 99.98% of the resamples (+0.179, 95% interval 0.071 to 0.286), and ahead of plain StarDist-3D (first seed) and Cellpose 3D by 0.339 (0.214 to 0.464) and 0.357 (0.214 to 0.500).

*Block cross-validation.* The spheroid contains 457 annotated nucleus-cell pairs involving 395 of its 421 annotated cells. We formed four spatial folds (Table S7), each with 12 training, two validation and two test blocks, covering eight distinct test blocks. A pair is evaluated in a block when the centroids of both its nucleus and its cell lie in that block; the 23 pairs that straddle block borders are therefore not scored, which leaves 434 pairs over the four folds: fold 0 is the split of Table 3 (blocks 4 and 6, 56 pairs), and the other folds test on blocks 13 and 14 (51 pairs), 1 and 10 (138 pairs) and 5 and 9 (189 pairs). In each fold, CytoNucs and StarDist-3D were trained using the same synthetic pretraining and 30% synthetic crop protocol. StarDist-3D was additionally trained from scratch. All folds reused the synthetic volumes and pretrained checkpoints of the main split, whose donor cells were sampled from its 12 training blocks. These include the test blocks of F2 (1 and 10) and F3 (5 and 9) but not those of F1 (13 and 14, the validation blocks of the main split). Both methods received the same synthetic data, so the comparison within each fold is matched, but the synthetic-protocol values on F2 and F3 may be optimistic; we therefore treat F0 and F1 as the folds without donor overlap (mean linked JTPR 0.643 for CytoNucs and 0.525 for StarDist-3D) and F2 and F3 as exploratory. The StarDist-3D runs from scratch are not affected.

With the same synthetic training protocol, linked JTPR for CytoNucs and StarDist-3D was 0.679 and 0.500 on F0, 0.608 and 0.549 on F1, 0.435 and 0.384 on F2, and 0.550 and 0.344 on F3. On F3, the largest fold, the two methods recovered 104 and 65 of 189 reference pairs, respectively.

**Table S7.** Block-level cross-validation on one HeLa-MRC-5 spheroid. Each fold includes 12 training, two validation and two test blocks. Values are nuclear AP / whole-cell AP / linked JTPR from one run per method and fold. F0 corresponds to seed 0 of the main split in Table 3. The final row gives the unweighted mean across folds, including F2 and F3, whose test blocks were synthetic donors (Section S4.4).

| **Fold** | **Reference pairs** | **CytoNucs, synthetic pretraining + 30% synthetic crops** | **StarDist-3D, same synthetic protocol** | **StarDist-3D, from scratch** |
| --- | --- | --- | --- | --- |
| F0, main split | 56 | 0.316 / 0.240 / 0.679 | 0.177 / 0.123 / 0.500 | 0.106 / 0.070 / 0.339 |
| F1 | 51 | 0.336 / 0.274 / 0.608 | 0.217 / 0.147 / 0.549 | 0.207 / 0.097 / 0.471 |
| F2 | 138 | 0.219 / 0.139 / 0.435 | 0.169 / 0.062 / 0.384 | 0.119 / 0.054 / 0.275 |
| F3 | 189 | 0.272 / 0.190 / 0.550 | 0.185 / 0.082 / 0.344 | 0.118 / 0.038 / 0.228 |
| Mean across four folds | 434 total | 0.286 / 0.211 / 0.568 | 0.187 / 0.103 / 0.444 | 0.138 / 0.064 / 0.328 |

#### **S4.5 Pair precision and states of the annotated pairs**

Linked JTPR is the recall of the annotated pairs and does not penalise predicted links that join no annotated pair. Table S8 adds the pair precision, the share of the predicted links that join a matched child to its matched parent (joint true positives among all predicted links), and the F1 score of pair precision and JTPR, as means over three training seeds at the settings of Table S13. CytoNucs and InstanSeg are scored with their own links, the other methods with the overlap rule of Section 4.2. On TissueNet, CytoNucs predicts more links than the baselines, 139 117 on the test tiles against 125 343-130 498, so its pair precision is lower (0.855 against 0.877-0.895 on the test tiles and 0.840 against 0.865-0.886 on the additional evaluation tiles). On BBBC020 it predicts 138 links, fewer than InstanSeg (154) and more than the other baselines (106-120), and its pair precision (0.694) lies within their range (0.597-0.825). By F1 it is first on both HeLaCytoNuc tests, second on the TissueNet test tiles (0.871 against 0.875 for InstanSeg; Welch’s t-test, p = 0.17) and third on BBBC020 (0.792 against 0.857 for fine-tuned Cellpose and 0.803 for Cellpose-SAM; 104 pairs). On the additional TissueNet tiles, CytoNucs recovers more reference pairs than Cellpose-SAM (linked JTPR 0.855 vs 0.833), while Cellpose-SAM achieves the higher pair precision (0.882 vs 0.840) and pair F1 (0.857 vs 0.847). The ranks refer to the methods of Table S8, which does not include the pretrained models; pretrained Cellpose links the most pairs on BBBC020 (Table S13).

The centroid fallback of the overlap rule mostly adds wrong links: without it, the pair precision of most baselines rises, on HeLaCytoNuc by up to 0.091 for fine-tuned Cellpose (0.722 to 0.813), which then has a higher pair precision than CytoNucs on both HeLaCytoNuc tests (0.813 and 0.843, against 0.755 and 0.806) but a lower F1, while the JTPR of every baseline changes by at most 0.001; at the calibrated operating points of Table 2 the pair precision rises by 0.002-0.025 without the fallback (Section 4.5). At the original operating points, removing the fallback increased pair precision by 0.003-0.005 on TissueNet, 0.010-0.091 on HeLaCytoNuc and 0.025-0.053 on BBBC020. The highest pair F1 among these overlap-linked baselines was then 0.870 on the TissueNet test tiles, 0.740 and 0.816 on the manual and CellProfiler HeLaCytoNuc annotations (Cellpose-SAM), and 0.870 on BBBC020, compared with 0.871, 0.747, 0.822 and 0.792 for CytoNucs. On KiTS23 the linked JTPR of the baselines is the same without the fallback and with its radius measured in millimetres (78 mm at the spacing of 3 × 0.78 × 0.78 mm): 0.733 for nnU-Net, 0.140 for Cellpose 3D, 0.099 for Cellpose-SAM 3D and 0.000 for StarDist-3D, as the kidney label includes the masses, so that a predicted mass lies inside its predicted kidney. On the spheroid the test JTPR of StarDist-3D is also the same for each of its three training seeds without the fallback and with its radius measured in micrometres instead of voxels: the fallback adds one to five links per split, none of them a joint true positive.

Conversely, linking the masks of CytoNucs (three seeds) by the overlap rule with the fallback instead of its own links gives the same linked JTPR within 0.001 (0.740, 0.838, 0.887, 0.855 and 0.923 on the hand-drawn and CellProfiler HeLaCytoNuc tests, the TissueNet test and additional evaluation tiles and BBBC020, against 0.739, 0.838, 0.887, 0.855 and 0.923) and a pair precision lower by 0.006-0.011 (0.745, 0.800, 0.847, 0.829 and 0.686, against 0.755, 0.806, 0.855, 0.840 and 0.694), because the fallback, which makes 0.4-1.4% of these links on HeLaCytoNuc and TissueNet and 0.7-2.1% on BBBC020, adds links for nuclei that overlap no predicted cell by more than 1% of their area.

**Table S8.** Predicted links and pair precision at IoU 0.5, mean over three training seeds, at the settings of Table S13: mean number of predicted child-parent links, pair recall (linked JTPR), pair precision (joint true positives over predicted links) and their F1 score; the last column gives the pair precision of the methods linked by overlap without the centroid fallback of Section 4.2 (-: scored with its own links). HeLaCytoNuc: cleaned split, corrected hand-drawn test and CellProfiler test masks. The SD over the seeds is at most 0.007 on TissueNet, 0.023 on HeLaCytoNuc and 0.070 on BBBC020. External HeLa Kyoto: the frozen HeLaCytoNuc models at the settings of their own code, mean over the three experts for each seed.

| **Dataset** | **Method** | **Predicted links** | **Pair recall (linked JTPR)** | **Pair precision** | **Pair F1** | **Pair precision without fallback** |
| --- | --- | --- | --- | --- | --- | --- |
| TissueNet | CytoNucs | 139 117 | 0.887 | 0.855 | 0.871 | - |
| TissueNet | StarDist, CytoNucs budget | 126 446 | 0.836 | 0.887 | 0.861 | 0.890 |
| TissueNet | StarDist, default recipe | 125 343 | 0.820 | 0.877 | 0.847 | 0.880 |
| TissueNet | HydraStarDist | 125 814 | 0.840 | 0.895 | 0.867 | 0.898 |
| TissueNet | Cellpose 3, fine-tuned | 126 132 | 0.836 | 0.889 | 0.861 | 0.894 |
| TissueNet | InstanSeg | 130 498 | 0.863 | 0.887 | 0.875 | - |
| TissueNet | Cellpose-SAM, fine-tuned | 130 027 | 0.853 | 0.880 | 0.866 | 0.885 |
| TissueNet, additional evaluation tiles | CytoNucs | 254 169 | 0.855 | 0.840 | 0.847 | - |
| TissueNet, additional evaluation tiles | StarDist, CytoNucs budget | 229 145 | 0.804 | 0.875 | 0.838 | 0.878 |
| TissueNet, additional evaluation tiles | StarDist, default recipe | 227 907 | 0.790 | 0.865 | 0.826 | 0.869 |
| TissueNet, additional evaluation tiles | HydraStarDist | 226 886 | 0.805 | 0.886 | 0.844 | 0.888 |
| TissueNet, additional evaluation tiles | Cellpose 3, fine-tuned | 226 656 | 0.799 | 0.880 | 0.837 | 0.886 |
| TissueNet, additional evaluation tiles | InstanSeg | 229 842 | 0.811 | 0.881 | 0.845 | - |
| TissueNet, additional evaluation tiles | Cellpose-SAM, fine-tuned | 235 929 | 0.833 | 0.882 | 0.857 | 0.887 |
| HeLaCytoNuc | CytoNucs | 18 305 | 0.739 | 0.755 | 0.747 | - |
| HeLaCytoNuc | StarDist, CytoNucs budget | 18 115 | 0.696 | 0.718 | 0.707 | 0.748 |
| HeLaCytoNuc | StarDist, default recipe | 18 210 | 0.695 | 0.714 | 0.704 | 0.746 |
| HeLaCytoNuc | HydraStarDist | 18 368 | 0.702 | 0.715 | 0.709 | 0.758 |
| HeLaCytoNuc | HydraStarDist+WBR | 18 351 | 0.716 | 0.730 | 0.723 | 0.741 |
| HeLaCytoNuc | Cellpose 3, fine-tuned | 17 535 | 0.677 | 0.722 | 0.699 | 0.813 |
| HeLaCytoNuc | InstanSeg | 18 600 | 0.716 | 0.720 | 0.718 | - |
| HeLaCytoNuc | Cellpose-SAM, fine-tuned | 17 754 | 0.693 | 0.730 | 0.711 | 0.794 |
| HeLaCytoNuc, CellProfiler masks | CytoNucs | 16 789 | 0.838 | 0.806 | 0.822 | - |
| HeLaCytoNuc, CellProfiler masks | StarDist, CytoNucs budget | 16 526 | 0.764 | 0.746 | 0.755 | 0.768 |
| HeLaCytoNuc, CellProfiler masks | StarDist, default recipe | 16 654 | 0.757 | 0.734 | 0.745 | 0.760 |
| HeLaCytoNuc, CellProfiler masks | HydraStarDist | 16 733 | 0.773 | 0.747 | 0.760 | 0.785 |
| HeLaCytoNuc, CellProfiler masks | HydraStarDist+WBR | 16 719 | 0.783 | 0.756 | 0.769 | 0.766 |
| HeLaCytoNuc, CellProfiler masks | Cellpose 3, fine-tuned | 16 221 | 0.780 | 0.777 | 0.778 | 0.843 |
| HeLaCytoNuc, CellProfiler masks | InstanSeg | 17 022 | 0.806 | 0.765 | 0.785 | - |
| HeLaCytoNuc, CellProfiler masks | Cellpose-SAM, fine-tuned | 16 180 | 0.789 | 0.788 | 0.789 | 0.844 |
| BBBC020 | CytoNucs | 138 | 0.923 | 0.694 | 0.792 | - |
| BBBC020 | StarDist, CytoNucs budget | 106 | 0.667 | 0.657 | 0.661 | 0.710 |
| BBBC020 | StarDist, default recipe | 120 | 0.792 | 0.689 | 0.735 | 0.723 |
| BBBC020 | HydraStarDist | 115 | 0.747 | 0.678 | 0.710 | 0.711 |
| BBBC020 | Cellpose 3, fine-tuned | 112 | 0.891 | 0.825 | 0.857 | 0.850 |
| BBBC020 | InstanSeg | 154 | 0.881 | 0.597 | 0.712 | - |
| BBBC020 | Cellpose-SAM, fine-tuned | 109 | 0.821 | 0.785 | 0.803 | 0.821 |
| External HeLa Kyoto | CytoNucs | 204 | 0.846 | 0.887 | 0.866 | - |
| External HeLa Kyoto | StarDist, CytoNucs budget | 178 | 0.737 | 0.883 | 0.803 | 0.883 |
| External HeLa Kyoto | StarDist, default recipe | 176 | 0.680 | 0.826 | 0.745 | 0.826 |
| External HeLa Kyoto | HydraStarDist | 186 | 0.784 | 0.901 | 0.838 | 0.901 |
| External HeLa Kyoto | HydraStarDist+WBR | 194 | 0.808 | 0.887 | 0.846 | 0.887 |
| External HeLa Kyoto | Cellpose 3, fine-tuned | 164 | 0.662 | 0.859 | 0.748 | 0.859 |
| External HeLa Kyoto | InstanSeg | 184 | 0.696 | 0.810 | 0.748 | - |
| External HeLa Kyoto | Cellpose-SAM, fine-tuned | 184 | 0.755 | 0.877 | 0.812 | 0.877 |

Table S9 assigns each annotated pair to one of five states: linked (a joint true positive), both objects matched with a wrong or missing link, only the child matched, only the parent matched, and neither matched; Table 9 of the main text merges the last two. Wrong or missing links are rare for every method, at most 0.017 of the pairs on TissueNet, 0.010 on HeLaCytoNuc and 0.038 on BBBC020, where they are 4 of the 104 pairs for CytoNucs. On TissueNet, neither object was matched in 1.8% of test pairs for CytoNucs and 3.5-6.6% for the baselines. On the additional evaluation tiles, the corresponding values were 3.4% and 4.7-8.3%. Pairs with only the parent matched were also less frequent for CytoNucs on both sets (Table S9). On both HeLaCytoNuc annotations, the most frequent failure was a matched nucleus with an unmatched cell. This occurred in 15.2% of reference pairs on the hand-drawn masks and 12.3% on the CellProfiler masks for CytoNucs, compared with 16.9-18.9% and 14.6-19.3% for the baselines.

**Table S9.** States of the annotated child-parent pairs at IoU 0.5, mean over three training seeds, at the settings of Table S13, as shares of the annotated pairs (each row sums to one up to rounding): linked (joint true positive), both objects matched with a wrong or missing link, only the child matched, only the parent matched, neither matched. Links as in Table S8. The SD over the seeds is at most 0.007 on TissueNet, 0.023 on HeLaCytoNuc and 0.070 on BBBC020. External HeLa Kyoto: the frozen HeLaCytoNuc models at the settings of their own code, mean over the three experts for each seed.

| **Dataset** | **Method** | **Linked** | **Both matched, wrong or missing link** | **Only child matched** | **Only parent matched** | **Neither matched** |
| --- | --- | --- | --- | --- | --- | --- |
| TissueNet | CytoNucs | 0.887 | 0.017 | 0.038 | 0.040 | 0.018 |
| TissueNet | StarDist, CytoNucs budget | 0.836 | 0.012 | 0.036 | 0.057 | 0.059 |
| TissueNet | StarDist, default recipe | 0.820 | 0.009 | 0.044 | 0.061 | 0.066 |
| TissueNet | HydraStarDist | 0.840 | 0.013 | 0.034 | 0.056 | 0.058 |
| TissueNet | Cellpose 3, fine-tuned | 0.836 | 0.007 | 0.046 | 0.063 | 0.048 |
| TissueNet | InstanSeg | 0.863 | 0.014 | 0.037 | 0.052 | 0.035 |
| TissueNet | Cellpose-SAM, fine-tuned | 0.853 | 0.010 | 0.042 | 0.058 | 0.037 |
| TissueNet, additional evaluation tiles | CytoNucs | 0.855 | 0.015 | 0.047 | 0.049 | 0.034 |
| TissueNet, additional evaluation tiles | StarDist, CytoNucs budget | 0.804 | 0.009 | 0.046 | 0.066 | 0.075 |
| TissueNet, additional evaluation tiles | StarDist, default recipe | 0.790 | 0.008 | 0.050 | 0.069 | 0.083 |
| TissueNet, additional evaluation tiles | HydraStarDist | 0.805 | 0.010 | 0.041 | 0.068 | 0.076 |
| TissueNet, additional evaluation tiles | Cellpose 3, fine-tuned | 0.799 | 0.006 | 0.054 | 0.069 | 0.072 |
| TissueNet, additional evaluation tiles | InstanSeg | 0.811 | 0.010 | 0.041 | 0.060 | 0.078 |
| TissueNet, additional evaluation tiles | Cellpose-SAM, fine-tuned | 0.833 | 0.009 | 0.045 | 0.066 | 0.047 |
| HeLaCytoNuc | CytoNucs | 0.739 | 0.009 | 0.152 | 0.039 | 0.060 |
| HeLaCytoNuc | StarDist, CytoNucs budget | 0.696 | 0.006 | 0.182 | 0.056 | 0.060 |
| HeLaCytoNuc | StarDist, default recipe | 0.695 | 0.006 | 0.189 | 0.050 | 0.060 |
| HeLaCytoNuc | HydraStarDist | 0.702 | 0.006 | 0.185 | 0.045 | 0.061 |
| HeLaCytoNuc | HydraStarDist+WBR | 0.716 | 0.006 | 0.169 | 0.048 | 0.061 |
| HeLaCytoNuc | Cellpose 3, fine-tuned | 0.677 | 0.008 | 0.187 | 0.048 | 0.080 |
| HeLaCytoNuc | InstanSeg | 0.716 | 0.010 | 0.176 | 0.043 | 0.055 |
| HeLaCytoNuc | Cellpose-SAM, fine-tuned | 0.693 | 0.008 | 0.175 | 0.055 | 0.069 |
| HeLaCytoNuc, CellProfiler masks | CytoNucs | 0.838 | 0.005 | 0.123 | 0.014 | 0.020 |
| HeLaCytoNuc, CellProfiler masks | StarDist, CytoNucs budget | 0.764 | 0.003 | 0.184 | 0.023 | 0.026 |
| HeLaCytoNuc, CellProfiler masks | StarDist, default recipe | 0.757 | 0.003 | 0.193 | 0.019 | 0.028 |
| HeLaCytoNuc, CellProfiler masks | HydraStarDist | 0.773 | 0.004 | 0.178 | 0.018 | 0.027 |
| HeLaCytoNuc, CellProfiler masks | HydraStarDist+WBR | 0.783 | 0.003 | 0.165 | 0.019 | 0.030 |
| HeLaCytoNuc, CellProfiler masks | Cellpose 3, fine-tuned | 0.780 | 0.006 | 0.157 | 0.025 | 0.032 |
| HeLaCytoNuc, CellProfiler masks | InstanSeg | 0.806 | 0.007 | 0.147 | 0.016 | 0.024 |
| HeLaCytoNuc, CellProfiler masks | Cellpose-SAM, fine-tuned | 0.789 | 0.006 | 0.146 | 0.028 | 0.032 |
| BBBC020 | CytoNucs | 0.923 | 0.038 | 0.038 | 0.000 | 0.000 |
| BBBC020 | StarDist, CytoNucs budget | 0.667 | 0.006 | 0.321 | 0.003 | 0.003 |
| BBBC020 | StarDist, default recipe | 0.792 | 0.006 | 0.179 | 0.016 | 0.006 |
| BBBC020 | HydraStarDist | 0.747 | 0.000 | 0.234 | 0.010 | 0.010 |
| BBBC020 | Cellpose 3, fine-tuned | 0.891 | 0.019 | 0.090 | 0.000 | 0.000 |
| BBBC020 | InstanSeg | 0.881 | 0.022 | 0.093 | 0.003 | 0.000 |
| BBBC020 | Cellpose-SAM, fine-tuned | 0.821 | 0.013 | 0.144 | 0.022 | 0.000 |
| External HeLa Kyoto | CytoNucs | 0.846 | 0.007 | 0.052 | 0.050 | 0.046 |
| External HeLa Kyoto | StarDist, CytoNucs budget | 0.737 | 0.003 | 0.080 | 0.114 | 0.066 |
| External HeLa Kyoto | StarDist, default recipe | 0.680 | 0.003 | 0.134 | 0.090 | 0.093 |
| External HeLa Kyoto | HydraStarDist | 0.784 | 0.007 | 0.093 | 0.062 | 0.055 |
| External HeLa Kyoto | HydraStarDist+WBR | 0.808 | 0.007 | 0.066 | 0.068 | 0.051 |
| External HeLa Kyoto | Cellpose 3, fine-tuned | 0.662 | 0.003 | 0.098 | 0.129 | 0.108 |
| External HeLa Kyoto | InstanSeg | 0.696 | 0.009 | 0.096 | 0.115 | 0.083 |
| External HeLa Kyoto | Cellpose-SAM, fine-tuned | 0.755 | 0.007 | 0.130 | 0.052 | 0.056 |

#### **S4.6 Cells by number of nuclei and derived readouts**

Table S10 groups the annotated cells of the hand-drawn HeLaCytoNuc test by the number of annotated nuclei they contain and lists two readouts that need both levels and the links: the number of nuclei per cell and the ratio of nuclear to whole-cell area (the nuclear area over the cell area, not over the cytoplasm; the nuclear area is the sum of the full areas of all nuclei linked to the cell, including any part outside the cell outline, in the prediction and in the reference alike). A readout is available for an annotated cell with at least one annotated nucleus when the cell is matched at IoU 0.5 and at least one predicted nucleus is linked to it. Most cells hold one nucleus (16 958 cells); of these, CytoNucs matches 0.834, more than every baseline at their own settings (0.774-0.824), whereas at the operating points of Table 2 InstanSeg, HydraStarDist and Cellpose-SAM match slightly more (0.840, 0.836 and 0.835); CytoNucs leaves fewer unmatched predicted cells lying mostly inside them than the StarDist-based baselines and InstanSeg (0.075 per cell, against 0.114-0.152), though more than fine-tuned Cellpose and Cellpose-SAM (0.044 and 0.055), and its MAE in the number of nuclei linked to a matched one-nucleus cell is 0.010, close to that of InstanSeg (0.009). At their original settings, all methods matched at most 39.2% of the 716 multinucleated cells. At the common calibration objective, fine-tuned Cellpose matched 42.9% and CytoNucs matched 38.7%. In the first training run of each method, each annotated multinucleated cell contained an average of 1.0-1.9 unmatched predicted cells (1.50 for CytoNucs). At the baselines’ original settings, CytoNucs provided measurements for 81.6% of eligible cells, compared with 74.2-79.0% for the baselines. On the cells measured by each method, CytoNucs had the lowest MAE in nuclear-to-cell area ratio (0.035 versus 0.037-0.058). InstanSeg had the lowest MAE in nuclei per cell (0.018 versus 0.029 for both CytoNucs and HydraStarDist+WBR). Because each method is scored on the cells it measures, the errors are also compared on the cells that both CytoNucs and a baseline measure, each seed of a baseline against the same seed of CytoNucs (12 754-13 328 cells per comparison, means over the three seeds). There the area-ratio error of CytoNucs is 0.031-0.033, against 0.044-0.055 for the StarDist-based baselines and fine-tuned Cellpose, and 0.033 against 0.034 for InstanSeg. In the number of nuclei per cell, CytoNucs has the lower error against the five other baselines (0.020-0.023 against 0.027-0.113) and the higher error against InstanSeg (0.022 against 0.016), which is exact on the common cells with one nucleus and has an error of 1.09 on those with several (CytoNucs 0.008 and 1.02). On the 166-202 common cells with several nuclei every method misses about one nucleus per cell (errors of 0.95-1.09), and the area-ratio error of CytoNucs is lower than that of every baseline (0.036-0.043 against 0.048-0.065) except InstanSeg (0.040 against 0.040). Resampling whole images (10 000 resamples, seeds averaged), at the settings of Table S13 the area-ratio error of CytoNucs on the common cells of the hand-drawn test is lower than that of every baseline, by 0.011-0.022 against the StarDist-based baselines and fine-tuned Cellpose and by 0.0013 (95% interval 0.0008 to 0.0017) against InstanSeg; its error of the number of nuclei per cell is lower by 0.007-0.089 against every baseline except InstanSeg, against which it is higher by 0.0067 (0.0053 to 0.0081), and on the cells with several nuclei it is higher than that of StarDist and HydraStarDist (by 0.04-0.07) and lower than that of InstanSeg (by 0.071, 0.040 to 0.104). At the operating points of Table 2, its area-ratio error on these common cells is lower by 0.018 and 0.009 than that of StarDist and HydraStarDist, by 0.0024 (0.0012 to 0.0040) than that of fine-tuned Cellpose and by 0.0009 (0.0005 to 0.0013) than that of InstanSeg (Section 4.10). The CellProfiler test masks contain only cells with one nucleus and give the same order; on them, CytoNucs matches 0.857 of the cells (0.779-0.829 for the baselines) and again gives the most readouts (0.857) with the lowest area-ratio error (0.033, against 0.035-0.052). On BBBC020 (100 cells with a nucleus), CytoNucs gives the most readouts (0.960, against 0.693-0.927); InstanSeg has the lowest error of the number of nuclei per cell (0.025, against 0.045 for CytoNucs), and InstanSeg and fine-tuned Cellpose the lowest area-ratio error (0.029, against 0.035). Over the four BBBC020 images, the bootstrap intervals of the nucleus-count difference exclude zero against the StarDist-based baselines and fine-tuned Cellpose, while those of the area-ratio difference include zero except against fine-tuned Cellpose, whose error is lower by 0.004 (0.001 to 0.007). On the 69-92 BBBC020 cells that CytoNucs and a baseline both measure, CytoNucs has the lower error of the number of nuclei per cell against every baseline except InstanSeg (0.029 against 0.026), a lower area-ratio error than the StarDist-based baselines (0.029-0.031 against 0.037-0.040) and a slightly higher one than fine-tuned Cellpose and InstanSeg (0.031-0.033 against 0.029). Cellpose-SAM gives fewer readouts than CytoNucs on all three test sets (0.760-0.853 at its own settings and 0.793-0.863 at the operating points of Table 2, against 0.816-0.960). On the cells that CytoNucs and Cellpose-SAM both measure at the operating points of Table 2, the error of CytoNucs is lower in the number of nuclei per cell on HeLaCytoNuc (by 0.0027, 95% interval 0.0011 to 0.0044, and by 0.0050, 0.0034 to 0.0066, on the CellProfiler masks) and on BBBC020 (by 0.039, 0.005 to 0.079), and lower in the area ratio on HeLaCytoNuc (by 0.0008, 0.0001 to 0.0013, and by 0.0015, 0.0011 to 0.0020), while on BBBC020 the interval of the area-ratio difference includes zero; on the 222 common HeLaCytoNuc cells with several nuclei, the difference in the number of nuclei includes zero (+0.013, -0.015 to +0.045).

**Table S10.** Annotated cells of the hand-drawn HeLaCytoNuc test grouped by their annotated nuclei (one: 16 958 cells; several: 716; none: 2665), mean over three training seeds, at the settings of Table S13 and, in the last five rows, with the baselines at the operating points of Table 2 (CytoNucs is the same at both): cell recall at IoU 0.5 per group; unmatched predicted cells lying mostly inside an annotated one-nucleus cell, per cell; and, for the 17 674 cells with at least one annotated nucleus, the share with a readout and the MAE of the number of linked nuclei per cell and of the nuclear to cell area ratio. CytoNucs with its own links. The SD over the seeds is at most 0.050.

| **Method** | **Cell recall, one nucleus** | **Cell recall, several nuclei** | **Cell recall, no nucleus** | **Extra cells per one-nucleus cell** | **Cells with a readout** | **Nuclei per cell, MAE** | **Area ratio, MAE** |
| --- | --- | --- | --- | --- | --- | --- | --- |
| CytoNucs | 0.834 | 0.387 | 0.017 | 0.075 | 0.816 | 0.029 | 0.035 |
| StarDist, CytoNucs budget | 0.811 | 0.279 | 0.056 | 0.123 | 0.765 | 0.050 | 0.058 |
| StarDist, default recipe | 0.802 | 0.288 | 0.049 | 0.118 | 0.766 | 0.058 | 0.055 |
| HydraStarDist | 0.807 | 0.283 | 0.047 | 0.114 | 0.771 | 0.063 | 0.051 |
| HydraStarDist+WBR | 0.824 | 0.288 | 0.033 | 0.115 | 0.788 | 0.029 | 0.047 |
| Cellpose 3, fine-tuned | 0.774 | 0.377 | 0.020 | 0.044 | 0.742 | 0.123 | 0.051 |
| InstanSeg | 0.817 | 0.344 | 0.057 | 0.152 | 0.790 | 0.018 | 0.037 |
| Cellpose-SAM, fine-tuned | 0.798 | 0.392 | 0.020 | 0.055 | 0.760 | 0.090 | 0.043 |
| StarDist, CytoNucs budget, Table 2 point | 0.829 | 0.301 | 0.070 | 0.152 | 0.796 | 0.036 | 0.054 |
| HydraStarDist, Table 2 point | 0.836 | 0.303 | 0.066 | 0.148 | 0.803 | 0.033 | 0.046 |
| Cellpose 3, fine-tuned, Table 2 point | 0.821 | 0.429 | 0.028 | 0.082 | 0.786 | 0.043 | 0.038 |
| InstanSeg, Table 2 point | 0.840 | 0.383 | 0.067 | 0.143 | 0.815 | 0.020 | 0.037 |
| Cellpose-SAM, fine-tuned, Table 2 point | 0.835 | 0.418 | 0.033 | 0.096 | 0.793 | 0.032 | 0.036 |

#### **S4.7 Renal masses by size**

On KiTS23, for CytoNucs and nnU-Net every lost pair is an unmatched mass: whenever a mass is matched, its kidney is matched and linked as well (Table 9). Cellpose 3D and StarDist-3D leave almost all masses unmatched (85.6% and 99.6% of the pairs). The unmatched masses are mostly small (Table S11): of the 201 masses with a volume-equivalent diameter of at most 4 cm, CytoNucs matches 56% and nnU-Net 68%; of the 31 masses of 4-7 cm, 87% and 97%; and both match all 11 larger masses. Most of the gap to nnU-Net arises in the smallest size group, which contains 83% of the test masses; in the middle group CytoNucs matches 27 and nnU-Net 30 of the 31 masses. Both methods miss cysts more often than tumours: CytoNucs matches 53% of the 150 cysts and 76% of the 93 tumours, nnU-Net 65% and 87%, so the gap is similar for both types. CytoNucs also predicts more false masses, 2.58 per patient against 1.57 for nnU-Net; ranked by its semantic score, it matches 52% of the masses at one false mass per patient and 61% at two.

**Table S11.** KiTS23 test masses grouped by volume-equivalent spherical diameter: number of annotated masses and fraction matched at IoU 0.5. Both Cellpose models keep only masses inside a predicted kidney, as in Table 4.

| **Volume-equivalent diameter** | **Annotated masses** | **CytoNucs** | **nnU-Net** | **Cellpose 3D** | **Cellpose-SAM 3D** |
| --- | --- | --- | --- | --- | --- |
| ≤ 4 cm | 201 | 0.562 | 0.682 | 0.075 | 0.025 |
| 4-7 cm | 31 | 0.871 | 0.968 | 0.548 | 0.387 |
| > 7 cm | 11 | 1.000 | 1.000 | 0.273 | 0.727 |
| all | 243 | 0.621 | 0.733 | 0.144 | 0.103 |

#### **S4.8 Uncertainty over the test images**

Welch’s t-tests over three training seeds (Section S4.4) describe the variability of training on a fixed test set. Table S12 combines this with the uncertainty of the test sample in a hierarchical bootstrap (10 000 resamples). Each iteration draws the test images (on TissueNet its 19 experiments, as the tiles of one experiment share imaging conditions) and, for every method, its training seeds with replacement, independently for the baselines and paired with the seeds of F for the ablations; for each drawn seed it then sums the true positives, false positives, false negatives and joint true positives of the drawn images, recomputes the pooled AP (Equation 6) and JTPR (Equation 7), and averages them over the drawn seeds, so that the point estimates are the seed means of Table 2. On BBBC020, with four test images, CytoNucs recovers 23-24 of 25, 21-22 of 23, 20 of 20 and 30-31 of 36 annotated pairs per image over the three seeds, against at most 23, 22, 20 and 30 for the baselines at the operating points of Table 2; on the two test blocks of the spheroid it recovers 6 of 7 and 32 of 49 pairs (first seed of the synthetically pretrained model in Table 3).

**Table S12.** Paired differences at the operating points of Table 2 (baselines calibrated for the objective of CytoNucs) and for the ablations of Table 7: difference of the seed means, CytoNucs or F minus the other method, with the 95% interval of a hierarchical bootstrap over test images (TissueNet: its 19 experiments) and training seeds (10 000 resamples; Section S4.8). Seeds: training seeds per method; with one seed, the first. The comparisons after the extended calibration search resample the test images only and are given in Section S4.10.

| **Data** | **Comparison** | **Seeds** | **AP nuc** | **AP cell** | **Linked JTPR** |
| --- | --- | --- | --- | --- | --- |
| HeLaCytoNuc, hand-drawn | CytoNucs minus StarDist, CytoNucs budget | 3 | +0.014 [+0.007, +0.019] | +0.070 [+0.052, +0.095] | +0.018 [+0.008, +0.028] |
| HeLaCytoNuc, hand-drawn | CytoNucs minus HydraStarDist | 3 | +0.010 [+0.002, +0.017] | +0.055 [+0.048, +0.063] | +0.011 [+0.002, +0.020] |
| HeLaCytoNuc, hand-drawn | CytoNucs minus Cellpose 3, fine-tuned | 3 | +0.012 [-0.004, +0.032] | +0.005 [+0.002, +0.008] | +0.026 [+0.020, +0.033] |
| HeLaCytoNuc, hand-drawn | CytoNucs minus InstanSeg | 3 | -0.002 [-0.010, +0.005] | +0.034 [+0.029, +0.039] | +0.004 [-0.004, +0.011] |
| HeLaCytoNuc, hand-drawn | CytoNucs minus Cellpose-SAM, fine-tuned | 3 | +0.013 [-0.005, +0.040] | +0.019 [+0.016, +0.023] | +0.020 [+0.012, +0.028] |
| HeLaCytoNuc, hand-drawn | F minus F without mask refinement | 3 | +0.025 [+0.018, +0.033] | +0.032 [+0.026, +0.038] | 0.000 [-0.005, +0.006] |
| HeLaCytoNuc, hand-drawn | F minus F, one prompt per crop (K = 1) | 3 | -0.003 [-0.010, +0.002] | 0.000 [-0.001, +0.002] | +0.002 [-0.002, +0.006] |
| HeLaCytoNuc, hand-drawn | F minus F without nesting losses | 3 | -0.001 [-0.008, +0.004] | -0.001 [-0.003, +0.001] | -0.001 [-0.004, +0.002] |
| HeLaCytoNuc, hand-drawn | F minus F, parents only from their own proposals, settings of F | 3 | 0.000 [0.000, 0.000] | -0.001 [-0.002, +0.001] | +0.015 [+0.011, +0.020] |
| HeLaCytoNuc, hand-drawn | F minus F, parents only from nucleus prompts, settings of F | 3 | 0.000 [0.000, 0.000] | +0.001 [-0.001, +0.002] | +0.002 [0.000, +0.004] |
| HeLaCytoNuc, hand-drawn | F minus separate networks, recalibrated without the nesting filters | 3 | -0.005 [-0.011, +0.001] | +0.017 [+0.014, +0.020] | +0.003 [-0.001, +0.009] |
| HeLaCytoNuc, CellProfiler masks | CytoNucs minus StarDist, CytoNucs budget | 3 | +0.031 [+0.027, +0.036] | +0.157 [+0.131, +0.198] | +0.054 [+0.040, +0.074] |
| HeLaCytoNuc, CellProfiler masks | CytoNucs minus HydraStarDist | 3 | +0.056 [+0.050, +0.062] | +0.132 [+0.122, +0.141] | +0.040 [+0.034, +0.046] |
| HeLaCytoNuc, CellProfiler masks | CytoNucs minus Cellpose 3, fine-tuned | 3 | +0.023 [+0.015, +0.033] | +0.004 [+0.001, +0.008] | +0.023 [+0.019, +0.028] |
| HeLaCytoNuc, CellProfiler masks | CytoNucs minus InstanSeg | 3 | +0.017 [+0.011, +0.023] | +0.055 [+0.050, +0.060] | +0.014 [+0.010, +0.019] |
| HeLaCytoNuc, CellProfiler masks | CytoNucs minus Cellpose-SAM, fine-tuned | 3 | +0.032 [+0.023, +0.044] | +0.013 [+0.009, +0.017] | +0.020 [+0.015, +0.025] |
| HeLaCytoNuc, CellProfiler masks | F minus F without mask refinement | 3 | +0.054 [+0.047, +0.061] | +0.091 [+0.085, +0.099] | +0.017 [+0.013, +0.023] |
| HeLaCytoNuc, CellProfiler masks | F minus F, one prompt per crop (K = 1) | 3 | -0.001 [-0.003, +0.001] | -0.001 [-0.002, +0.001] | +0.002 [-0.001, +0.004] |
| HeLaCytoNuc, CellProfiler masks | F minus F without nesting losses | 3 | -0.002 [-0.004, 0.000] | 0.000 [-0.001, +0.002] | 0.000 [-0.002, +0.002] |
| HeLaCytoNuc, CellProfiler masks | F minus F, parents only from their own proposals, settings of F | 1 | 0.000 [0.000, 0.000] | +0.001 [-0.001, +0.002] | +0.018 [+0.015, +0.020] |
| HeLaCytoNuc, CellProfiler masks | F minus F, parents only from nucleus prompts, settings of F | 3 | 0.000 [0.000, 0.000] | 0.000 [-0.001, +0.002] | +0.001 [-0.001, +0.003] |
| HeLaCytoNuc, CellProfiler masks | F minus separate networks, recalibrated without the nesting filters | 3 | -0.008 [-0.011, -0.006] | +0.032 [+0.028, +0.036] | +0.001 [-0.001, +0.004] |
| TissueNet, by experiment | CytoNucs minus StarDist, CytoNucs budget | 3 | +0.020 [+0.014, +0.026] | +0.024 [+0.014, +0.033] | +0.021 [+0.017, +0.024] |
| TissueNet, by experiment | CytoNucs minus HydraStarDist | 3 | +0.009 [+0.004, +0.015] | +0.014 [+0.004, +0.024] | +0.018 [+0.013, +0.021] |
| TissueNet, by experiment | CytoNucs minus Cellpose 3, fine-tuned | 3 | +0.043 [+0.025, +0.059] | +0.032 [+0.017, +0.053] | +0.040 [+0.029, +0.054] |
| TissueNet, by experiment | CytoNucs minus InstanSeg | 3 | +0.012 [-0.004, +0.031] | +0.034 [+0.019, +0.057] | +0.015 [+0.006, +0.033] |
| TissueNet, by experiment | CytoNucs minus Cellpose-SAM, fine-tuned | 3 | +0.056 [+0.044, +0.065] | +0.023 [+0.009, +0.036] | +0.025 [+0.019, +0.030] |
| TissueNet, by experiment | F minus F without nesting losses | 1 | +0.003 [+0.001, +0.004] | +0.006 [+0.004, +0.008] | 0.000 [-0.002, +0.001] |
| TissueNet, by experiment | F minus separate networks, recalibrated without the nesting filters | 3 | -0.005 [-0.012, +0.002] | -0.003 [-0.009, +0.004] | +0.003 [+0.001, +0.005] |
| TissueNet additional tiles, by experiment | F minus F without nesting losses | 1 | -0.001 [-0.005, +0.004] | +0.002 [-0.003, +0.005] | -0.002 [-0.006, 0.000] |
| TissueNet additional tiles, by experiment | F minus separate networks, recalibrated without the nesting filters | 3 | +0.002 [-0.003, +0.008] | -0.003 [-0.011, +0.005] | +0.005 [+0.001, +0.008] |
| BBBC020 | CytoNucs minus StarDist, CytoNucs budget | 3 | +0.001 [-0.030, +0.036] | +0.166 [+0.102, +0.245] | +0.096 [+0.056, +0.136] |
| BBBC020 | CytoNucs minus HydraStarDist | 3 | -0.001 [-0.034, +0.019] | +0.232 [+0.180, +0.300] | +0.061 [+0.012, +0.111] |
| BBBC020 | CytoNucs minus Cellpose 3, fine-tuned | 3 | -0.044 [-0.075, +0.002] | -0.094 [-0.152, -0.059] | +0.032 [+0.008, +0.058] |
| BBBC020 | CytoNucs minus InstanSeg | 3 | +0.041 [+0.013, +0.072] | +0.144 [+0.100, +0.196] | +0.038 [+0.012, +0.069] |
| BBBC020 | CytoNucs minus Cellpose-SAM, fine-tuned | 3 | -0.065 [-0.090, -0.017] | -0.034 [-0.078, +0.001] | +0.093 [+0.044, +0.155] |

#### **S4.9 Results at the settings of each method’s own code**

Table S13 reports AP and linked JTPR at the original settings, including additional baselines and TissueNet evaluation tiles. Results on the HeLaCytoNuc CellProfiler annotations are given in Table 2. On TissueNet, CytoNucs links the most annotated pairs, 0.887 ± 0.002 over three training seeds, and has the highest mean AP on both levels (0.648 and 0.529). Its JTPR lead over the strongest baselines, 0.024 over InstanSeg and 0.047 over HydraStarDist, and its whole-cell AP lead over InstanSeg (0.029) are several times the spread over seeds (SD at most 0.005 in JTPR for every method; Welch’s t-test against InstanSeg, p = 0.007 and 0.006), whereas its AP lead over HydraStarDist (0.007 and 0.011) and its nuclear AP lead over InstanSeg (0.006; 0.648 against 0.642 ± 0.010, p = 0.42) are of the size of that spread. CytoNucs also achieved the highest mean linked JTPR on the 2862 additional evaluation tiles (0.855), followed by Cellpose-SAM (0.833). CytoNucs also ranked first when the 19 TissueNet experiments were weighted equally: CytoNucs leads the macro mean JTPR by 0.032 on the test tiles (over InstanSeg) and 0.022 on the additional evaluation tiles (over Cellpose-SAM) and is first in 17 and 18 of the 19 experiments, while one experiment of four tiles fails for every method. On HeLaCytoNuc, CytoNucs links 0.023 more of the pairs than the best baselines, HydraStarDist+WBR and InstanSeg (0.739 ± 0.004 against 0.716 ± 0.002 and 0.716 ± 0.011); InstanSeg varies more over the training seeds, and three runs per method do not establish the lead over it (Welch’s t-test, p = 0.059; Section S4.4). On the CellProfiler test masks, CytoNucs links 0.032 more of the pairs than InstanSeg (0.838 against 0.806 ± 0.012, p = 0.043) and has the highest nuclear AP (0.695 ± 0.002). On the hand-drawn test its whole-cell AP is 0.050 above that of HydraStarDist and 0.039 above that of InstanSeg (p < 0.001) and 0.008 below that of fine-tuned Cellpose, and on nuclei the methods differ little (AP 0.473-0.494). The pretrained InstanSeg model, applied without training on these datasets, links far fewer pairs (0.732 on TissueNet, which is part of its training data, 0.324 on HeLaCytoNuc and 0.365 on BBBC020). CytoNucs varies little over the training seeds on all three datasets (SD at most 0.007 in AP and 0.010 in JTPR).

*BBBC020.* On the four test images (104 annotated pairs; one pair changes JTPR by about 0.01), CytoNucs links 0.923 ± 0.010 of the pairs over three training seeds (96 pairs on average), more than StarDist, HydraStarDist, InstanSeg, fine-tuned Cellpose and Cellpose-SAM (at most 0.891 ± 0.011) and one pair fewer than pretrained Cellpose (0.933), while fine-tuned Cellpose and Cellpose-SAM have the higher AP on both levels (0.577 and 0.561, and 0.598 and 0.507, against 0.533 and 0.467). Against HydraStarDist, CytoNucs links 0.176 more of the pairs at the same nuclear AP (0.533 against 0.534) and a whole-cell AP higher by 0.147; HydraStarDist and StarDist vary much more over the seeds in JTPR than CytoNucs (SD 0.058-0.070 against 0.010). With the fixed proposal thresholds instead of the calibrated ones, CytoNucs links as many pairs (0.926 ± 0.012), and the calibration on validation mainly removes the spread of its whole-cell AP over the seeds (SD 0.034 to 0.003; paired bootstrap in Section S4.4).

**Table S13.** Two-level segmentation on the 2D test sets with every method at the settings of its own code: nuclear and whole-cell AP and linked JTPR, mean ± SD over three training seeds; pretrained Cellpose and pretrained InstanSeg are not trained and have no spread. HeLaCytoNuc: cleaned split, corrected hand-drawn test. BBBC020: 104 test pairs; cytoplasm without an annotated nucleus is a region of unknown nuclear annotation. TissueNet, additional evaluation tiles: 2862 validation tiles not used for training, checkpoint selection or calibration, 2806 of them from experiments that also contribute selection tiles (Section 4.1). HydraStarDist+WBR is not listed for TissueNet, where its single run reached AP 0.010 and 0.100 and a linked JTPR of 0.021 (Section S3.1). CytoNucs: settings calibrated on validation for the balanced objective (Section 3.5), as in Table 2; other operating points in Section 4.5. AP as in Table 2. External HeLa Kyoto: the frozen HeLaCytoNuc models at the settings of their own code, mean over the three experts for each seed.

| **Dataset** | **Method** | **AP nuc** | **AP cell** | **Linked JTPR** |
| --- | --- | --- | --- | --- |
| TissueNet | CytoNucs | 0.648 ± 0.004 | 0.529 ± 0.007 | 0.887 ± 0.002 |
| TissueNet | StarDist, CytoNucs budget | 0.630 ± 0.002 | 0.509 ± 0.003 | 0.836 ± 0.003 |
| TissueNet | StarDist, default recipe | 0.585 ± 0.001 | 0.465 ± 0.003 | 0.820 ± 0.004 |
| TissueNet | HydraStarDist | 0.641 ± 0.001 | 0.518 ± 0.003 | 0.840 ± 0.001 |
| TissueNet | Cellpose 3, fine-tuned | 0.608 ± 0.000 | 0.501 ± 0.001 | 0.836 ± 0.001 |
| TissueNet | Cellpose 3, pretrained | 0.342 | 0.476 | 0.649 |
| TissueNet | InstanSeg | 0.642 ± 0.010 | 0.500 ± 0.007 | 0.863 ± 0.005 |
| TissueNet | InstanSeg, pretrained | 0.376 | 0.285 | 0.732 |
| TissueNet | Cellpose-SAM, fine-tuned | 0.597 ± 0.000 | 0.512 ± 0.001 | 0.853 ± 0.001 |
| TissueNet, additional evaluation tiles | CytoNucs | 0.579 ± 0.002 | 0.467 ± 0.007 | 0.855 ± 0.001 |
| TissueNet, additional evaluation tiles | StarDist, CytoNucs budget | 0.564 ± 0.001 | 0.448 ± 0.003 | 0.804 ± 0.001 |
| TissueNet, additional evaluation tiles | StarDist, default recipe | 0.534 ± 0.002 | 0.421 ± 0.004 | 0.790 ± 0.001 |
| TissueNet, additional evaluation tiles | HydraStarDist | 0.572 ± 0.001 | 0.459 ± 0.001 | 0.805 ± 0.003 |
| TissueNet, additional evaluation tiles | Cellpose 3, fine-tuned | 0.563 ± 0.001 | 0.463 ± 0.001 | 0.799 ± 0.000 |
| TissueNet, additional evaluation tiles | Cellpose 3, pretrained | 0.324 | 0.458 | 0.623 |
| TissueNet, additional evaluation tiles | InstanSeg | 0.574 ± 0.009 | 0.447 ± 0.006 | 0.811 ± 0.006 |
| TissueNet, additional evaluation tiles | InstanSeg, pretrained | 0.370 | 0.284 | 0.702 |
| TissueNet, additional evaluation tiles | Cellpose-SAM, fine-tuned | 0.575 ± 0.001 | 0.489 ± 0.000 | 0.833 ± 0.000 |
| HeLaCytoNuc | CytoNucs | 0.490 ± 0.005 | 0.325 ± 0.002 | 0.739 ± 0.004 |
| HeLaCytoNuc | StarDist, CytoNucs budget | 0.479 ± 0.002 | 0.260 ± 0.021 | 0.696 ± 0.013 |
| HeLaCytoNuc | StarDist, default recipe | 0.475 ± 0.003 | 0.253 ± 0.001 | 0.695 ± 0.006 |
| HeLaCytoNuc | HydraStarDist | 0.483 ± 0.003 | 0.275 ± 0.003 | 0.702 ± 0.010 |
| HeLaCytoNuc | HydraStarDist+WBR | 0.473 ± 0.003 | 0.267 ± 0.006 | 0.716 ± 0.002 |
| HeLaCytoNuc | Cellpose 3, fine-tuned | 0.479 ± 0.019 | 0.333 ± 0.001 | 0.677 ± 0.007 |
| HeLaCytoNuc | Cellpose 3, pretrained | 0.327 | 0.275 | 0.523 |
| HeLaCytoNuc | InstanSeg | 0.494 ± 0.007 | 0.286 ± 0.003 | 0.716 ± 0.011 |
| HeLaCytoNuc | InstanSeg, pretrained | 0.255 | 0.083 | 0.324 |
| HeLaCytoNuc | Cellpose-SAM, fine-tuned | 0.492 ± 0.001 | 0.318 ± 0.001 | 0.693 ± 0.002 |
| BBBC020 | CytoNucs | 0.533 ± 0.007 | 0.467 ± 0.003 | 0.923 ± 0.010 |
| BBBC020 | StarDist, CytoNucs budget | 0.532 ± 0.023 | 0.354 ± 0.025 | 0.667 ± 0.058 |
| BBBC020 | StarDist, default recipe | 0.557 ± 0.010 | 0.344 ± 0.021 | 0.792 ± 0.070 |
| BBBC020 | HydraStarDist | 0.534 ± 0.013 | 0.320 ± 0.016 | 0.747 ± 0.063 |
| BBBC020 | Cellpose 3, fine-tuned | 0.577 ± 0.001 | 0.561 ± 0.004 | 0.891 ± 0.011 |
| BBBC020 | Cellpose 3, pretrained | 0.473 | 0.410 | 0.933 |
| BBBC020 | InstanSeg | 0.497 ± 0.013 | 0.327 ± 0.016 | 0.881 ± 0.020 |
| BBBC020 | InstanSeg, pretrained | 0.199 | 0.093 | 0.365 |
| BBBC020 | Cellpose-SAM, fine-tuned | 0.598 ± 0.011 | 0.507 ± 0.005 | 0.821 ± 0.006 |
| External HeLa Kyoto | CytoNucs | 0.532 ± 0.015 | 0.469 ± 0.014 | 0.846 ± 0.015 |
| External HeLa Kyoto | StarDist, CytoNucs budget | 0.469 ± 0.037 | 0.422 ± 0.022 | 0.737 ± 0.030 |
| External HeLa Kyoto | StarDist, default recipe | 0.424 ± 0.016 | 0.368 ± 0.016 | 0.680 ± 0.018 |
| External HeLa Kyoto | HydraStarDist | 0.534 ± 0.040 | 0.422 ± 0.017 | 0.784 ± 0.046 |
| External HeLa Kyoto | HydraStarDist+WBR | 0.477 ± 0.004 | 0.403 ± 0.010 | 0.808 ± 0.016 |
| External HeLa Kyoto | Cellpose 3, fine-tuned | 0.394 ± 0.063 | 0.375 ± 0.014 | 0.662 ± 0.057 |
| External HeLa Kyoto | InstanSeg | 0.464 ± 0.026 | 0.348 ± 0.021 | 0.696 ± 0.021 |
| External HeLa Kyoto | Cellpose-SAM, fine-tuned | 0.527 ± 0.027 | 0.408 ± 0.004 | 0.755 ± 0.011 |

#### **S4.10 Joint and separate networks**

This section gives the full comparison summarised in Section 4.8. Separate single-level networks for nuclei and cytoplasm, each trained with recipe F and paired by overlap, reach a similar per-level AP at their own settings (0.497 ± 0.002 and 0.322 ± 0.001 over three seeds, against 0.490 ± 0.005 and 0.325 ± 0.002 for F). With the settings chosen for the AP of their own level, they link 0.640 ± 0.004 of the pairs, against 0.739 ± 0.004 for F (0.730 ± 0.006 against 0.838 on the CellProfiler masks), mostly because more cells fail the matching criterion at IoU 0.5 (24.6% of the pairs against 15.5% for the first seed). Calibrated on the same validation images for the objective of F, with their weights unchanged, they link 0.736 of the pairs (0.835 on the CellProfiler masks), against 0.736 and 0.838 for F, and over the three training seeds the separate networks, recalibrated in the same way, link 0.736 ± 0.001 and 0.837 ± 0.001, against 0.739 ± 0.004 and 0.838 for F (Welch’s t-test, p = 0.24 and 0.20), so the gap at the own settings comes from the operating point rather than from training the levels in one network (three seeds do not establish that the two are equivalent, but the remaining difference of 0.003 is small against the gap of 0.100); the same pairing applied to F gives its own JTPR, so the comparison does not depend on the linking rule. This calibration searches the thresholds, quality gates and minimum sizes of each level but leaves out the nesting filters of Section 3.5, which F applies at its own settings; in it the joint network keeps a higher whole-cell AP over the three seeds (0.325 ± 0.002 against 0.308 ± 0.002, p < 0.001; 0.422 against 0.390 on the CellProfiler masks, p < 0.001), and the separate nucleus network a nuclear AP 0.005 and 0.008 higher (p = 0.23 and 0.011). On TissueNet the same calibration gives, over three seeds, AP of 0.652 and 0.531 and a JTPR of 0.884 for the separate networks, against 0.648, 0.529 and 0.887 for F. With their own settings the separate networks link 0.856 and 0.810 of the pairs on the test and additional evaluation tiles over three seeds, against 0.887 and 0.855 for F paired in the same way, mainly because the nucleus-only network, whose checkpoint and gates are chosen for its AP alone, runs at a more precise and less complete operating point (first seed: precision 0.949 and recall 0.906 at IoU 0.5, against 0.910 and 0.939 for F); calibrated for the objective of F they link 0.884 and 0.850 for the first seed, within 0.004 of F.

When the search also covers the mask threshold of the nuclei and the two nesting filters, for the separate networks and for F alike (Figure 6A), the difference in the cell masks disappears: on HeLaCytoNuc the separate networks reach a whole-cell AP of 0.322 ± 0.002 against 0.323 ± 0.001 for F over three seeds (0.320 against 0.322 for the first seed; 0.422 against 0.421 on the CellProfiler masks), mainly through the filter that keeps a cell only if it holds a minimum share of a nucleus, at a nuclear AP of 0.497 ± 0.002 against 0.493 ± 0.002 (0.703 against 0.697 on the CellProfiler masks) and a JTPR of 0.737 ± 0.002 against 0.740 ± 0.004 (paired over the seeds, p = 0.05, 0.04 and 0.21 for the three differences); on TissueNet they differ from F by at most 0.003 on the test tiles for the first seed (AP 0.653 and 0.532 against 0.655 and 0.534, JTPR 0.884 against 0.886) and by at most 0.006 on the additional evaluation tiles, and by at most 0.002 on the test tiles over three seeds (AP 0.653 ± 0.001 and 0.529 ± 0.005 against 0.652 ± 0.003 and 0.530 ± 0.005, JTPR 0.885 ± 0.001 against 0.887 ± 0.002; paired over the seeds, p = 0.56, 0.89 and 0.04). Weighting JTPR by 0.8 instead of 0.5 gives the same picture; with AP alone as the objective both lose pairs, the separate networks fewer on HeLaCytoNuc (JTPR 0.674 against 0.654). With the extended search, run for three seeds on both datasets, the joint network and the two separate networks thus reach a similar whole-cell AP and linked JTPR (the joint network 0.002-0.003 higher in JTPR on both), and the separate nucleus network keeps a small nuclear AP edge on HeLaCytoNuc. On the hand-drawn HeLaCytoNuc test, a matched nucleus then lacks a matched cell in 14.9 ± 0.1% of the pairs for the joint network and 15.2 ± 0.1% for the separate networks (15.1 ± 0.2% when they are calibrated without the filters), and an unmatched nucleus loses 10.2% of the pairs for both. With the same extended search, which also calibrates its quality gates, the joint network without nucleus-derived candidates loses 16.0 ± 0.1% of the pairs at the cell (16.2 ± 0.1% with the gates of F, Section 4.8; 13.4% against 12.5% for the separate networks on the CellProfiler masks), at the same AP of 0.493 and 0.323 and a JTPR of 0.729 ± 0.005. On TissueNet, the same search without nucleus-derived candidates gives, over three seeds, AP of 0.652 and 0.532 and a JTPR of 0.886 on the test tiles (0.584, 0.470 and 0.854 on the additional evaluation tiles, against 0.584, 0.469 and 0.855 for F), and a matched nucleus lacks a matched cell in 3.5% of the test pairs, against 3.4% for F and 3.8% for the separate networks. With both candidate sources, the joint network thus links a share of the pairs comparable to that of the two separate networks (0.740 ± 0.004 against 0.737 ± 0.002) with 44.9 million parameters against 63.8 million. Over test images and training seeds (Table S12), F minus the separate networks on the hand-drawn test is -0.005 (95% interval -0.011 to +0.001) in nuclear AP, +0.017 (+0.014 to +0.020) in whole-cell AP and +0.003 (-0.001 to +0.009) in linked JTPR after the recalibration without the filters (three seeds); after the extended search, resampling the test images only, it is -0.004 (-0.006 to -0.002), +0.002 (+0.001 to +0.003) and +0.002 (0.000 to +0.005) (three seeds; on TissueNet, over resampled experiments, -0.001, +0.001 and +0.002, the last with an interval of 0.000 to +0.004).

On the spheroid, separate 3D networks for nuclei and cells, initialised from the same synthetic pretraining and trained like the main 3D model (Table 3), were compared with its first training seed using the same extended calibration search on the two validation blocks, which raises the validation objective from 0.456 to 0.508 for the separate networks and from 0.475 to 0.482 for the joint one. On the test blocks the separate networks then link 37 of the 56 pairs and the joint model 38, at AP of 0.350 and 0.248 against 0.322 and 0.257; at their own settings they link 36 and 38 (AP 0.350 and 0.264 against 0.316 and 0.240). Of the 41 pairs linked by either at the calibrated settings, 34 are linked by both, 3 only by the separate networks and 4 only by the joint model (exact sign test, p = 1.0). The two architectures achieved similar observed pair recovery on these test blocks.

With sparse nuclear annotation, the separate single-level networks of Table 6 (a one-level CytoNucs network trained on the nuclei of the same 20 or 5 cells, 200 epochs from scratch, linked to the cytoplasm-only model of the same seed by the rule of Section 4.2 and calibrated on the validation blocks by the extended search; 0.482 and 0.321 at the own settings of the two networks) link 25, 23 and 28 of the 56 test pairs for the three seeds with 20 cells and 17, 18 and 18 with 5, against 29, 30 and 28 and 27, 27 and 23 for the joint network, which thus recovers 4, 7 and 0 more test pairs in the three matched runs with 20 cells and 10, 9 and 5 more with 5 (one pair corresponds to 0.018 of linked JTPR).

What differs between the own-settings and the recalibrated rows of Table 7 is the objective of the calibration, not whether one is run: the own settings of F are themselves chosen on the validation set for the balanced objective (Section 3.5; Section S1.3) and come within 0.002 of the best value of the extended search on both 2D datasets (within 0.001 on every HeLaCytoNuc seed), whereas the own settings of the separate networks are chosen for the AP of each level. Recalibrating the same weights for the balanced objective raises their validation objective from 0.614 to 0.667 on HeLaCytoNuc (by 0.049-0.055 over the three seeds) and from 0.687 to 0.702 on TissueNet, and their linked JTPR on the hand-drawn HeLaCytoNuc test from 0.640 to 0.736 (means over three seeds). A change of the calibration objective alone thus moves linked JTPR by 0.10, more than the spread of the methods trained on HeLaCytoNuc in Table S13 (0.677-0.739), which is why the methods are compared first at the objective of CytoNucs (Table 2).

The practical advantage of the joint network is one trained network with a shared encoder and one checkpoint for both levels; separate networks can be calibrated jointly as well, as done here, and it is not faster: on one GPU of an otherwise idle machine, in a timing run separate from that of Table 8 (which gives F 1.00 s and 0.80 s), F takes 1.01 s per HeLaCytoNuc test image and 0.80 s per TissueNet test tile, against 1.00 s and 0.67 s for the two separate networks with their pairing (1% and 20% longer; on the same GPU while the machine ran other jobs, 1.29 s and 0.93 s against 1.15 s and 0.78 s). Most of the time of F goes into the refinement (76% on HeLaCytoNuc and 91% on TissueNet), which grows with the number of prompts (on HeLaCytoNuc 0.31 s plus 0.0045 s per prompt, 154 prompts per image on average); half of these prompts come from the cell head, whose own proposals change no score on HeLaCytoNuc by more than 0.002 (Section 4.8), so by this fit restricting the cells to nucleus prompts would roughly halve the refinement time there. This holds only for HeLaCytoNuc, on which it was measured: its cells are fairly round, a shape that StarDist proposals already fit with a high IoU, and on cells of other shapes the two sources of cell candidates may contribute differently.

#### **S4.11 Cells by shape**

The star-convex proposals fit concave cells poorly, so we checked whether such cells are where CytoNucs loses cells. We split the annotated cells of each test set into thirds by their solidity, the area over the area of the convex hull (edges 0.752 and 0.853 on the hand-drawn HeLaCytoNuc test, 0.828 and 0.912 on BBBC020), and computed for every third the recall of the cells at IoU 0.5 and the linked JTPR of the annotated pairs whose cell lies in it, for CytoNucs at the operating point of Table 2 and for fine-tuned Cellpose and InstanSeg at their original settings (means over three seeds). On HeLaCytoNuc, from the least to the most convex third, CytoNucs recovers 0.778, 0.816 and 0.539 of the cells and links 0.727, 0.781 and 0.698 of the pairs, against 0.741, 0.763 and 0.480 and 0.683, 0.719 and 0.609 for Cellpose and 0.756, 0.801 and 0.546 and 0.699, 0.759 and 0.679 for InstanSeg: CytoNucs has the highest linked JTPR in every third and the highest cell recall in the two less convex thirds, so the least convex cells are not a weak point of it. All three methods recover fewest cells in the most convex third. This third holds 1851 of the 2025 cell objects of fewer than 10 pixels in the published hand-drawn masks (10% of the 20 339 annotated cells, 1143 of them single pixels, in 250 of the 268 images; one of them has an annotated nucleus), which none of these methods recovers; without these objects, the recall in this third is 0.734 for CytoNucs and InstanSeg and 0.669 for Cellpose (first seed). The fragments lower the whole-cell AP of every method on this test, by 0.021-0.029 for these three methods (first seed), and change the differences between them by at most 0.006. On BBBC020, with 33 or 34 cells per third, CytoNucs recovers 0.941, 1.000 and 0.912 of the cells and links 0.889, 0.971 and 0.912 of the pairs, against 0.922, 1.000 and 0.833 and 0.870, 0.971 and 0.833 for Cellpose and 0.912, 0.949 and 0.873 and 0.861, 0.922 and 0.863 for InstanSeg.

#### **S4.12 External test set**

The ten HeLa Kyoto images (Piccinini and Diosdi, 2024a) are confocal images of 2048 × 2048 pixels (0.103 µm) with three channels, DAPI (C001), Alexa Fluor 488 (C002), the stain on which the experts outlined the cells, and Alexa Fluor 633 (C003). Three experts annotated nuclei and cells manually (212-217 nuclei and 221-228 cells each); their annotations with the Minimal-contour tool are not used. The input holds C002 in red, an empty green channel and C001 in blue, each scaled to 0-255 by its own minimum and maximum, as in the HeLaCytoNuc images; C003 is left out. It is resized by 0.1292, to 265 × 265 pixels (bilinear, with anti-aliasing): the median equivalent nuclear diameter of the HeLaCytoNuc training masks (14.9 pixels) over the mean of the three experts’ median nuclear diameters (115.2 pixels; 113.5-116.9 for the single experts). All models are frozen HeLaCytoNuc models, with three training seeds each, evaluated at their original and calibrated settings (Tables 2 and S13). Cellpose 3 keeps the diameter of its training labels. The predictions are enlarged to 2048 × 2048 by nearest neighbour and scored against each expert’s annotation as in Table 2, with the reference pairs linked by overlap; we average over the experts and give the mean ± SD over the seeds. Inter-expert agreement was calculated across all six ordered pairs of annotators.

Per-level AP, linked JTPR, pair precision and pair F1 at the original settings are reported in Tables S8 and S13, with the calibrated results in Table 2. Inter-expert agreement was 0.712 ± 0.019 for nuclear AP, 0.684 ± 0.020 for whole-cell AP and 0.920 ± 0.022 for linked JTPR.

### **S5 Development of the recipe**

#### **S5.1 Training recipe on TissueNet**

Table S14 compares the initial and final training configurations on TissueNet. The largest gains accompanied a wider network and a larger training budget. Nuclear AP rose from 0.615 to 0.652, whole-cell AP from 0.499 to 0.534, and linked JTPR from 0.875 to 0.886. The individual changes to prompt placement, radial overlap and the IoU-aware target each shifted these metrics by less than 0.01. The experiments do not isolate the contributions of network width and training budget to the overall gain.

Configuration F ranked highest on the validation objective (0.704 vs 0.686-0.701 for the alternatives). We used the same final recipe across the 2D datasets.

**Table S14.** Training recipe on TissueNet (test). Each row names the configuration it starts from; A1, B3, A600 and B600 are side runs that later configurations do not include. One seed per configuration; the spread over seeds of the final configuration is given in Table 2.

| **ID** | **Configuration** | **AP nuc** | **AP cell** | **Linked JTPR** |
| --- | --- | --- | --- | --- |
| A | First recipe: 32 filters, 8 crops per step, 300 epochs | 0.615 | 0.499 | 0.875 |
| A1 | A + prompts anywhere in the object (not kept) | 0.617 | 0.499 | 0.875 |
| B | A + radial overlap term, weight 1 | 0.614 | 0.506 | 0.876 |
| B3 | A + radial overlap term, weight 3 (not kept) | 0.612 | 0.508 | 0.876 |
| C | B + IoU-aware probability target | 0.613 | 0.510 | 0.874 |
| D | C + 64 filters | 0.628 | 0.514 | 0.880 |
| E | D + 600 epochs | 0.645 | 0.522 | 0.884 |
| F | D + 32 crops per step, 400 epochs (final) | 0.652 | 0.534 | 0.886 |
| A600 | A + 600 epochs | 0.624 | 0.503 | 0.880 |
| B600 | B + 600 epochs | 0.633 | 0.521 | 0.882 |

#### **S5.2 Prompted mask refinement**

Table S15 compares models trained with and without the prompted refinement branch on TissueNet, with the first training recipe, and on the HeLa-MRC-5 spheroid at full resolution.

**Table S15.** Effect of prompted mask refinement on TissueNet and the HeLa-MRC-5 spheroid. Child AP, parent AP and linked JTPR on the test splits, one run per configuration. TissueNet uses the first training recipe (A in Table S14), and the spheroid the full-resolution model of Table 3. Table 7 reports ablations of the final training recipe.

| **Configuration** | **Data** | **AP child** | **AP parent** | **Linked JTPR** |
| --- | --- | --- | --- | --- |
| First recipe (A in Table S14) | TissueNet | 0.615 | 0.499 | 0.875 |
| A without mask refinement | TissueNet | 0.478 | 0.378 | 0.848 |
| 3D recipe, full resolution (Table 3) | HeLa-MRC-5 spheroid | 0.283 | 0.192 | 0.554 |
| 3D recipe, full resolution, without mask refinement | HeLa-MRC-5 spheroid | 0.064 | 0.063 | 0.250 |

#### **S5.3 Training time**

Training times are reported in GPU hours for one training run on one dataset, including periodic validation on one NVIDIA RTX A5000. A single CytoNucs model required 17-18 h on TissueNet and HeLaCytoNuc, 13-16 h on BBBC020, 19-23 h on the spheroid excluding synthetic pretraining, 44 h on KiTS23 and 6 h on the three-level synthetic dataset. Observed device memory during CytoNucs training, which includes memory reserved by TensorFlow, reached 23.5 GB of the 24 GB card in 2D and on KiTS23 and 15.2-20.3 GB on the spheroid.

For the 2D baselines, training one HydraStarDist model required 8-13 h and one InstanSeg model 8-15 h. StarDist, Cellpose 3 and Cellpose-SAM each used separate nucleus and whole-cell models. The two StarDist models together required 15-19 h. The two Cellpose 3 models together required 4-5 h on TissueNet and HeLaCytoNuc and 11 h on BBBC020. For Cellpose-SAM, the combined time per seed was 3.9-4.3 h on TissueNet, 3.9 h on HeLaCytoNuc and 4.2-4.7 h on BBBC020.

On the spheroid, the two StarDist-3D U-Net models together required 3.8-4.1 h per seed from scratch and, with synthetic training, 0.8 h for pretraining and a further 17.0-20.1 h for training with mixed crops. The two CytoNucs-budget models required 4.2 h from scratch, and 1.1 h for pretraining and 21.0 h for training with mixed crops. At full resolution, the two U-Net models required 20.8 h and the two ResNet models 20.7 h. The two Cellpose 3D models required about 4.6 h in total. On the three-level synthetic dataset, the three StarDist-3D models required 3.2 h in total. Fine-tuning Cellpose-SAM on the spheroid required about 8.1 h in total; both Cellpose times are estimated from timed training epochs of the whole-cell model. On KiTS23, the two StarDist-3D models required 9.7 h, the two Cellpose 3D models 3.7 h and the two Cellpose-SAM models 5.4 h in total (2.9 h for kidneys and 2.5 h for renal masses). Peak framework memory during training was 5.2-6.0 GB for 2D StarDist, 1.5-1.8 GB for the StarDist-3D U-Net, 3.0-5.4 GB for the other spheroid StarDist-3D models, 8.8 GB for StarDist-3D on KiTS23, 2.1-4.0 GB for Cellpose 3D and 8.9 GB for Cellpose-SAM 3D. The single nnU-Net model on KiTS23 required 19 h, including training and prediction.

### **S6 Hyperparameters**

Table S16 collects the architecture, refinement, assembly and linking settings of the final CytoNucs models (Sections 3 and 4.4) and the training settings of the baselines (Section 4.3), taken from the saved configuration of each model and the released code.

**Table S16.** Settings of the final CytoNucs models (upper part; training in Section 4.4) and of the baselines (lower part). For CytoNucs, values apply to every model unless a dataset is named; spheroid values refer to the models at half lateral resolution. All StarDist and StarDist-3D baselines, including both branches of HydraStarDist, use the mean absolute error of the ray distances with loss weights of 1 for the probability and 0.2 for the distances, a background regulariser of 10^−4^ and Adam at a learning rate of 3·10^−4^, halved when the validation loss has not improved for 40 epochs; their epochs have 100 steps. StarDist computes the ray anisotropy of StarDist-3D (Z relative to XY) from the median object extents in the training masks of each level.

| **Component** | **Setting** |
| --- | --- |
| Rays | 32 per level; evenly spaced angles in 2D; in 3D a golden spiral scaled by the ray anisotropy of each level. On the spheroid (voxel Z/XY ratio 12.87 at half and 25.75 at full lateral resolution), the ray anisotropy is 10 for nuclei and 14 for cells from scratch, 10 and 12 when initialised from the synthetic pretraining, whose geometry is kept, and 19 and 28 at full resolution; with partial annotation it is measured on the annotated objects (7-13 for nuclei, 14-17 for cells) |
| U-Net backbone | Depth 4; 64 base filters in 2D, 32 in 3D; group normalisation with 8 groups |
| Pooling per level | 2 × 2 at each level in 2D; (1, 2, 2), (2, 2, 2), (2, 2, 2), (1, 2, 2) in 3D |
| StarDist output grid | 2 × 2 in 2D; 1 × 2 × 2 in 3D |
| Mask branch | 64 filters, two refinement blocks and a full-resolution head; in 3D the refinement blocks pool only the axes whose voxel step is below twice the finest, (1, 2, 2) twice on the spheroid |
| Quality head | Predicts the IoU of the coarse mask, pooled over that mask |
| Gradient into the shared decoder | Scaled by 0.1 |
| Base refinement ROI | 256 × 256 pixels in 2D; 160 × 160 laterally over the full depth on the spheroid and the synthetic volumes; 64 × 256 × 256 on KiTS23 |
| Adaptive ROI | Maximum of the base ROI and 3 × the longest ray extent of the prompt, capped at 1.5 × the 99th-percentile extent of large training objects; a cell ROI is doubled along a touched face at most 2 times |
| Prompts per training crop | 3 (2 on KiTS23) |
| Assembly | Masks written in order of predicted quality; a mask is written only if its largest free connected part holds ≥ 0.5 of its voxels; dropped if it shares ≥ 0.95 of the smaller mask with a written object |
| Links | Child linked to the parent holding the largest share of its voxels if this share is ≥ 0.1 (ties: the object written first); otherwise prompt fallback with child IoU ≥ 0.5 and parent IoU ≥ 0.25; between the selected maps of three levels, any overlap and no prompt fallback |
| **Baseline** | **Training settings (Section 4.3)** |
| StarDist, default recipe (2D) | U-Net, depth 3, 32 base filters; 32 rays; output grid 2 × 2; 8 crops of 256 × 256 pixels per step; 300 epochs |
| StarDist, CytoNucs budget (2D) | U-Net, depth 4, 64 base filters; 32 rays; output grid 2 × 2; 32 crops of 256 × 256 pixels per step; 400 epochs |
| HydraStarDist (2D) | Shared U-Net, depth 3, 128 base filters; 32 rays per branch; output grid 2 × 2; 32 crops of 256 × 256 pixels per step; 400 epochs; HydraStarDist+WBR adds our differentiable WBR term with weight 1 (Section S3.1) |
| Cellpose 3, fine-tuned (2D) | Pretrained cyto3 (cells) and nuclei networks; SGD with learning rate 0.1 and weight decay 10^−4^; 8 crops of 224 × 224 pixels per step, rescaled to the mean diameter of the training masks (nuclei and cells: 14.8 and 38.7 px on HeLaCytoNuc, 18.1 and 21.5 px on TissueNet, 58.5 and 157.2 px on BBBC020); 300 epochs of 800 crops |
| Cellpose-SAM, fine-tuned (2D) | Pretrained Cellpose-SAM network; AdamW with learning rate 5·10^−5^ and weight decay 0.1; 4 crops of 256 × 256 pixels per step at the image scale; 100 epochs of 800 crops |
| InstanSeg (2D) | U-Net with 3.8 million parameters, trained from scratch; Adam with learning rate 10^−3^; 3 crops per step; 500 epochs of 1000 crops; input downscaled four-fold on BBBC020 |
| StarDist-3D U-Net (spheroid) | Depth 3, 32 base filters; 96 rays; output grid 1 × 2 × 2; ray anisotropy 7.0-9.25 for nuclei and 12.4-13.2 for cells, by training split; 2 crops of 16 × 160 × 160 voxels per step at half lateral resolution; 200 epochs from scratch, or 40 epochs of synthetic pretraining and 1000 epochs with 30% synthetic crops |
| StarDist-3D U-Net, CytoNucs budget (spheroid) | As the StarDist-3D U-Net, with 64 base filters |
| StarDist-3D U-Net and ResNet, full resolution (spheroid) | U-Net: depth 3, 32 base filters; ResNet: 4 blocks, 32 base filters; 96 rays; output grid 1 × 4 × 4; ray anisotropy 14.6 for nuclei and 26.4 for cells; 2 crops of 16 × 320 × 320 voxels per step; 300 epochs |
| 3 × StarDist-3D (synthetic volumes) | U-Net, depth 4, 32 base filters; 96 rays; output grid 1 × 2 × 2; ray anisotropy 3.5 for nucleoli, 9.25 for nuclei and 11.2 for cells; 2 crops of 16 × 160 × 160 voxels per step; 120 epochs |
| StarDist-3D (KiTS23) | U-Net, depth 4, 32 base filters; 96 rays; output grid 1 × 2 × 2; ray anisotropy 3.9 for masses and 2.7 for kidneys; one input channel; 2 crops of 48 × 192 × 192 voxels per step; 300 epochs |
| Cellpose 3D, fine-tuned (spheroid, KiTS23) | Pretrained cyto3 network (nuclei network for the spheroid nuclei); recipe of Cellpose 3 in 2D, on the XY planes and every 8th (spheroid) or 16th (KiTS23) XZ and YZ plane |
| Cellpose-SAM 3D, fine-tuned (spheroid, KiTS23) | Pretrained Cellpose-SAM network; recipe of Cellpose-SAM in 2D, on the planes of Cellpose 3D; inference chosen by validation AP: on the spheroid, nuclei and cells by slice stitching at a threshold of 0.25, with a cell probability threshold of 0; on KiTS23 (16 validation volumes), 3D inference for kidneys and masses, with cell probability thresholds of −1 and 0 |
| nnU-Net v2, 3d_fullres (KiTS23) | Configuration planned by nnU-Net: 6 stages with 32-320 features, patches of 56 × 160 × 224 voxels at 3 × 0.78 × 0.78 mm, 2 per step; SGD with Nesterov momentum 0.99, initial learning rate 0.01 with polynomial decay and weight decay 3·10^−5^; 1000 epochs of 250 steps; fold 0 |
